# A theory of dynamic inference under biological constraint explains neural error patterns during spatial navigation

**DOI:** 10.64898/2026.12.09.772636

**Authors:** Albert Chen, Jan Drugowitsch

## Abstract

Animals continuously infer task-relevant latent states from noisy sensory evidence. Because these latent states interact, optimal inference requires the neural populations encoding them to exchange information, but such exchange entails developmental and metabolic costs. We developed a theoretical framework for deriving optimal inference strategies when such exchange is constrained. Applying our framework to navigation, we derived a network that conveys self-motion to spatial estimates through path integration but not vice versa, as canonical navigation models assume. It necessarily underperforms a fully connected network with feedback from spatial to self-motion estimates but partly compensates by prioritizing external evidence over internal predictions. Reanalyzing population recordings from the mouse anterodorsal thalamus, we found the coupling between decoded head direction and angular head velocity estimates better explained by the constrained network than the fully connected one, suggesting that the head-direction system trades inference accuracy for a simpler network architecture. Our findings show that constraints on the communication between neural populations, not optimality alone, shape dynamic inference.

## INTRODUCTION

Survival in uncertain environments requires animals to infer latent states of the world from noisy sensory evidence [1– 3]. Since these latent states typically change over time, animals must infer them dynamically to adapt their behavior as new evidence arrives [4–8]. Consider a predator stalking prey moving through tall grass, where the prey is visible only intermittently. To keep an accurate estimate of the prey’s position—the latent state—the predator must combine these glimpses with an internal model of how the prey moves. Real-world situations usually involve tracking multiple such task-relevant latent states simultaneously [9, 10]. Our predator might track the positions of several prey animals in a herd, which are correlated because the herd moves together. Interacting latent states are not unique to prey-tracking. Value-based decision-making requires evaluating multiple features of an object, whose subjective values can interact over the course of a decision [11–13]. Spatial navigation requires animals to track their position, head direction, running speed, and angular head velocity, all of which are coupled through kinematics [14–16]. In each case, the latent states interact through complex but structured relationships. Thus, if the brain is to perform accurate dynamic inference over these latent states, the neural populations or subspaces encoding them need to exchange information continuously [17].

Yet, exchanging information between neural populations comes at a cost. Wiring populations together incurs a developmental cost [18, 19], and sending signals between them a metabolic one [20]. If the resulting gain in accuracy is small, the brain might instead trade some inference performance for cost efficiency by adopting strategies that are globally suboptimal but optimal under a given constraint [21]. Spatial navigation exemplifies this trade-off. The brain encodes estimates of both spatial and self-motion variables (latent states) [16, 22–28], which are coupled through kinematics. Optimal inference over both would require the neural populations encoding them to communicate bidirectionally [17]. Path integration implements one direction, in which self-motion informs spatial variables [14–16, 29–33]. The converse—whether spatial variables inform self-motion—remains unclear. Bayes-optimal inference predicts that this feedback should exist [17]. Yet, canonical models of path integration, such as the continuous attractor network, assume no such feedback [14, 34–37]. This discrepancy may reflect a computational constraint on the inference mechanism [38, 39]. Previous work has explored the inference strategies that emerge under various computational constraints [10, 21, 40–44], but constraints on the exchange of information about latent states encoded in separate populations have not been considered.

To address this gap, we developed a general normative framework for deriving optimal inference strategies under different constraints on latent state interaction. We compared these strategies by the accuracy with which they estimate the latent states and by how they weigh their internal model against incoming sensory evidence. We performed these comparisons across a wide range of latent time scales and observation noise levels. We first illustrate our framework with a simple problem inspired by prey-tracking. We then apply it to spatial navigation to derive and analyze the optimal inference strategy under the constraint that spatial information cannot be used to update self-motion. Although this constrained strategy falls short of full Bayes-optimal inference, it partly compensates by relying more on sensory evidence and downweighting its internal model.

Critically, constrained inference and full Bayes-optimal inference predict different neural signatures. A constrained strategy cannot fully reflect the interaction between the latent states, and so the estimates it produces should be less strongly coupled than those of optimal inference. This signature allowed us to ask which strategy better explains neural activity during navigation. We measured the degree of coupling between spatial and self-motion estimates encoded in the anterodorsal nucleus (ADn) of the mouse thalamus, part of the head-direction system, and compared it with the model predictions. We found that activity in the ADn is better captured overall by a constrained inference strategy that lacks feedback from spatial information to self-motion. Our findings suggest that latent state estimates in the ADn arise from computations that trade accuracy for simpler circuits.

## RESULTS

### Dynamic inference balances prediction and observation

Let us assume an observer that aims to keep track of one or multiple dynamic latent states that it can access only through noisy observations. What might constitute its ideal inference strategy, and how does this strategy depend on different task features? To gain intuition, let us first consider a scenario with a single scalar latent state, such as when a predator is tracking the horizontal position of a moving prey (Figure 1A). Rather than having direct access to the prey’s trajectory, the observer—here, the predator—needs to rely on intermittent, noisy observations of the prey’s position. The observer uses these observations to construct and continuously update its best estimate of the prey’s position to increase its chance of prey capture (Figure 1B). We formalized this task as recursive Bayesian estimation, assuming that the latent state—the prey’s position—evolves according to a mean-reverting stochastic process that gives rise to noisy observations (Figure 1C, generative model; Methods). An ideal observer that implements this Bayesian strategy updates its estimate at each moment in time through a weighted sum of its past estimate (with some prediction weight) and current observation (with some observation weight) (Figure 1C, inference; Methods). This makes each estimate a weighted sum of all past observations, where the prediction weight controls the memory time scale with which past observations are forgotten, and the observation weight controls the contribution strength of the current observation (Figure 1D). In the Bayesian strategy, these weights initially vary over time, but under fixed noise statistics they converge to their steady-state values (Figure 1D; Methods). Together, they constitute the ideal observer’s dynamic inference strategy—also known as a filter [45]—which balances memory-based prediction against new evidence.

**Figure 1:**
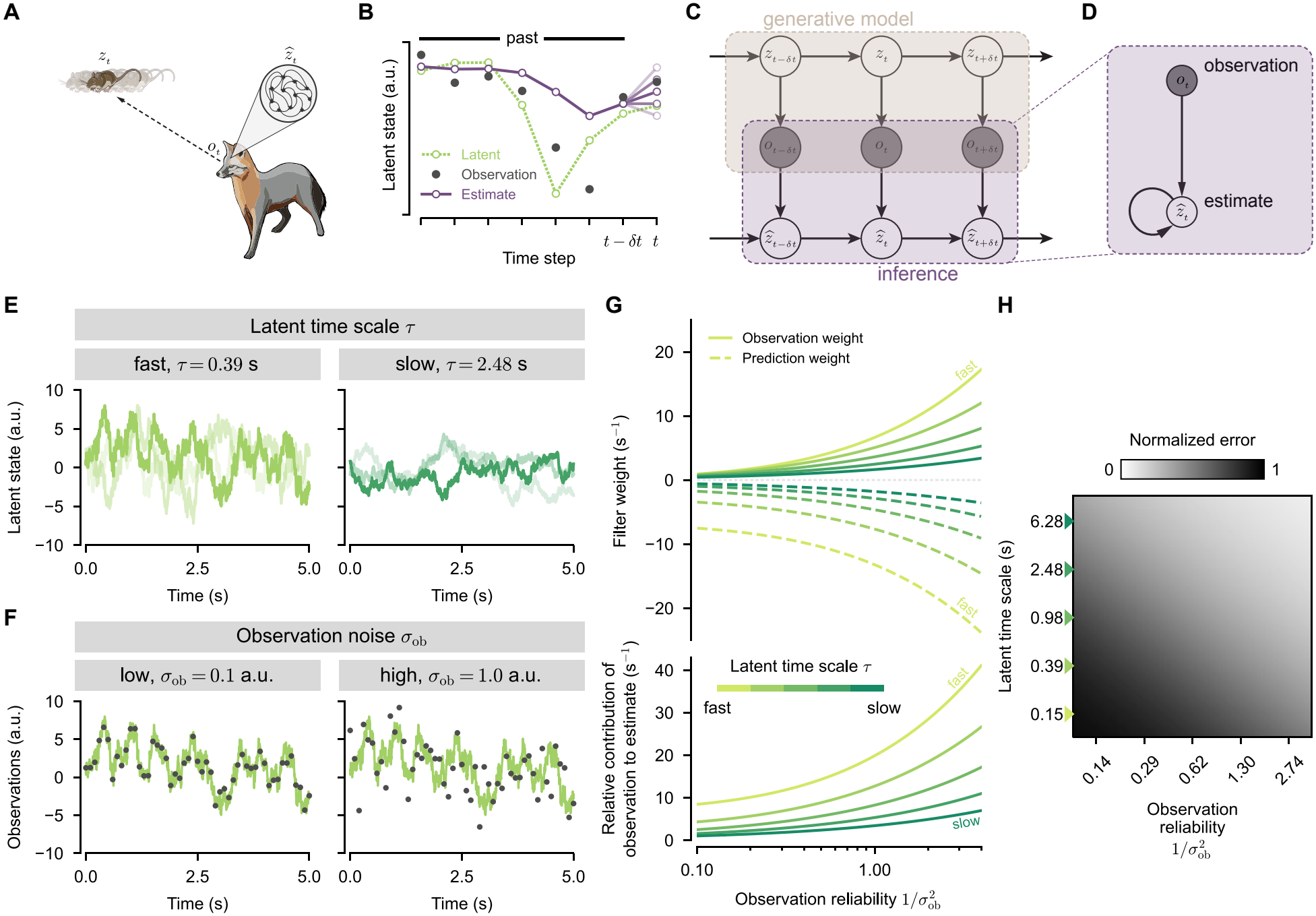
Dynamic inference depends on both the predictability of the latent state and the reliability of external observations. (A) Schematic of a predator (fox) tracking the horizontal position *z*_*t*_ of a moving prey (mouse) under uncertainty. The fox relies on noisy observations *o*_*t*_ of the mouse to update its ongoing estimate 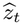 of *z*_*t*_. (B) Schematic of a one-dimensional dynamic inference problem. A latent state (lime green), like the prey’s position, is assumed to evolve according to a stochastic linear dynamical system. Observations (black filled circles) at each time step convey information about the underlying latent state. An observer uses past observations up to time *t* − *δt* to form a prediction of the latent state at time *t*, which is then refined by the current observation *o*_*t*_ to produce the current estimate (purple). (C) Graphical model illustrating the statistical dependencies (arrows) between latent states *z*_*t*_, observations *o*_*t*_, and estimates 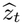. The latent state at time *t* depends only on its previous state, and observations are generated from the latent state at each time step (generative model, beige). At each time step, the observer combines its previous estimate with the new observation to update its estimate (inference, purple). (D) Inference in the graphical model of (C) is implemented via a linear weighted sum of the past estimate and the current observation. Arrows represent prediction (circular arrow) and observation (vertical arrow) weights. These weights converge to time-invariant steady-state values. (E) Three example trajectories of the latent state for fast (left, lime green) and slow (right, emerald green) time scales of the process governing the latent state dynamics. The latent state fluctuates more rapidly when the time scale is faster whereas the latent trajectory is smoother when the time scale is slower. (F) Observations (black circles) generated under either low (left) or high (right) observation noise from the same latent trajectory from Figure 1E, left panel, here illustrated in discrete time steps. (G) Continuous-time prediction (top, dashed line) and observation (top, solid line) weights and the relative reliance on observation over prediction (bottom) across different time scales (colors) and observation reliability. The magnitude of the prediction weight is the observer’s forgetting rate. We quantify the observer’s relative reliance on observation over prediction by taking the difference between the observation and prediction weights. (H) Normalized error (greyscale, darker = larger error) in inferring the latent state across different time scales and observation reliabilities. The normalized error is calculated by dividing the mean squared error between *z*_*t*_ and 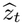 by the stationary variance of *z*_*t*_. A normalized error of zero indicates perfect accuracy while an error of one indicates the observer’s performance in the absence of any observation.

Optimal inference weights depend on (1) the predictability of the dynamic latent state and (2) the reliability with which observations convey information about this latent state (Figures 1E and 1F). The latent state is more predictable if it fluctuates with a slower (that is, longer) time scale *τ*—like a slowly moving prey—making its trajectory smoother (Figure 1E, right vs. left). Observations are more reliable if their noise variance is lower—like a prey that is easy to see (Figure 1F). More predictable latent states and more reliable observations should lead to slower forgetting (prediction weight closer to zero) and higher observation weights, respectively.

To test this intuition, we formulated our inference problem in continuous time. This renders our analysis independent of arbitrary choices, such as the simulation step size *δt*, while retaining our earlier intuition that dynamic inference balances predictions and observations. In continuous time, the rate of change in the ideal observer’s estimate 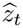 remains a weighted combination of the observer’s current estimate and the new observation *o*_*t*_,

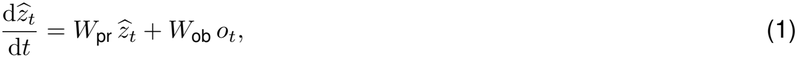

where each weight represents the instantaneous contribution per unit time of either 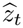 or *o*_*t*_. The weight *W*_pr_ is negative, and −*W*_pr_ represents the observer’s forgetting rate, with a higher forgetting rate (more negative *W*_pr_) resulting in stronger discounting of past observations, akin to a leakier memory (Figure 1G, top, dashed lines). The weight *W*_ob_, or the observation rate, is the rate at which the ideal observer incorporates incoming observations into its estimate (Figure 1G, top, solid lines).

Let us now ask how these rates depend on different task features. If latent dynamics becomes faster, and hence less predictable, or if observations become more precise, the ideal observer prioritizes external evidence over internal prediction. In both cases, the ideal observer increases both its forgetting and observation rates (Figure 1G), causing observations to be turned over or “refreshed” more rapidly. These changes in task features affect the observer’s latent state inference performance in opposite ways. Whereas the observer performs worse inference when the latent state becomes faster and less predictable, the observer performs better inference as observations become more reliable (Figure 1H).

### Latent state interaction is critical for tracking correlated latent states

We now turn to the more challenging problem of tracking multiple latent states (Figure 2). This might correspond to a scenario in which the predator is tracking the horizontal positions of two prey simultaneously, extending the inference task from one to two dimensions (Figures 2A and 2B). While the two prey can move independently of each other, their trajectories might be correlated because they may belong to the same flock or herd such that their positions—the latent states, which we will denote *z*_1_ and *z*_2_—interact (Figures 2A and 2B). Assuming again that the individual trajectories of *z*_1_ and *z*_2_ are mean-reverting, their joint distribution will reach a steady state, which is parameterized by their correlation *ρ* and their individual time scales *τ*_1_ and *τ*_2_, respectively (Figure 2D).

**Figure 2:**
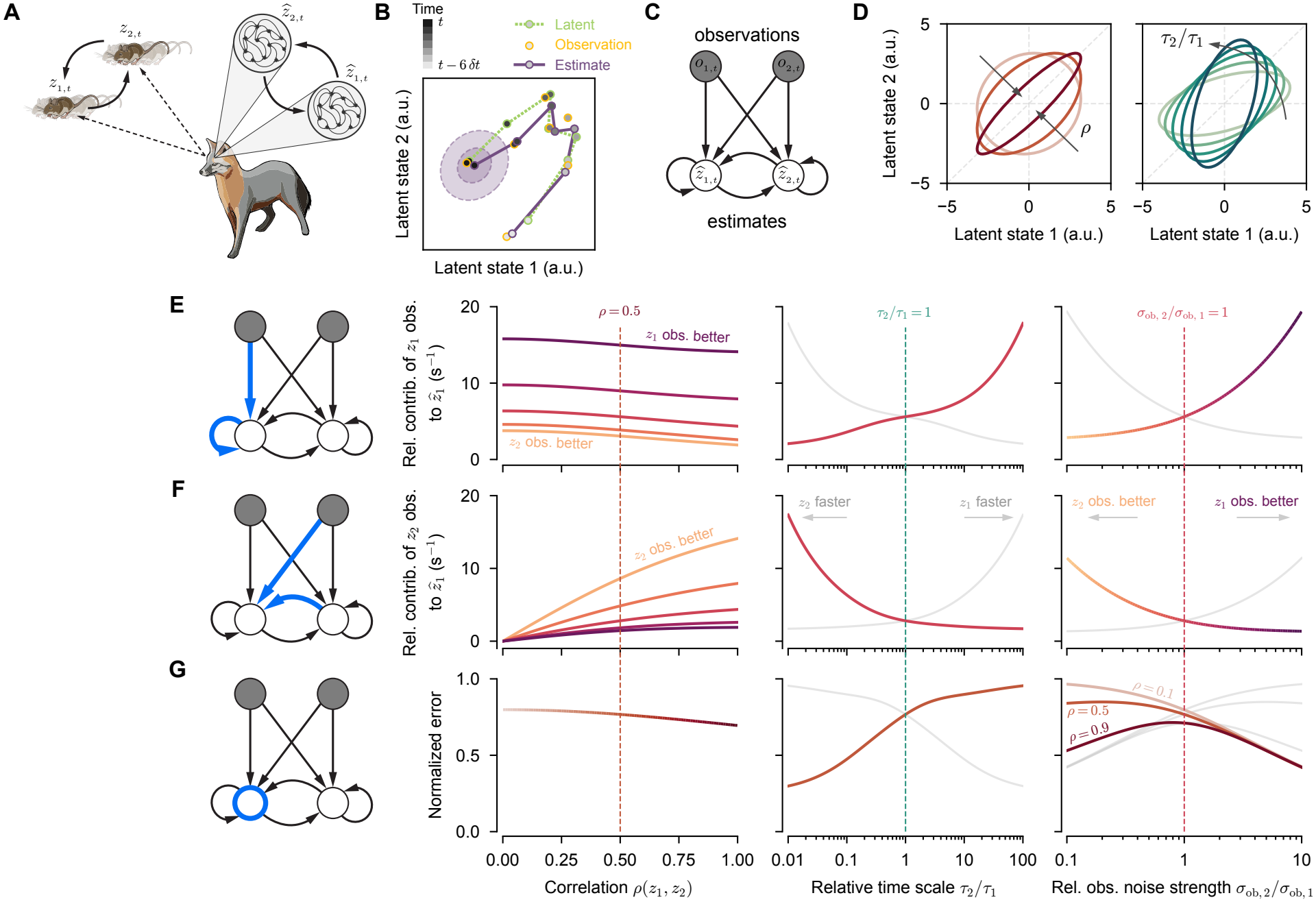
An ideal observer tracking interacting latent states balances sensory observations with memory-based predictions across different latent dynamics and noise strengths. (A) Schematic of a predator (fox) tracking the positions, *z*_1,*t*_ and *z*_2,*t*_, of two prey animals (mice) simultaneously. If the positions of the two mice interact, then the neural populations encoding the estimates 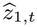 and 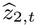 should communicate to improve their inference of the latent states. (B) Schematic of dynamic inference in two dimensions. A two-dimensional latent state (lime green) is assumed to evolve according to a stochastic linear dynamical system. Progression of time is indicated by greyscale (lighter = further into the past). Noisy observations *o*_1,*t*_ and *o*_2,*t*_ (yellow) are generated from *z*_1,*t*_ and *z*_2,*t*_, respectively, and are conditionally independent. The ideal observer computes a posterior belief from the previous estimate and the current observation and their respective associated uncertainties. The mean of the posterior gives the current estimate (purple). Ellipses mark the posterior’s iso-density contours at 1 and 2 SDs (dark and light purple shade, respectively). (C) Diagram of the ideal observer’s inference strategy. Arrows originating from estimates represent individual prediction weights. Arrows originating from observations represent individual observation weights. (D) Iso-density contours (1 SD) for stationary distributions of the latent state across different strengths of their correlation (left, shades of red), and different relative time scales (right, shades of teal). Increasing correlation between *z*_1,*t*_ and *z*_2,*t*_ (darker shades of red) narrows the stationary distribution while disparity in time scale rotates the principal axis of the distribution away from the unity line. (E) Contribution of observation *o*_1_ to 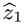 relative to its prediction, which we quantify by the difference between the observation and prediction weights highlighted in blue (first, leftmost column; similar to Figure 1G, bottom), across different correlations (second column), relative time scale (third column), and relative observation noise strength (fourth column). Colors reflect relative observation noise strength. Vertical dashed lines mark fixed parameter values in other columns (e.g., the correlation between latent states in the third and fourth columns is fixed at *ρ* = 0.5). Light grey plots in third and fourth columns show relative contribution of *o*_2_ to 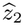. (F) Similar to (E), but for the contribution of *o*_2_ to 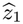 relative to prediction based on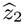. Light grey plots in third and fourth columns show relative contribution of *o*_1_ to 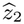. (G) Similar to (E), but for the normalized error (1 = maximum error, absent observations) between *z*_1_ and 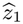, highlighted in blue (first, leftmost column). Shades of red reflect different correlations (darker = stronger). Light grey plots in third and fourth columns show normalized error for 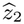.

How does tracking *z*_1_ and *z*_2_ jointly impact the ideal observer’s inference strategy? As before, this strategy can be expressed by a linear filter (Equation 1) that combines past estimates with observations at different rates, which are now determined by the 2-by-2 matrices *W*_pr_ and *W*_ob_. This inference strategy could be implemented by a network consisting of two recurrently connected neural populations A and B that are also reciprocally connected (Figures 2A and 2C). We again ask how changes in task features impact the optimal rates of change in the estimates 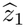 and 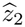 since the interaction between *z*_1_ and *z*_2_ is symmetric, here we focus on the inference of *z*_1_ (Figures 2E and 2F). When *z*_1_ and *z*_2_ are uncorrelated, each latent state *z*_*i*_ is inferred independently, identical to the one-dimensional case (Figure 1). This implies that the two neural populations A and B implementing inference would not need to communicate. As *z*_1_ and *z*_2_ become more correlated, however, A and B should start exchanging information to track *z*_1_ and *z*_2_ jointly (Figure 2F, first and second columns).

Because *z*_2_ becomes more informative about *z*_1_ (and vice versa) as correlation increases, the optimal estimate 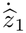 of *ż*_1_ puts more weight on new observations *o*_2_ of *z*_2_ than on the current estimate of *z*_2_. In other words, the ideal observer relies more on observation than prediction when relaying information from one latent state estimate to the other (Figure 2F, first and second columns). At the same time, 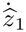 relies slightly less on observations *o*_1_ of *z*_1_, relative to the current estimate of *z*_1_, which encompasses past observations of both *z*_1_ and *z*_2_ (Figure 2E, first and second columns). Increased correlation between the two latent states benefits the ideal observer’s tracking performance as the correlation increases the effective number of observations (Figure 2G, first and second columns). Once *z*_1_ and *z*_2_ are perfectly correlated, the inference task becomes the same as tracking a single latent state but with double the number of observations. In this case, the ideal observer can achieve up to *∼*29% reduction in mean squared error (Figure S1).

How do latent time scales and observation noise shape these forgetting and observation rates? For this, we can rely on the intuitions we gleaned from the one-dimensional case: A slower latent time scale generally implies greater predictability and thus prioritization of prediction over observation in the inference weights (Figures 1G, 2E, and 2F, third column) and better latent state inference performance (Figure 2G, third column). As observations become more precise, the ideal observer instead favors observations over prediction (Figures 2E and 2F, fourth column). While better observations always lead to better inference, noisier observations *o*_1_ do not automatically imply worse inference of *z*_1_. When *z*_1_ and *z*_2_ are highly correlated, better observations *o*_2_ also lead to better inference of *z*_1_ as good observations of one latent state could stand in for poor observations of the other latent state (Figure 2G, fourth column). For example, if the locations of two prey are highly correlated, observing only one of them nonetheless provides a reliable estimate of the other’s location. Thus, when the latent states are correlated, exploiting their interaction improves dynamic inference.

### Constraint on latent state interaction reorganizes inference weights for prediction

For the brain to perform full dynamic inference over multiple latent states, it needs to exchange information between neural populations encoding these different variables (Figure 2). However, information relays between neural populations incur developmental costs to wire up and metabolic costs to transmit signals. In light of these additional costs, the brain might adopt simpler inference strategies that circumvent some of these relays at the expense of its inference performance.

We explore such simpler inference strategies by imposing constraints on the interactions between the latent state estimates 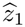 and 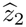 (Figure 3). In particular, we derived a constrained network that lacks information flow from 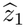 and *o*_1_ to 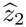 (Figure 3A; Methods, Supplemental Information); the corresponding neural circuit that maintains the estimates 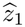 and 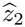 in populations A and B, respectively, would have B → A projection but no recurrent A → B projections. To describe the impact of this constraint, we compare it to a fully connected network, equivalent to the above ideal observer that corresponds to a neural circuit with both B → A and A → B projections (Figures 2A and 2C).

**Figure 3:**
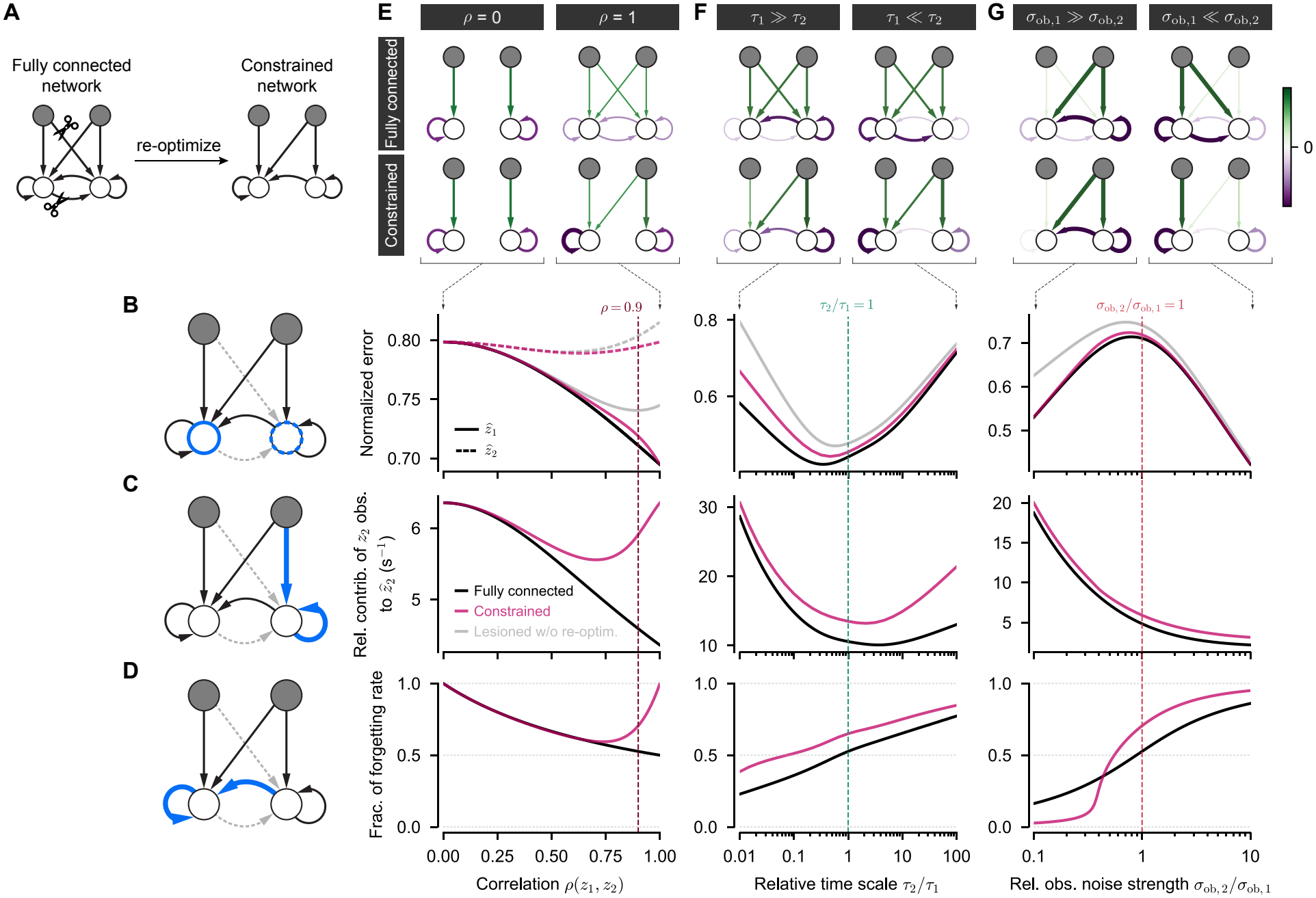
Constraints on communication between latent state estimates increase relative reliance on external evidence, biasing the constrained network away from the Bayesian ideal observer. (A) Schematic of how to derive the constrained network (right) from the fully connected network (left; Bayesian ideal observer). We first lesioned the inference weights conveying information about *z*_1_ to 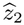, and then used gradient descent to re-optimize the remaining inference weights to minimize the MSE in jointly estimating *z*_1_ and *z*_2_. (B) Normalized error in 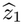 inferring *z*_1_ (solid blue circle, first column) for the fully connected (black) and constrained (pink/light grey = with/without re-optimization) networks across different correlations (second column), relative time scale (third column), and relative observation noise strength (fourth column). Vertical dashed lines mark fixed parameter values in other columns, similar to Figures 2E–2G. Dashed pink and light grey lines in the second column show normalized error in 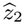 inferring *z*_2_ (dashed blue circle, first column). (C) Similar to (B), but for the contribution of observation *o*_2_ to 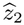 relative to prediction based on 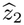, which we quantify in a similar fashion to Figures 1G and 2E–2F. (D) Similar to (B), but for the fraction that 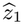 contributes to the prediction of *z*_1_. (E) Schematics illustrating the strengths of the prediction (purple) and observation (green) weights in the fully connected (top) and constrained (bottom) networks when the latent states are either uncorrelated (left) or perfectly correlated (right). (F) Similar to (E), but for when the time scale of *z*_1_ dynamics is much slower than that of *z*_2_ (left) or vice versa (right). Correlation between *z*_1_ and *z*_2_ is fixed at 0.9. (G) Similar to (E), but for when observations of *z*_1_ are much noisier than those of *z*_2_ (left) or vice versa (right). Correlation between *z*_1_ and *z*_2_ is fixed at 0.9.

When *z*_1_ and *z*_2_ are uncorrelated—for example, two independently moving prey—the fully connected and constrained networks are identical since exchanging information about the latent states is unnecessary (Figures 3B–3D, second column, and 3E, left). As *z*_1_ and *z*_2_ become more correlated—when prey motion becomes similar—the two networks deviate from each other (Figures 3B–3D, second column). Lacking 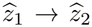 information flow, the constrained network decouples the inference of *z*_2_, which effectively becomes a one-dimensional inference problem of weighing observation *o*_2_ against the current estimate 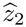 (Figure 1D). For this reason, the constrained network relies more on *o*_2_, relative to 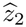, in its inference of *z*_2_ than the fully connected network does, across different relative time scales of latent state dynamics and levels of observation noise (Figure 3C).

Notably, when *z*_1_ and *z*_2_ are perfectly correlated—like both prey moving in lockstep—both networks infer *z*_1_ equally well (Figure 3B, second column) even though the two networks do not share all the same weights (Figure 3E, right). In the fully connected network, the estimates 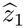 and 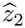 contribute equally to 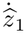 (Figure 3E, top right). The constrained network, in contrast, discards the less accurate 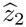 and relies solely on 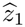 when predicting *z*_1_ (Figure 3E, bottom right).

As the correlation between the latent states approaches one, the constrained network shifts from weighing 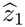 and 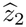 equally, as the fully connected network does, to placing all the weight on 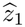 (Figure 3D, second column). In doing so, it mitigates its error in estimating *z*_1_, which scarcely deviates from that of the fully connected network (Figure 3B, second column). This strategy persists across different relative time scales and observation noise strengths (Figures 3B and 3D, third and fourth columns, and 3F–3G). One exception, however, occurs when *o*_1_ is much noisier than *o*_2_; in this regime, the constrained network overwhelmingly favors 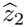, which integrates only past observations *o*_2,*s<t*_, over 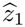 in its *z*_1_ prediction (Figures 3D, fourth column, and 3G, left). Overall, the constrained network redistributes its weights on the estimates 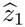 and 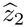 in its *z*_1_ inference and relies on observations *o*_2_ in its *z*_2_ inference more than the fully connected network does. More generally, this demonstrates that optimal inference balances sensory observations with memory-based predictions, and that constraints on the interaction between latent state estimates shift this balance away from that of the Bayesian ideal observer as implemented by the fully connected network.

### Prioritizing external evidence over internal prediction mitigates path integration error in constrained networks

Thus far, we have focused on problems in which the dynamics of the latent states is mean-reverting, making *leaky integration* with a memory decay the optimal inference strategy. We now generalize our approach and extend our mathematical framework to a different but related class of dynamic inference problems that involve *perfect integration*. One notable example of perfect integration in neuroscience is path integration in spatial navigation, where animals integrate their self-motion signals, such as their running velocity, to compute their spatial position (Figure 4A). Since position in path integration accumulates all the fluctuations in the animal’s velocity, its dynamics is diffusive rather than mean-reverting, as assumed before. Its time scale is infinite because there is no memory decay (Figure 4B and 4C, top). Hence, unlike in leaky integration, the joint distribution of the latent states in perfect integration does not reach a steady state (Figure 4C, bottom).

**Figure 4:**
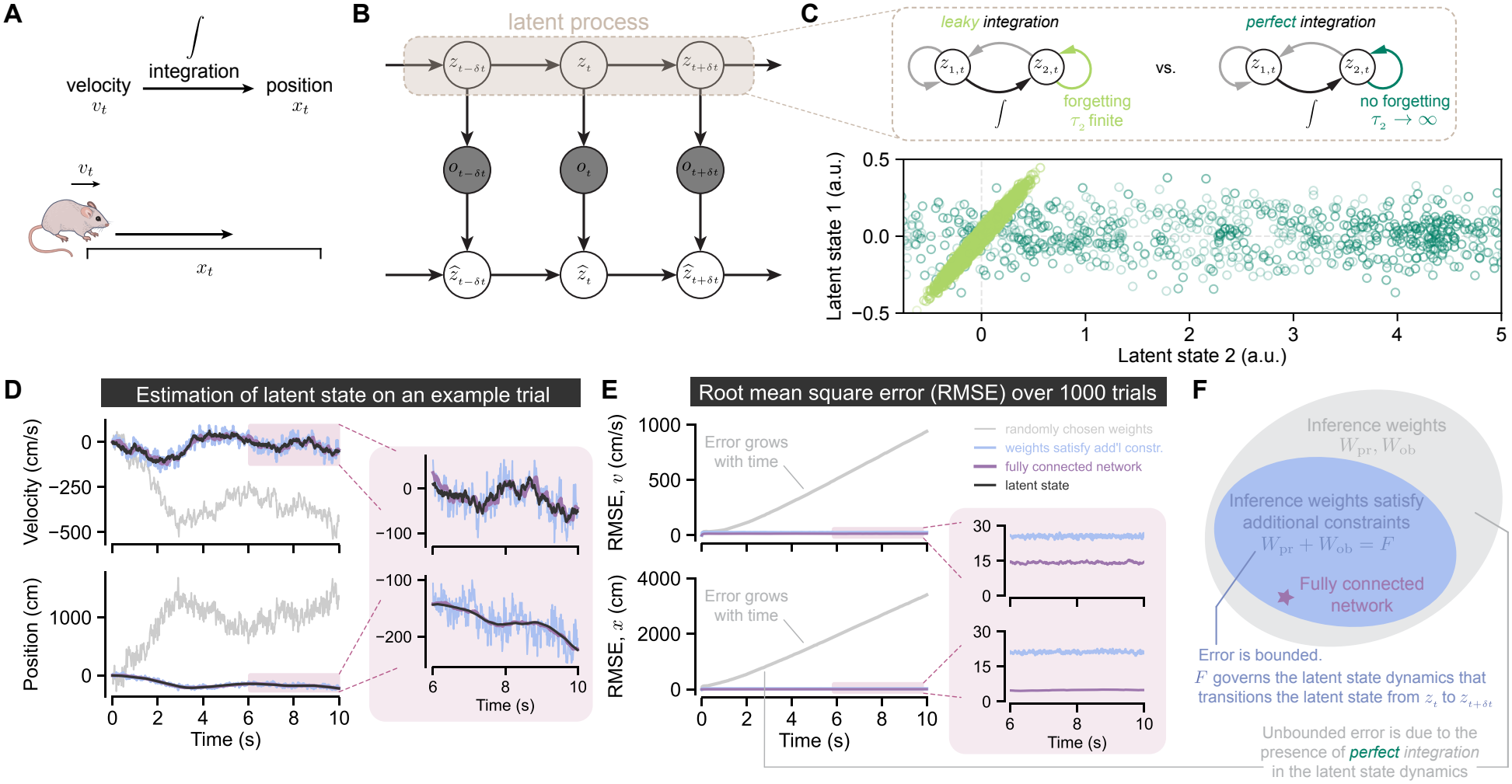
Latent state dynamics underlying perfect integration imposes additional constraints on inference weights. (A) Schematic of an animal navigating in one dimension by continuously integrating its velocity to compute its current spatial position. (B) Graphical model highlighting the stochastic latent process (beige) governing how the latent states evolve, which determines whether they jointly reach a steady state. (C) Top: Schematics comparing two classes of latent state dynamics in which *z*_2_ accumulates fluctuations in *z*_1_ (e.g., *z*_1_ is velocity and *z*_2_ is position). In leaky integration (top left), *z*_2_ gradually forgets information about *z*_1_ far into the past via a memory decay set by a finite time scale *τ*_2_. This causes the latent state dynamics to be mean-reverting, such that the latent states reach a steady-state distribution (bottom, lime green; dots = latent states across time). In perfect integration (top right), in contrast, the time scale *τ*_2_ is infinite and there is no memory decay. This causes the latent states to diffuse along the *z*_2_ dimension (bottom, emerald green; diffusion beyond plot boundaries). (D) Estimation of a simulated sequence of velocity (top) and position (bottom) latent states on an example synthetic trial. A network with randomly chosen inference weights (light grey) quickly deviates from the latent states (black). In contrast, the fully connected network (plum purple) and the network whose weights satisfy additional constraints (periwinkle) follow the latent states, with the former tracking the latent states more closely (inset). (E) Root mean square error (RMSE) in estimating the velocity (top) and position (bottom) latent states, averaged over 1,000 simulation trials. RMSE for the network with randomly chosen inference weights (light grey) grows with time. RMSEs for the fully connected network (plum purple) and the network whose weights satisfy additional constraints (periwinkle) remain constant in time, with the former achieving lower RMSE (inset). (F) When the latent state dynamics implement perfect integration, most choices of network inference weights lead to inference errors that grow unbounded with time (grey). A subset of weights that satisfy additional constraints such that the time scale of dynamics inference matches that of the latent state dynamics (periwinkle ellipse) yields bounded inference error (see Supplemental Information for details of these constraints). Within this subset, the fully connected network (plum purple star), which implements the Bayesian ideal observer, attains the lowest inference error.

Perfect integration puts stronger constraints on the network weights in Equation 1 than leaky integration. In particular, perfect integration requires the estimates to mimic the dynamics of the latent states to ensure that the estimates “keep up” with the latent states (Figures 4D and 4E). It suffices to tune the network weights such that the estimates evolve with dynamics that is compatible with that of the latent states (Methods, Supplemental Information). For most other weights, the inference error grows with time (Figures 4D and 4E). Thus, out of all possible network weights, only a small subset leads to bounded inference errors (Figure 4F). Within this subset of viable network weights, the fully connected network achieves the lowest inference error (Figure 4E, inset, and 4F, star).

Let us now analyze and compare different potential inference strategies underlying path integration in spatial navigation. In the hippocampal formation, neural correlates of self-motion and spatial variables suggest that neural populations represent and track both an animal’s velocity and its position [22, 26, 28]. Behavioral evidence and neurophysiological studies support a continuous attractor network model of spatial navigation, which posits that animals integrate their velocity estimates to update their position estimates [29–31]. This suggests a feedforward flow of information from velocity to position estimates, in line with the architecture of a constrained network like the one introduced above. However, such an architecture ignores that the animal’s velocity can be estimated from observing how position changes across two successive time steps. Such a computation would require feedback from populations estimating position to those estimating velocity, in line with the architecture of the fully connected network. Recurrent projections in navigation centers provide an anatomical substrate for such feedback [46], but it remains unclear whether they fulfill this specific purpose. More importantly, would such a recurrent network architecture even improve the tracking of both velocity and position when compared to one lacking position-to-velocity feedback? This is the question we turn to next.

To ask whether position-to-velocity feedback yields any benefits for spatial navigation, let us again assume that an animal uses noisy observations of sensory cues, such as vestibular signals and visual landmarks, to track its own velocity and position as it navigates through a one-dimensional environment (Figure 4A). Here, we focus on the information that the observations carry without making additional assumptions about how this information is extracted from sensory inputs. As such, we do not distinguish between sensory modalities of the observations. For example, position observations could come from seeing a stationary landmark or smelling a localized odor. We model the brain’s navigation circuit as either fully connected or constrained by the lack of position-to-velocity feedback, and we compare tracking performance and network weights between these two network architectures (Figure 5A). For both networks, position inference improves as observations about velocity and position, 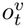 and 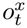, become more precise (Figure 5B, left and middle). For the fully connected network, velocity inference similarly improves (Figure 5C, left). In particular, when velocity observations 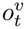 are noisy, the fully connected network uses position-to-velocity feedback to improve its velocity inference by relying on position observations 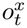, illustrating the benefits of such feedback.

**Figure 5:**
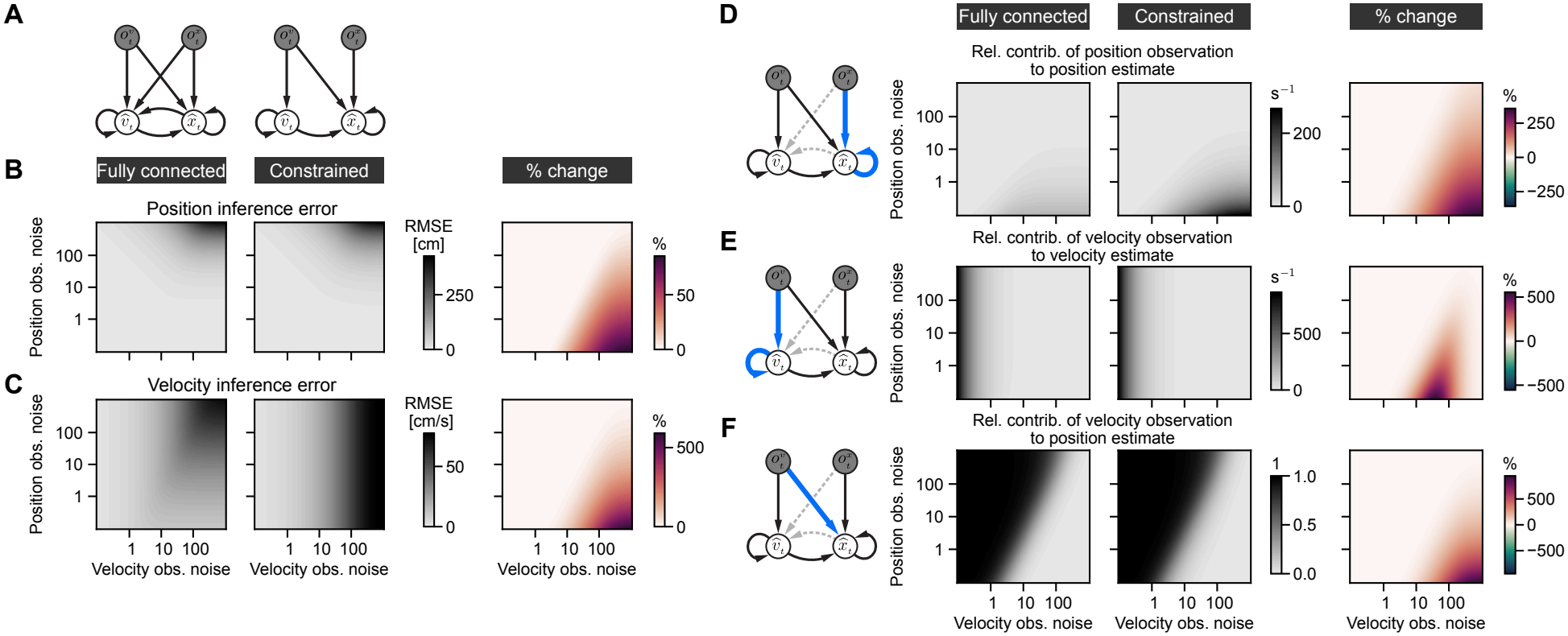
Constrained network compensates for lack of position-to-velocity feedback by prioritizing observations to mitigate navigation error. (A) Schematic of fully connected (left) and constrained (right) networks for inferring position *x* and velocity *v* during spatial navigation. (B) Position inference error (root mean square error, RMSE; greyscale) of the fully connected (left) and constrained (middle) networks for different position and velocity observation noise magnitudes, and percent RMSE increase (right) for the constrained network relative to the fully connected network. (C) Similar to (B), but for velocity inference error. (D) The inference weights in the respective networks reflect how these networks balance predictions and observations. First (leftmost) column: We quantify how a network’s position estimate 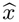 relies on observations *o*^*x*^ over predictions as the difference between observation and prediction weights highlighted in blue. Second and third columns show the position estimate’s relative reliance on *o*^*x*^ (greyscale) across different position and velocity observation noise magnitudes for the fully connected (second column) and constrained (third column) networks. Fourth column: Percent change in the constrained network’s relative reliance on *o*^*x*^ compared to that of the fully connected network. (E) Similar to (D), but for the relative reliance of the velocity estimate 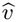 on velocity observations *o*^*v*^ over velocity predictions. (F) Similar to (D), but for the relative reliance of the position estimate 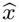 on velocity observations *o*^*v*^. Here, we quantify this relative reliance as the observation weight conveying *o*^*v*^ to 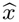, rather than as the difference between a pair of weights. See Methods for details.

In contrast, the constrained network cannot benefit from such feedback. As velocity inference is decoupled from position inference in the constrained network (Figure 5A, right), position observations 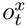 cannot improve velocity inference; indeed, velocity inference performance is independent of the reliability of 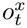 (Figure 5C, middle). As a result, the constrained network infers velocity much more poorly than the fully connected network when 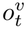 are noisy but 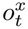 are reliable (Figure 5C, right). Worse velocity estimates further worsen position estimates as velocity estimates contribute to position inference via feedforward information flow. Nevertheless, the relative worsening of position estimates is most pronounced in regimes with already low position inference errors (Figure 5B) such that, overall, the lack of position-to-velocity feedback leaves position inference mostly intact.

To better understand how the constrained network compensates for the lack of position-to-velocity feedback, we examined how it adjusts the balance between prediction and observation as reflected in its network weights (Figures 5D–5F). Both network architectures rely more on observation than prediction as observations become more precise (Figures 5D–5F, left and middle). However, the constrained network further boosts its reliance on observations across a wide range of observation noise magnitudes (Figures 5D–5F, right). This difference tends to be greatest when position-to-velocity feedback is most useful—when 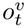 are noisy but 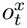 are precise—and its loss would have the greatest impact on the constrained network’s inference performance. In this case, the strategic reorganization of its network weights to prioritize observations allows the constrained network to limit its performance loss.

### Anterodorsal thalamic nucleus activity during navigation is better described by a constrained network than a fully connected network

Having explored the functional role of feedback from spatial to self-motion variables, we sought to identify the signatures of such feedback, or lack thereof, in navigation centers of the brain. One straightforward prediction arising from our work is that better position observations should improve velocity estimates in fully connected networks, but not in constrained networks that lack position-to-velocity feedback (Figure 5C).

We tested this prediction in the mouse head-direction (HD) system by re-analyzing population calcium imaging data from the anterodorsal nucleus (ADn) of the thalamus in freely moving mice [47]. Even though our theory assumes linear latent states, its results also apply to periodic ones, such as HD, as long as HD inference errors remain small compared with the full circle. Thus, as a start, we sought to test whether angular head velocity (AHV) inference in ADn worsens as HD observations become noisier. To do so, we considered a two-minute period in each session (n = 120 sessions, 102 after exclusions; Methods) during which the animal navigated on a circular platform in the presence of a stationary visual cue (light) and the ensuing two-minute period when the animal navigated in the same arena but in darkness (dark) (Figure 6A). We interpreted the light periods with the visual landmark as periods of low HD observation noise while the dark periods served as periods of high HD observation noise, even if mice could still potentially rely on residual odor cues in the arena for navigation. In contrast, we assumed that the mouse experienced similar levels of AHV observation noise across both light and dark periods in its vestibular and proprioceptive signals.

**Figure 6:**
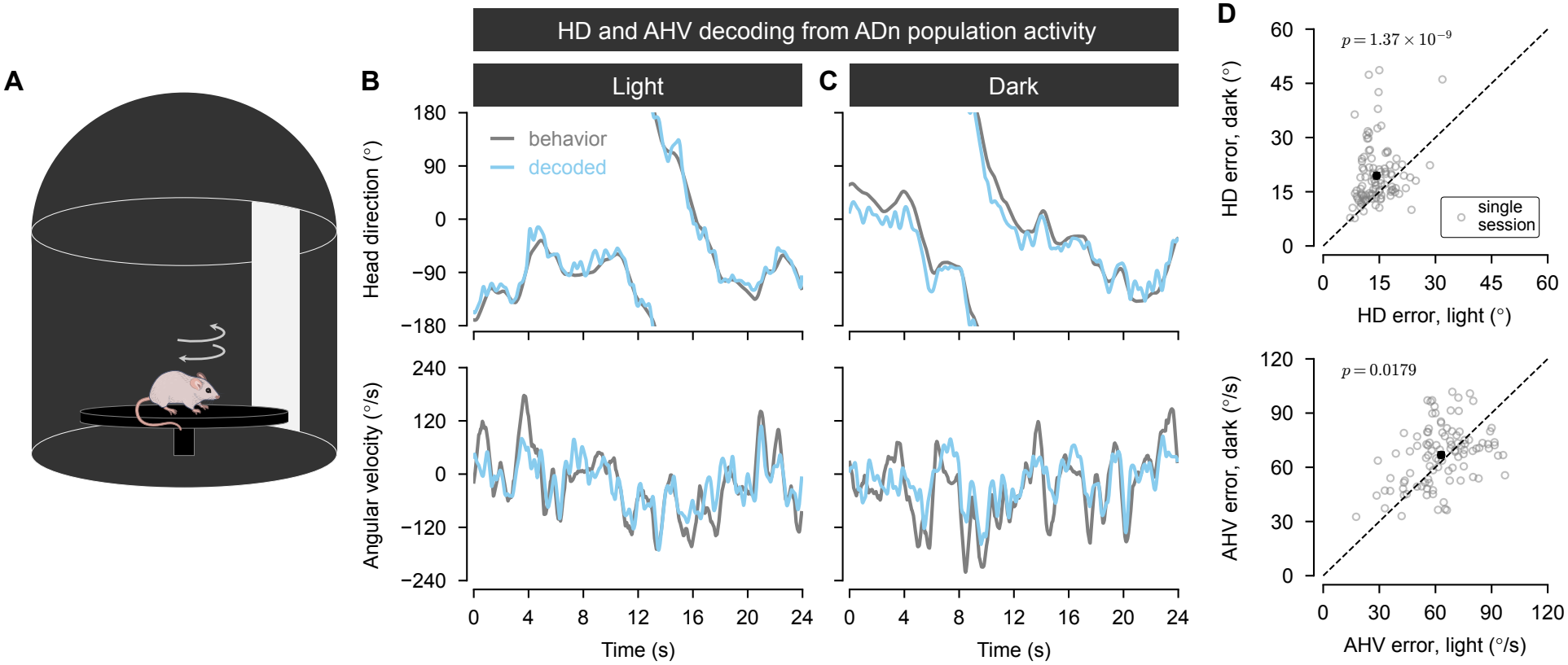
Comparing head direction (HD) and angular head velocity (AHV) neural decoding between high and low HD observation noise. (A) Schematic of behavioral arena. Mice moved freely on a raised circular stationary platform. During light periods (low HD observation noise), a single white vertical stripe was displayed on the surrounding LED screen and served as a stable visual cue. During dark periods (high HD observation noise), the visual cue was turned off and the LED screen remained black. (B) Moment-by-moment behavioral (grey) and decoded (light blue) HD (top) and AHV (bottom) estimates during the light period of an example session. (C) Same as (B), but for the dark period of the same example session. (D) Comparison of decoding error between light and dark periods. Top: Scatter plot of HD decoding error (mean absolute angular difference between behavioral HD and decoded HD) during light versus dark period for each session. Bottom: Scatter plot of AHV decoding error (RMSE between behavioral AHV and decoded AHV) during light versus dark period for each session. Open circle: error averaged over time bins for each session. Filled circle: mean decoding error across sessions (SEM error bars too small to be visible). Reported p-values are those of a one-sided paired t-test (see main text).

To assess the accuracy of HD and AHV inference in the ADn, we decoded the animal’s behavioral HD and AHV from deconvolved calcium activity of ADn neural populations (Figures 6B and 6C; Methods). Since we do not know the exact form of the animal’s readout, we assumed that the animal’s readout is at least as accurate as our best-performing decoder. While ADn neurons are known to be selective for HD, only a minority are weakly tuned to AHV. Nevertheless, our decoders could decode both HD and AHV (shuffling analysis, Figure S2), suggesting that an AHV signal is present in ADn population activity. We used our HD and AHV decoding errors as upper bounds on the ADn neurons’ errors in inferring HD and AHV.

To test our prediction, we first confirmed that the visual cue in the arena did, in fact, convey information about HD to the ADn. Indeed, we found that HD decoding was better in light than in dark periods (Figure 6D, top; paired t-test: *t*_101_ = −6.53, one-sided, *p* = 1.37 × 10^−9^), implying that HD observations are more informative in light periods. We then compared the AHV decoding error between light and dark periods and observed marginally better AHV decoding in light periods, with a small effect size (Figure 6D, bottom; paired t-test: *t*_101_ = −2.13, one-sided, *p* = 0.0179). This clearly showed that visual landmarks improved HD estimates, but left their impact on AHV estimates unresolved, because a small AHV improvement in light periods could also arise from visual motion cues. Thus, this prediction by itself did not provide definitive evidence for one network architecture over the other.

As multiple factors could obscure the differences between the two network architectures, we pursued a more fine-grained analysis that focuses on the consistency, or coupling, between the ADn’s HD and AHV estimates. Since the constrained network decouples AHV inference from HD inference, we expected our model networks to differ in the degree to which their HD and AHV estimates reflect the coupling of HD and AHV through kinematics. Before turning to model predictions, we assessed this consistency in the HD and AHV estimates decoded from ADn activity. Specifically, for each session, we computed the correlation, *ρ*_HD_, between the unwrapped HD estimates and the time-integrals of the AHV estimates, akin to accumulated head rotations, for light and dark periods separately (Figures 7A and 7B, top). Conversely, we also examined the correlation, *ρ*_AHV_, between the momentary AHV estimates and the time-derivative of the HD estimates (Figures 7A and 7B, bottom). If HD and AHV estimates perfectly reflected the animal’s actual HD and AHV, both *ρ*_HD_ and *ρ*_AHV_ would equal one. For most sessions, decoded HD estimates were indeed highly correlated with time-integrals of the AHV estimates (Figure 7C; correlations significantly positive; one-sample t-tests on Fisher-transformed correlations: *t*_101_ = 9.58, one-sided *p* = 3.79 × 10^−16^ (light); *t*_101_ = 11.5, one-sided *p* = 2.69 × 10^−20^ (dark)). AHV estimates and the time-derivative of HD estimates were also correlated, albeit more weakly (Figure 7D; correlations significantly positive; one-sample t-tests on Fisher-transformed correlations: *t*_101_ = 19.1, one-sided *p* = 1.52 × 10^−*35*^ (light); *t*_101_ = 17.9, one-sided *p* = 2.31 × 10^−33^ (dark)); notably, *ρ*_AHV_ during light periods was also correlated with *ρ*_AHV_ during dark periods from the same session (Figure S4B).

**Figure 7:**
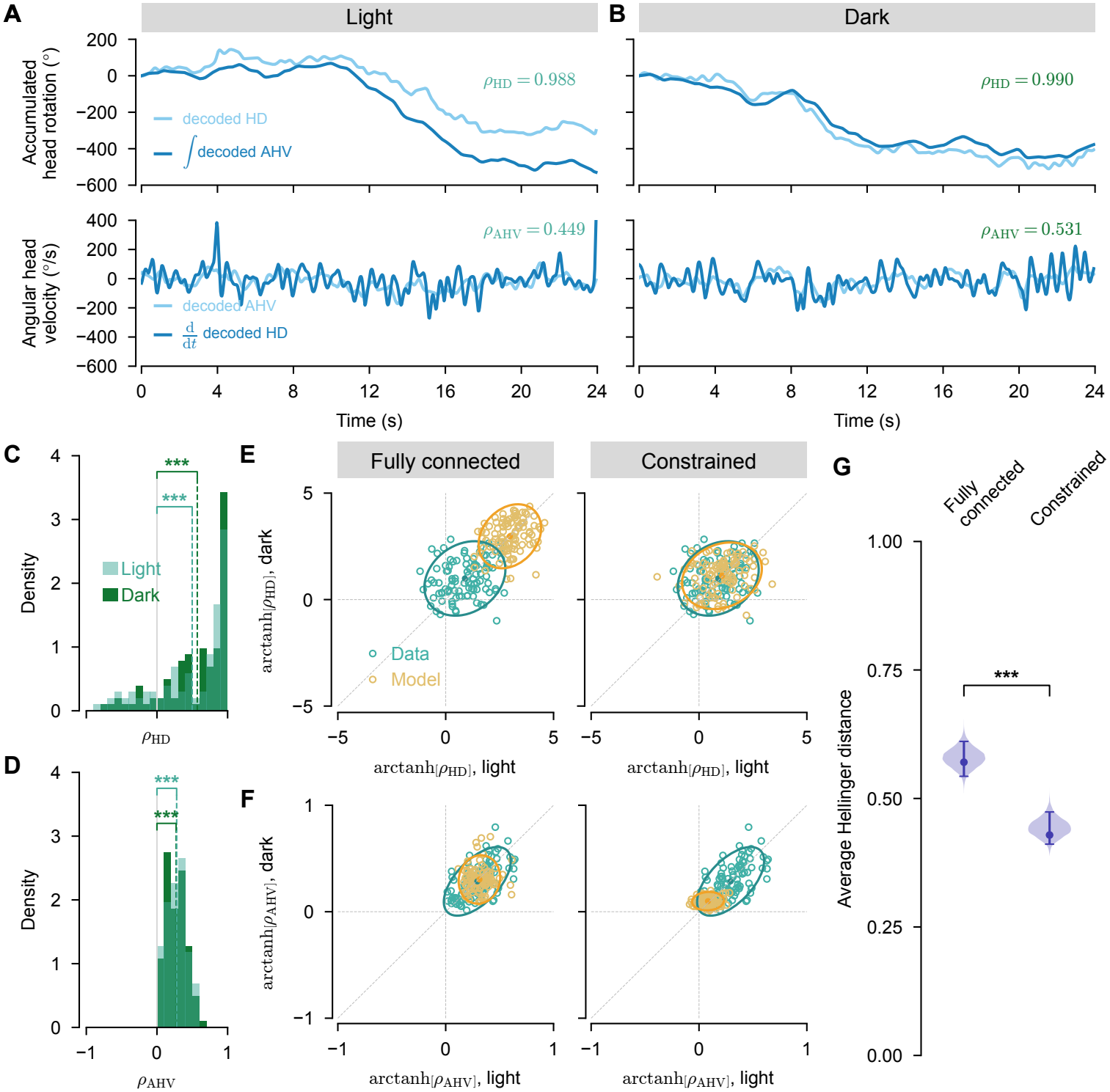
Self-consistency between HD and AHV signals decoded from ADn population activity is better described by the constrained network. (A) Top: Unwrapped decoded HD estimate (light blue) and the time-integral of the decoded AHV estimate (dark blue) during the light period of an example session (same session as in Figures 6B and 6C). Bottom: Decoded AHV estimate (light blue, same as Figure 6B, bottom panel) and the time-derivative of the decoded HD estimate (dark blue). (B) Same as (A), but for the dark period of the same example session. (C) Histogram of Pearson correlations *ρ*_HD_ between unwrapped decoded HD estimates and the time-integral of the decoded AHV estimates across all sessions, computed separately for light (light teal) and dark (dark teal) periods. \*\*\**p <* 0.001 (D) Histogram of Pearson correlations *ρ*_AHV_ between decoded AHV estimates and the time-derivative of the decoded HD estimates across all sessions, computed separately for light (light teal) and dark (dark teal) periods. \*\*\**p <* 0.001 (E) Comparison of *ρ*_HD_ measured in neural data (teal) and *ρ*_HD_ observed in model simulations (gold). Left: Scatter plots of Fisher *z*-transformed *ρ*_HD_ measured in neural data (teal) and those observed in simulations of the fully connected network (gold). Right: Scatter plots of Fisher *z*-transformed *ρ*_HD_ measured in neural data (teal) and those observed in simulations of the constrained network (gold). Each scatter point corresponds to one session. Ellipses indicate iso-density contours (2 SD) of bivariate normal distribution fits to scatter points. (F) Similar to (E), but for *ρ*_AHV_. (G) Hellinger distance (smaller = more similar) between the distribution of Fisher *z*-transformed correlations measured in neural data (teal in (E) and (F)) and the distribution of Fisher *z*-transformed correlations observed in model simulations (gold in (E) and (F)), averaged across *ρ*_HD_ and *ρ*_AHV_. Violin plots show bootstrapped distributions (10,000 bootstrap samples). Error bars show 95% confidence intervals. \*\*\**p <* 0.001

To see which of the two network architectures could replicate these patterns, we simulated sequences of HD and AHV estimates for both network architectures and used these estimates to compute the correlation measures *ρ*_HD_ and *ρ*_AHV_ (Figure S4). A fair comparison, however, required us to consider that errors in HD and AHV estimates decoded from neural populations have at least two sources: (i) ADn’s inference errors reflecting the animal’s cognitive process, and (ii) the researcher’s measurement errors originating from noisy neural recordings of a limited number of neurons. In their basic forms, our models predict only inference errors. To take measurement errors into consideration, we assumed that the two error types are statistically independent and that the inference error accounted for an *a priori* unknown fraction of the overall mean squared error in HD and AHV estimates decoded from neural data. We in turn treated these fractions (one for HD, one for AHV) as model parameters and tuned them for the two network architectures separately to maximize the match between the correlations observed in model predictions and those measured in neural data (Figures S5 and S6; Tables 1 and 2 in Methods). For a particular fractional split of total error into inference and measurement errors, we determined the observation noise variance for each network architecture via its respective theoretical relationship between the inference error and the observation noise variance (Figures 5B and 5C; Methods). Using this observation noise variance, we then generated synthetic data to compute HD and AHV estimates for each network architecture, added synthetic measurement noise, and used the resulting measurement-noise-corrupted HD and AHV estimates to compute the aforementioned correlation measures (Methods). For each network architecture, we thus arrived at a collection of *ρ*_HD_ and *ρ*_AHV_ across light and dark periods (Figure S4).

**Table 1.**
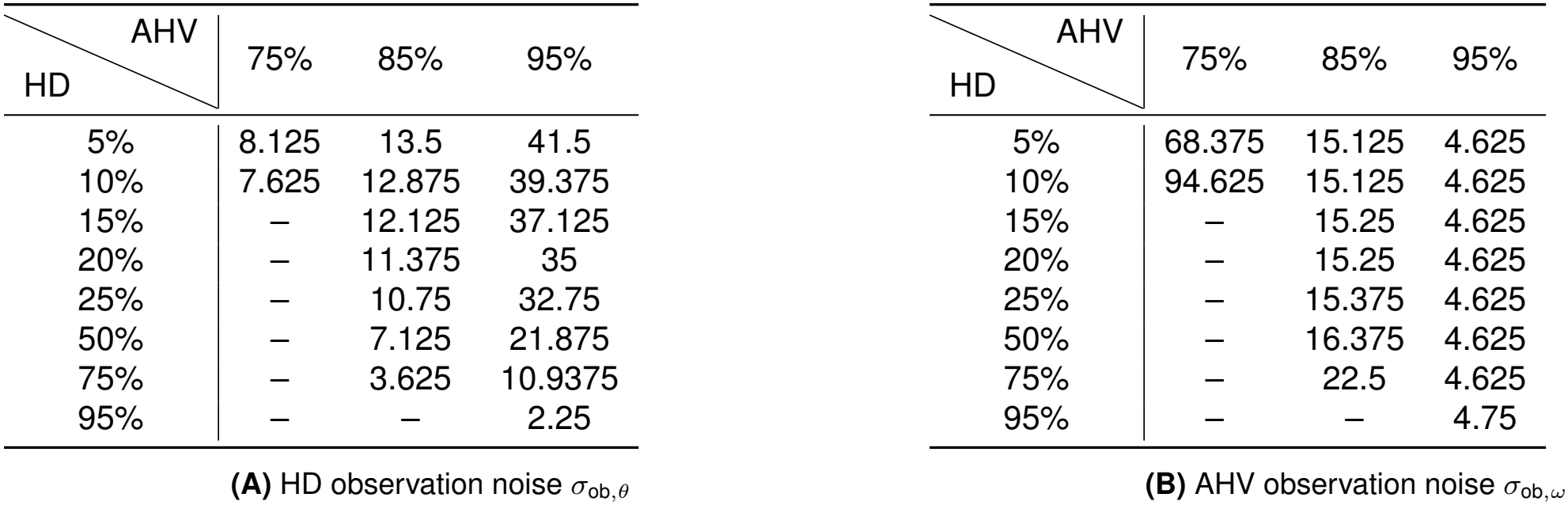
Estimated observation noise magnitudes for the fully connected network for different assumed fractions that measurement noise contributes to the HD (rows) and AHV (columns) decoding errors.

| AHV<br>HD | 75% | 85% | 95% | AHV<br>HD | 75% | 85% | 95% |
|---|---|---|---|---|---|---|---|
| 5% | 8.125 | 13.5 | 41.5 | 5% | 68.375 | 15.125 | 4.625 |
| 10% | 7.625 | 12.875 | 39.375 | 10% | 94.625 | 15.125 | 4.625 |
| 15% | – | 12.125 | 37.125 | 15% | – | 15.25 | 4.625 |
| 20% | – | 11.375 | 35 | 20% | – | 15.25 | 4.625 |
| 25% | – | 10.75 | 32.75 | 25% | – | 15.375 | 4.625 |
| 50% | – | 7.125 | 21.875 | 50% | – | 16.375 | 4.625 |
| 75% | – | 3.625 | 10.9375 | 75% | – | 22.5 | 4.625 |
| 95% | – | – | 2.25 | 95% | – | – | 4.75 |

**(A)** HD observation noise *σ*<sub>ob,*θ*</sub>
**(B)** AHV observation noise *σ*<sub>ob,*ω*</sub>

**Table 2.**
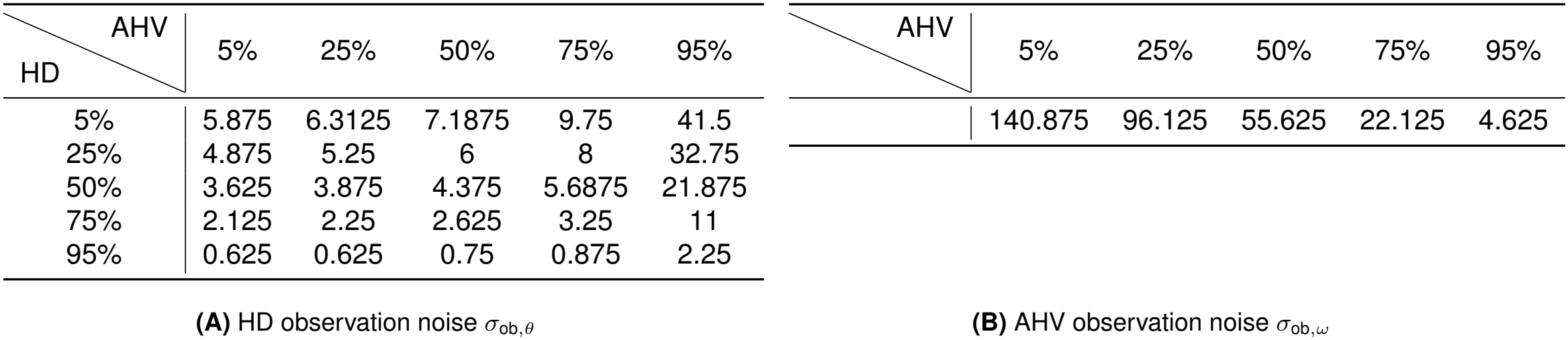
Estimated observation noise magnitudes for the constrained network for different assumed fractions that measurement noise contributes to the HD (rows, only for HD observation noise) and AHV (columns) decoding errors.

| AHV<br>HD | 5% | 25% | 50% | 75% | 95% | AHV | 5% | 25% | 50% | 75% | 95% |
|---|---|---|---|---|---|---|---|---|---|---|---|
| 5% | 5.875 | 6.3125 | 7.1875 | 9.75 | 41.5 |  | 140.875 | 96.125 | 55.625 | 22.125 | 4.625 |
| 25% | 4.875 | 5.25 | 6 | 8 | 32.75 |  |  |  |  |  |  |
| 50% | 3.625 | 3.875 | 4.375 | 5.6875 | 21.875 |  |  |  |  |  |  |
| 75% | 2.125 | 2.25 | 2.625 | 3.25 | 11 |  |  |  |  |  |  |
| 95% | 0.625 | 0.625 | 0.75 | 0.875 | 2.25 |  |  |  |  |  |  |

**(A)** HD observation noise *σ*<sub>ob,*θ*</sub>
**(B)** AHV observation noise *σ*<sub>ob,*ω*</sub>

To compare model predictions to neural data, we assessed the similarity between each network architecture’s pattern of *ρ*_HD_ and *ρ*_AHV_ and the pattern of *ρ*_HD_ and *ρ*_AHV_ estimated from ADn activity. For both correlation measures, we were interested not only in their average values but also in how they were related across light and dark periods. To characterize the full distributions of *ρ*_HD_ and of *ρ*_AHV_ across light and dark periods, we applied the monotonic Fisher’s *z*-transformation to each *ρ*_HD_ and *ρ*_AHV_ to eliminate boundary effects (Methods). Plotting the transformed *ρ*_HD_ during dark periods against the transformed *ρ*_HD_ during light periods (and likewise for *ρ*_AHV_) (Figures 7E and 7F), we observed that the transformed correlations estimated from simulated and neural data were all approximately normally distributed (Figure S3). By fitting bivariate normal distributions to the transformed *ρ*_HD_ and *ρ*_AHV_ for both the neural data and each of the two network architectures, we could in turn quantify how well each of the models was able to explain the data (Methods). This revealed that the consistency between the ADn’s HD and AHV estimates is better overall described by the constrained network than the fully connected network (Figure 7G; bootstrap, one-sided *p* = 0). Our analysis thus suggests that neurons in the ADn do not support functional feedback that relays HD information to their AHV representation.

## DISCUSSION

Adaptive behavior requires animals to keep running estimates of task-relevant latent states, such as HD and AHV during navigation, by combining noisy sensory evidence with an internal model [15, 48]. At the same time, the neural circuits that encode these estimates operate under developmental and metabolic cost constraints [39]. We developed a normative framework that asks how optimal inference changes when the exchange of information between latent state estimates is constrained. We found that while such constraints prevent observers from fully exploiting the structure linking latent states, constrained observers partly compensate by shifting weight from internal predictions to external evidence. Applying our framework to spatial navigation, we compared two candidate strategies for inferring spatial and self-motion variables. The fully connected network permits the two sets of variables to inform each other reciprocally, as Bayes-optimal inference requires. The constrained network performs path integration but lacks feedback from spatial variables to self-motion, in line with continuous attractor network models. Despite being suboptimal, the constrained network infers spatial variables nearly as accurately as the fully connected one across a wide range of latent time scales and observation noise levels. Comparing the coupling between HD and AHV estimates in the ADn against each model’s predictions, we found the constrained network to be the better overall account. Navigation computations in the ADn thus appear to reflect a constraint on information exchange between latent state estimates—one that costs little in the accuracy of the spatial estimates that navigation depends on.

In our framework, we imposed hard constraints on the interaction between latent state estimates by fixing particular network weights to zero. This departs from previous work that introduces soft constraints through the objective function. One such approach, motivated by bounded optimality [21], penalizes the information that an observer’s belief carries about latent states [40–42]. A second line of work, extending efficient coding, imposes a cost on encoding sensory information used for inference and prediction [43, 44, 49, 50]. While these approaches make the costs explicit, the resulting cost-aware strategies weaken network connections but almost never eliminate them altogether. Graded weakening is a plausible response to metabolic cost. Developmental cost, however, is largely paid in establishing a projection rather than in scaling its strength, and should therefore favor removing connections outright. To capture this kind of cost, we model the constraint itself—the consequences of the cost—rather than the cost that gives rise to it. This leaves the biological cost unquantified and unweighted against inference performance. In return, a hard constraint requires no quantification of the relation between accuracy and cost, an exchange rate that is itself hard to set.

Our network models do not treat self-motion as a deterministic sensory input to navigation circuits, as most navigation models do [33–37]; instead, our models regard self-motion as a latent state that needs to be inferred from noisy sensory observations, as some recent studies have done [15, 51–54]. In these studies, however, spatial and self-motion variables are inferred separately. Bayes-optimal inference instead couples them [55]: Self-motion estimates should inform spatial estimates via path integration, and spatial estimates should in turn inform self-motion estimates through some form of functional feedback. We tested the latter in the ADn, and our analysis argues against it. Our theory also explains why such feedback may be dispensable. Its absence degrades AHV accuracy substantially only in extreme environmental regimes when AHV observations are very noisy and HD observations very precise (Figures 5B and 5C), and even then the deleterious impact on HD inference performance is modest in absolute terms. Since a key goal of navigation is to localize or orient oneself relative to external landmarks, an animal may have little reason to infer self-motion precisely. We took the conservative approach of weighing spatial and self-motion estimates equally in our objective function. How the relative utility of latent states shapes the inference strategy an animal adopts is a question for future work.

Our evidence for the absence of HD-to-AHV feedback pertains to the ADn; feedback from spatial to self-motion variables may still exist elsewhere in the navigation circuit. ADn neurons are strongly tuned to HD whereas only a minority show mild AHV tuning [23, 56–60]. That we could nonetheless decode AHV from ADn populations suggests that AHV information is distributed across the co-activity patterns of these neurons, plausibly in a subspace separate from the one carrying HD information. It is also possible that this AHV information is inherited from other brain areas rather than computed locally. AHV signals are present in brainstem nuclei upstream of the ADn, including the dorsal tegmental nucleus [61, 62] and the lateral mammillary nucleus [63], and neurons in the retrosplenial cortex and parahippocampal region are highly selective for AHV [27, 28]. Our framework predicts that, if these brain areas receive HD feedback to refine AHV estimates, AHV decoded from these populations should improve when HD observations improve—in light relative to darkness, for instance—and their HD and AHV estimates should show the coupling predicted by the fully connected network. Future work might examine information flow across other brain areas and test whether any of these inter-areal relays conveys HD information to AHV-selective populations and refines AHV representation.

Multi-region population recordings have inspired a family of unsupervised methods to infer the latent signals that brain areas communicate [64–67]. These methods recover statistical relationships between areas from data but do not, on their own, reveal what computations those relationships serve. Our approach provides a complementary perspective in which the computation is specified but not the generative model for neural activity. Our models therefore interpret constrained inference strategies in terms of how they weigh internal predictions against external evidence, without committing to the neural dynamics that would implement the corresponding updates of and interactions between latent state estimates. Two further assumptions limit the reach of our models. First, we assume linear latent dynamics and Gaussian noise, and treat HD as a linear rather than circular variable, for analytic tractability and interpretability of the model parameters. Relaxing these assumptions would allow richer latent dynamics and more complex interactions between latent states. Second, our models take observations as given and do not specify how the brain extracts them from raw sensory inputs. Recent work incorporating an image-computable model of how retinal inputs shape spatial uncertainty indicates one way forward [68]. Linking sensory inputs and internal neural dynamics to normative inference models will be critical for understanding the distributed computations that underlie complex behavior.

## ACKNOWLEDGEMENTS

We thank Venkatesh Murthy, Christopher Harvey, Gabriel Kreiman, Rachel Wilson, and members of the Drugowitsch lab for feedback on the work. In particular, we are grateful to Zaki Ajabi for insightful feedback on the data analysis, and Johannes Bill and Anna Kutschireiter for valuable discussions in the early stages of the work. The work was supported by a National Science Foundation Graduate Research Fellowship (A.C., DGE2140743), a James S. McDonnell Foundation Scholar Award for Understanding Human Cognition (J.D., grant 220020462), and two NIH BRAIN Initiative grants (J.D., R34NS123819 & U19NS118246).

## Author contributions

A.C. and J.D. conceptualized and designed the research. A.C. developed the theory and performed the analysis. A.C. and J.D. interpreted the results. A.C. wrote the initial draft of the manuscript. A.C. and J.D. revised the manuscript.

## METHODS

### Generative model

We consider a continuous-time state-space model whose latent state *z*_*t*_ = [*z*_1,*t*_ … *z*_*n,t*_]^*⊤*^ evolves according to a zero-mean multivariate Ornstein-Uhlenbeck (OU) process,

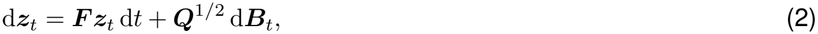

where *Q* = *Q*^1*/*2^(*Q*^1*/*2^)^*⊤*^ is the process-noise covariance matrix per unit time (also known as the intensity), and *B*_*t*_ is a multi-dimensional Wiener process, or Brownian motion, with *B*_*t*+*δt*_ − *B*_*t*_ ∼ *N* (0, *δt*). The dynamics matrix *F* governs the deterministic component of the latent state’s time-evolution, such that *e*^*F* δ*t*^ propagates the mean of the latent state from time *t* to *t* + *δt*. At each moment in time, the observer makes a noisy observation *o*_*t*_ of the latent state. Over a short time interval *δt*, this observation is distributed as *o*_*t*_ *∼ N* (*z*_*t*_, *R/δt*), where *R* is the observation-noise covariance matrix per unit time (intensity). The observation noise thus grows as *δt* shrinks, because the observer has less time to average out the noise. Describing continuous-time observations in this way is a common simplification that is only approximately correct. It becomes exact in the limit *δt →* 0, on which all continuous-time results are based. A mathematically rigorous treatment, in which observations follow a stochastic differential equation analogous to Eq. 2, is given in Supplemental Information (Sec. 1.1 and the beginning of Sec. 2). All transformations of the latent state in our model are linear, and all noise terms additive and Gaussian. In Supplemental Information, we provide both the continuous-time and the equivalent discrete-time formulations for Eq. 2, as well as the conversion between the two. When the latent state is scalar, Eq. 2 reduces to

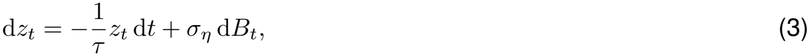

where *τ* sets the time scale of the one-dimensional zero-mean OU process and *σ*_*η*_ is the standard deviation of the diffusion noise.

#### Prey-tracking

When using Eq. 2 to model the trajectories of a pair of prey animals moving on the horizon, we assume that the latent state *z*_*t*_ = [*z*_1,*t*_ *z*_2,*t*_]^*⊤*^ contains the horizontal position of each prey animal at time *t*. The interaction between *z*_1,*t*_ and *z*_2,*t*_ is symmetric and parameterized by their correlation *ρ* and individual time scales, *τ*_1_ and *τ*_2_, respectively. The dynamics matrix is then given by

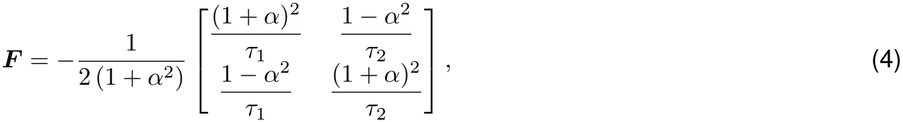

where *α* is an interpolation parameter that controls the correlation between *z*_1,*t*_ and *z*_2,*t*_. The correlation *ρ* is related to *α* by

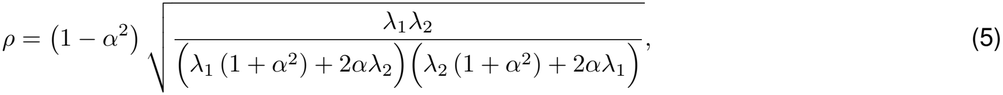

where we have defined *λ*_*j*_ *≡* 1*/τ*_*j*_ for *j* = 1, 2 to simplify notation. Hence, when *α* = 0, the prey animals’ positions *z*_1,*t*_ and *z*_2,*t*_ are perfectly correlated; when *α* = 1, they are uncorrelated. The process-noise intensity matrix is given by

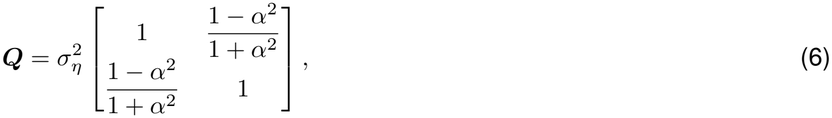

where the diagonal entries do not depend on *α*. This parameterization of *F* and *Q* ensures that the diffusion noise magnitude, or volatility, is independent of the correlation strength. The scaling of *F* further implies that, when *z*_1,*t*_ and *z*_2,*t*_ share the same time scale (that is, *τ*_1_ = *τ*_2_), the stationary variance Var [*z*_1,*t*_] = Var [*z*_2,*t*_] is also independent of the correlation (see Supplemental Information for additional details). Whereas the positions *z*_1,*t*_ and *z*_2,*t*_ of the prey animals might be correlated, we assume their respective observations 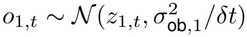 and 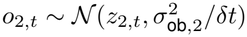 to be conditionally independent, such that the observation-noise intensity matrix *R* is diagonal.

#### Spatial navigation

When using Eq. 2 to model the joint dynamics of the position *x*_*t*_ and velocity *v*_*t*_ of an animal navigating in one dimension, the latent state *z*_*t*_ = [*x*_*t*_ *v*_*t*_]^*⊤*^ summarizes the animal’s instantaneous position and velocity. The dynamics matrix is now

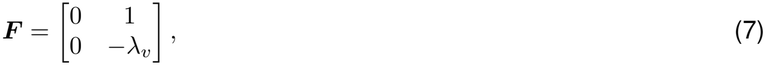

and the process-noise intensity matrix is

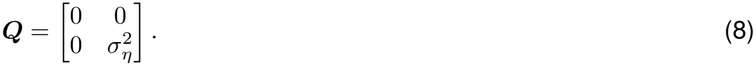

Thus, the dynamics of *v*_*t*_ follows the one-dimensional OU process in Eq. 3 with the time scale given by 1*/λ*_*v*_. The position *x*_*t*_ at time *t* is the time-integral of *v*_*t*_ up to *t* with no additional process noise introduced in the dynamics of *x*_*t*_. As a result, *x*_*t*_ and *v*_*t*_ are deterministically coupled (*x*_*t*_ integrates *v*_*t*_) but not necessarily correlated. We assume that position observations 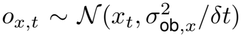 and velocity observations 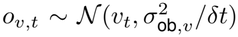 are conditionally independent, such that *R* is again diagonal.

### Steady-state inference dynamics

The observer’s estimate 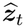 of the latent state at time *t* is inferred from past observations {*o*_*s*_}_*s≤t*_ up to *t*. The estimate is recursively updated with new observations according to

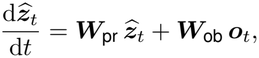

where the rate of change in 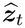 is a weighted sum of the current estimate and the incoming observation. With *o*_*t*_ understood as above, this equation is the *δt →* 0 limit of 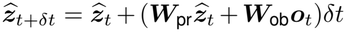. The (matrix) weights in the inference dynamics are in general time-dependent. When the parameters of the generative model, {*F, Q, R*}, are fixed, however, the inference dynamics will reach a steady state, and *W*_pr_ and *W*_ob_ become constant in time. The Bayes-optimal *W*_pr_ and *W*_ob_ that minimize the mean squared error (MSE) are given by the Kalman-Bucy filter [69].

#### Bayesian filtering in one dimension

When both the latent state and the observation are scalar, the inference dynamics reduces to

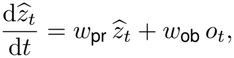

with scalar prediction and observation weights, *w*_pr_ and *w*_ob_. The Bayes-optimal (scalar) weights given by the Kalman-Bucy filter are

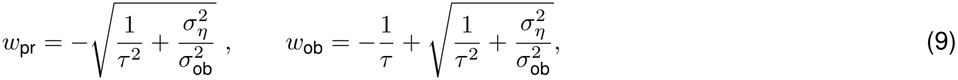

which depend on the parameters {*τ, σ*_*η*_} governing the one-dimensional OU process, Eq. 3, and the observation noise magnitude *σ*_ob_ of the generative model. The observation weight *w*_ob_ is also known as the Kalman-Bucy gain. The resulting steady-state MSE attained by the Kalman-Bucy filter is 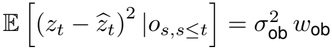. We quantified the relative contribution of internal predictions and observations to the observer’s estimate, as shown in Figure 1G, by taking the difference

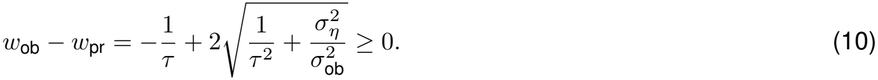

Intuitively, the sign-flipped prediction weight −*w*_pr_ is the rate at which past information is forgotten (outflow) while the observation weight *w*_ob_ is the rate at which new observations are incorporated into the estimate 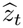 (inflow). Whereas their difference represents the net “flow” of observation information and reflects the time scale of the inference dynamics, their sum represents the rate at which observations are being “refreshed” or “turned over” and reflects the observer’s reliance on new observations in its inference. A larger difference implies that the observer relies more on incoming observations; a smaller difference implies that the observer relies more on its internal predictions based on its current estimate.

#### Bayesian filtering

In higher dimensions, the fully connected network implements the steady-state Kalman-Bucy filter and performs Bayes-optimal dynamic inference. The MSE in tracking a multi-dimensional latent state *z*_*t*_ is given by the trace of the error covariance matrix

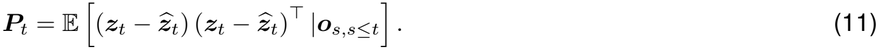

Since the Kalman-Bucy filter uses the posterior mean E[*z*_*t*_|*o*_*s,s≤t*_] as the estimate 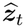, the error covariance matrix *P*_*t*_ is also the posterior covariance Cov [*z*_*t*_|*o*_*s,s≤t*_]. For a given generative model with parameters {*F, Q, R*}, we found the stationary error covariance *P* for the fully connected network offline by solving the continuous-time algebraic Riccati equation (CARE),

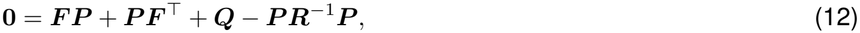

using the `scipy.linalg.solve_continuous_are` implementation. The observation weight *W*_ob_ is known as the Kalman-Bucy gain matrix and, at steady state, is given by *W*_ob_ = *P R*^−1^ while the prediction weight *W*_pr_ is given by *W*_pr_ = *F −W*_ob_. Extending the one-dimensional case to higher dimensions, we analyzed the relative contribution of internal predictions and external evidence by examining the element-wise differences between the observation and prediction weights. We quantified the balance between prediction and observation in the information flow from the *j*-th element of 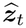 to its *i*-th element, as shown in Figures 2E and 2F, by 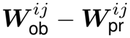.

### Optimization of constrained network weight matrices

For a given generative model, we derived a constrained network subject to restrictions on how information about the *j*-th element of 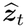 is communicated to its *i*-th element. We imposed such restrictions by initializing the prediction and observation weights of the constrained network to those of the Kalman-Bucy filter with the (*i, j*)-elements of *W*_pr_ and *W*_ob_ fixed to zero.

For prey-tracking, the latent state is two-dimensional. This means there are eight weight elements in total, four for *W*_pr_ and four for *W*_ob_. We fixed the (2, 1)-entries of the weight matrices corresponding to information flow from 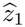 to 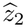 to zero. This leaves six of the eight weight elements as free parameters, which we tuned to minimize MSE via gradient descent (see Supplemental information for full description). In brief, each iteration of gradient descent was carried out in two alternating steps. In the first step, we evaluated the second-order moments 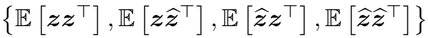 given the current *W*_pr_ and *W*_ob_ to compute *P* using Eq. 11. In the second step, we used the second-order moments to evaluate the gradient of *P* with respect to individual elements of *W*_pr_ and *W*_ob_ that are not constrained to equal zero. We set the learning rate of the gradient descent algorithm using a simple variant of a backtracking line search. In each iteration, the learning rate was initialized to 0.005 and halved repeatedly until the following two conditions were met: (i) The weight matrices updated with the current learning rate led to lower MSE and (ii) all the eigenvalues of the updated *W*_pr_ were negative. We required that the eigenvalues of *W*_pr_ be negative (that is, that *W*_pr_ be Hurwitz-stable) so that the MSE remained finite. For each optimization, we ran gradient descent for a maximum of 10^7^ iterations. We used the following convergence criterion for quantity *a*: |*a*^new^ − *a*^old^|*≤* 10^−8^(1 + |*a*^old^|). We terminated gradient descent either when every element of *W*_pr_, *W*_ob_, and *P* satisfied the convergence criterion or when the optimization maxed out the number of iterations. As in the fully connected network, we quantified the constrained network’s relative reliance on internal predictions and external evidence by the element-wise differences 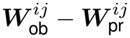 for every *i, j ∈ {*1, 2}, one of which is shown in Figure 3C.

The latent state *z*_*t*_ = [*x*_*t*_ *v*_*t*_]^*⊤*^ in spatial navigation is also two-dimensional. We fixed the weight elements representing the information flow from the position estimate 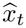 (or the position observation *o*_*x,t*_) to the velocity estimate 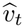 (which correspond to the (2, 1)-entries of the weight matrices) to zero. The latent dynamics for spatial navigation introduces additional constraints on the weight matrices. Since position *x*_*t*_ is the integral of velocity *v*_*t*_, the dynamics matrix *F* in Eq. 7 has a zero eigenvalue; consequently, the state covariance 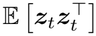, which contributes to the error covariance *P*, grows with time without bound. In Supplemental Information Sec. 2.3, we show that the MSE remains bounded if we additionally require that

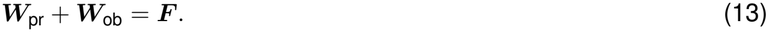

Thus, this leaves only 3 weight matrix entries as free parameters. We could optimize either the unconstrained elements of *W*_pr_ or those of *W*_ob_. Since we also need *W*_pr_ to be Hurwitz-stable, we focused on the weight elements in *W*_pr_ and optimized them via gradient descent similar to above. In each iteration, we first computed the error covariance *P* given the current prediction weight matrix *W*_pr_ by solving the continuous-time Lyapunov equation,

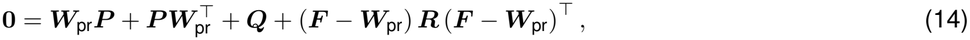

using the `scipy.linalg.solve_continuous_lyapunov` implementation. Given *W*_pr_ and *P*, we then computed the gradient of *P* with respect to the (*i, j*)-entry in *W*_pr_ by solving another continuous-time Lyapunov equation,

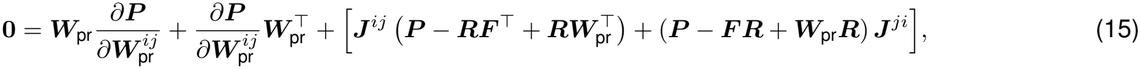

where *J*^*ij*^ is the single-entry matrix with 1 in the (*i, j*)-entry and zero everywhere else. The update to 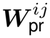 is proportional to the trace of 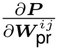 . To accelerate gradient learning, we also computed the Hessian and used Newton’s method (see Supplemental information). The learning rate is set by a backtracking line search identical to the one above, and we used the same convergence criterion. We quantified the relative contribution of internal predictions and external evidence using 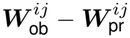 similar to the prey-tracking case with the exception of (*i, j*) = (1, 2). We noticed that 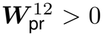, suggesting that it is not appropriate to interpret it as a forgetting rate. Furthermore, since position is the time-integral of velocity, information about past velocity summarized by 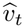 should not necessarily be forgotten or discounted. Hence, we used 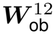 to quantify the relative contribution of velocity observations to the observer’s position estimate 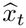. By Eqs. 7 and 13, we have that 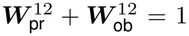 and find that 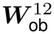 is bounded between 0 (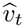dominates velocity contribution to 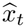) and 1 (*o*_*v,t*_ dominates velocity contribution to 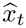).

### Analysis of ADn population activity

#### Data acquisition and artifact removal

We re-analyzed population imaging data from Ajabi *et al*. (2023) [47], in which protocols for data acquisition and preprocessing are detailed. In brief, mice moved freely on a raised circular platform either in the presence of a visual cue or in darkness while *in vivo* calcium videos of ADn neurons were recorded with a miniscope. The platform was enclosed by a surrounding LED screen and an opaque dome, blocking out light from external sources. The visual cue was a single white vertical stripe displayed on the LED screen, which otherwise remained black during darkness. Two LEDs (green and red) were attached to the miniscope for tracking the animal’s location and HD with an overhead camera. Behavioral and neural imaging data were acquired simultaneously at a sampling rate of 30 Hz. The data set consists of the deconvolved calcium activity of segmented cells from three animals across 120 sessions along with the animal’s HD estimated from behavioral video data.

For each session, we restricted our analysis to the last two minutes of the initial baseline period with a stationary visual cue, and the subsequent dark period (D1), which lasted for two minutes. Faulty HD estimation in isolated video frames resulted in temporary discontinuities in HD trajectories that we detected and removed as follows. We identified these discontinuities as time bins in which the unwrapped HD jumped by more than 1000^*°*^/s. We then split the flagged time bins by the jump’s direction, identified faulty HD estimates as two jumps in opposite directions within 10 time bins (333 ms) of each other, and replaced the HDs in artifact time bins with NaNs. Finally, we smoothed the resulting HD time series with a Gaussian kernel *G*_*σ*_ (standard deviation *σ* = 300 ms), ignoring NaNs, according to

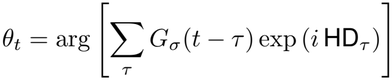

to obtain the smoothed behavioral HD, *θ*_*t*_, in each time bin. Time bins previously flagged as faulty remained set to NaN. Smoothing allowed us to further attenuate measurement noise in the HD time series owing to transient lags and jitters in the behavioral video. We used {*θ*_*t*_}_*t*_ as the behavioral HD time series in all of our analyses.

To compute the AHV time series, we unwrapped {*θ*_*t*_}_*t*_ and differentiated the unwrapped *θ*_*t*_ to obtain the AHV 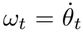 in each time bin. AHVs in artifact time bins were set to NaN. We approximated the time-derivatives using central differences, which rely on *θ*_*t±*Δ*t*_ in the time bins before and after a given time bin, to compute the time-derivatives numerically. If, for time bin *t*, the HD in the adjacent time bin *t* − Δ*t* (or *t* + Δ*t*) is NaN, we used the first-order forward (or backward) difference instead.

#### Fitting parameters of latent dynamics to behavior

We fit the inverse time constant *λ*_*ω*_ = 1*/τ* and the diffusion noise standard deviation *σ*_*η*_ of the OU process to the behavioral AHV time series {*ω*_*t*_}_*t*_ for each session, following the procedure in [70] assuming zero mean. To infer the parameters of the OU process in Eq. 3 from data sampled at 1*/*Δ*t* = 30 s^−1^, we considered its discrete-time analog, the AR(1) process:

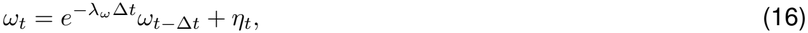

where the discrete-time process noise, or innovation, *η*_*t*_ is given by

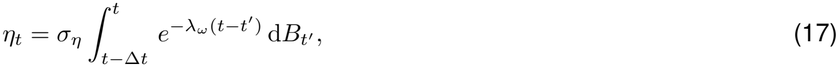

which has zero mean and is independent of *ω*_*t−*Δ*t*_.

Assuming the process is at steady state (that is, Var [*ω*_*t*_] = Var [*ω*_*t−*Δ*t*_]), we first used the method of moments to estimate the state-transition coefficient 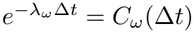 by the empirical Δ*t*-lag autocorrelation of the AHV time series *Ĉ*_*ω*_(Δ*t*). The estimate of the inverse time constant *λ*_*ω*_ is thus given by 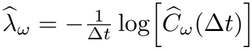.

To isolate *σ*_*η*_, we turned to Eq. 17 and computed the innovation variance,

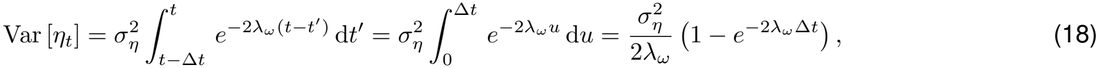

where we made the substitution *u* = *t − t*^*′*^. By Eq. 16, the innovation variance is also the Δ*t*-step prediction error variance 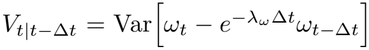, which we estimated by 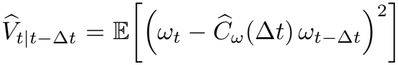. Substituting 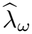 for *λ*_*ω*_ and *Ĉ*_*ω*_(Δ*t*) for 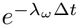 in Eq. 18, we equated Eq. 18 with 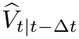 and solved for the empirical diffusion noise standard deviation

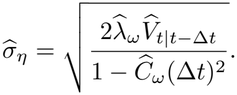

To determine the parameter values for simulating our model networks, we averaged 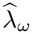 and 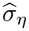 across all non-excluded sessions. We first excluded 13 sessions with below-chance-level HD or AHV decoding performance (see Methods section “Decoding AHV”) and then another 5 sessions with atypical fitted behavioral parameters 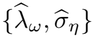 (see Methods section “Session exclusion criteria”). The mean 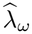 and 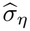 across the remaining 102 sessions were 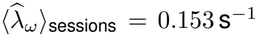 and 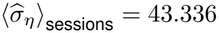 deg *·* s^−3*/*2^, respectively.

#### Decoding HD

We trained linear decoders to predict sin(*θ*_*t*_) and cos(*θ*_*t*_) in each time bin from deconvolved calcium activity. Each session consists of a two-minute light period followed by a two-minute dark period. We omitted artifact time bins in which the behavioral variable (*θ*_*t*_ or *ω*_*t*_) was NaN, and we balanced the number of time bins between light and dark periods. To include both early and late epochs of light and dark periods for training, we reserved the middle fifth of the time bins (24 s) in both the light and the dark periods as a test set in each session for predicting sin(*θ*_*t*_) and cos(*θ*_*t*_) on held-out data. We concatenated the remaining time bins to obtain the training set. We smoothed the deconvolved calcium activities (proxy for spike count) of all neurons with a shared Gaussian kernel to approximate their firing rates, where the kernel width was treated as a hyperparameter. We tuned this hyperparameter on the full training set by 4-fold cross-validation (CV): The training set was split into 4 separate segments (CV folds), with each CV fold containing equal numbers of time bins from light and dark periods, and the decoder was trained on 3 folds and tested on the remaining validation fold. We evaluated decoder performance on 5 log-evenly spaced kernel widths {0.0316 s, 0.0750 s, 0.178 s, 0.422 s, 1 s} and, for each session, used the kernel width that led to the lowest decoding error on the validation fold. Following cross-validation, we re-trained the decoders on the entire training set using the best smoothing kernel width. For both CV and decoding HD on held-out data, we took the “four-quadrant” arctangent (np.arctan2) of the ratio of the predicted sin(*θ*_*t*_) to the predicted cos(*θ*_*t*_) to obtain the HD estimate 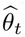. We reported the HD decoding error in each time bin in the test set as the absolute angular difference between *θ*_*t* and 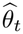_, which lies between 0 and 180 degrees. Mean test errors for all sessions were below chance-level error (90 degrees).

#### Decoding AHV

We trained a nonlinear decoder using support vector regression (SVR; `sklearn.svm.SVR` implementation) with a radial basis function kernel to predict the angular head velocity *ω*_*t*_ of the animal in each time bin from deconvolved calcium activity. We split the data into training and test sets just as we did for HD decoding and again used 4-fold CV to determine the best kernel width for smoothing deconvolved calcium activity and two additional hyperparameters of SVR: the tolerance margin and the box constraint. The tolerance margin sets the width of an *ε*-tube around the regression model, such that residuals that fall within the *ε*-tube are not penalized. We optimized the tolerance margin over {0.01, 0.1, 0.5, 1}. The box constraint controls how much residuals that fall outside the *ε*-tube are penalized; a larger box constraint is less tolerant of fitting errors and similar to weaker regularization. We optimized the box constraint over {0.01, 0.1, 1, 10}. To build the design matrix for SVR, we first smoothed the deconvolved calcium activity on the training fold with a Gaussian kernel, followed by a ZCA whitening transform of the smoothed data. We *z*-scored the AHV time series {*ω*_*t*_}_*t*_ to obtain the training targets. Following cross-validation, we re-trained the SVR model using the best hyperparameters. To decode *ω*_*t*_, we first applied the ZCA transform, computed only from the data the SVR model was trained on, to the activity of ADn neurons in the held-out data set. Given the ZCA-transformed held-out data, the SVR model predicted *z*-scores of the animal’s *ω*_*t*_. To obtain the estimates 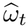, we then transformed the *z*-scores back to *ω*-space using the mean and standard deviation of *ω*_*t*_ of the data the decoder was trained on but not tested on. We assessed the decoding performance using the root mean squared error (RMSE) between *ω*_*t*_ and 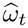.

To establish chance-level decoding performance, we separately trained a decoder on shuffled targets that permuted the *z*-scored {*ω*_*t*_}_*t*_ in the training set, otherwise using the same hyperparameters selected via cross-validation for the non-shuffled data. This demonstrated that our decoder performed above chance in 107 out of 120 sessions.

### Session exclusion criteria

Here, we summarize our criteria for excluding sessions from our analysis. First, sessions with HD or AHV decoding errors that were worse than chance-level performance were excluded from further analysis. Chance-level error for HD decoding was defined to be an absolute angular difference of 90 degrees. Chance-level performance for AHV decoding was determined by training the AHV decoder on shuffled target labels. While all sessions showed better than chance-level HD decoding, AHV decoding performance was at or worse than chance-level in 13 sessions that were excluded.

Second, sessions with outlier behavioral statistics were excluded using a two-step procedure. In the first step, we excluded three sessions for which at least one of the fitted behavioral parameters 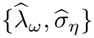 (see Methods section “Fitting parameters of latent dynamics to behavior”) was more than 1.5 standard deviations away from the mean. In the second step, we excluded another two sessions for which either 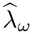 or 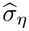 of that session was more than 5 standard deviations from the mean across the remaining sessions; the parameters of all 102 remaining sessions were within 3 standard deviations of this mean. We conducted subsequent analyses, including model comparison, on 102 out of 120 sessions contained in the data set.

### Model network simulations

We simulated the fully connected and constrained networks to generate model predictions that we then compared to data. Using Eqs. 2 and 7–8, we first simulated sequences of unwrapped *θ*_*t*_ and *ω*_*t*_ for 24 s, the length of the test set for either the light period or the dark period in each session. The parameters of the OU process governing the dynamics of *ω*_*t*_ in Eq. 3 were fit to behavioral data (see Methods section “Fitting parameters of latent dynamics to behavior”). We then generated noisy observations 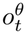 and 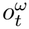 according to 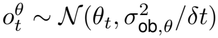 and 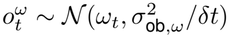 respectively. The noise magnitudes {*σ*_ob,*θ*_, *σ*_ob,*ω*_} of the observation model were determined by both the errors in decoding *θ*_*t*_ and *ω*_*t*_ from ADn activity and the theoretical relationship between inference accuracy and the observation model noise magnitudes (Figures 5B and 5C).

#### Decomposition of decoding error for model fitting

Since noise in experimental recordings, finite sampling of neurons, and the potential mismatch between our decoders and ADn’s readouts may all impact decoding performance, we decomposed the measured decoding errors into (i) ADn’s inference errors reflecting how the animal’s internal estimates deviate from HDs and AHVs measured from behavior, and (ii) the researcher’s measurement errors that arise from imperfect HD and AHV decoding from neural activity and are unrelated to the animal’s cognitive process. We assumed inference errors to be statistically independent of measurement errors; this makes the mean squared decoding error the sum of the mean squared inference and measurement errors. As the fraction that the measurement error contributes to the overall decoding error is *a priori* unknown, we treated this fraction as two separate parameters, one for the HD decoding error and another for the AHV decoding error. We in turn tuned these fractions to best fit the data for either the fully connected or the constrained network, as described further below.

In addition to fitting these fractions, we needed to find the observation noise magnitudes {*σ*_ob,*θ*_, *σ*_ob,*ω*_} that best matched the data. For a given (assumed) pair of fractions, we found these magnitudes by first computing the theoretical inference errors for each model network over a wide range of these noise magnitudes, each spanning four decades [10^−1^, 10^3^], while fixing the model’s latent dynamics parameters to those fitted to animal behavior (see Methods section “Fitting parameters of latent dynamics to behavior”). For each model network, we visualized the theoretical inference errors for HD and AHV as two separate heat maps (Figures 5B and 5C). For a given fractional decomposition of the HD (or AHV) decoding error into inference and measurement errors in the light period, we plotted the iso-error contour indicating the corresponding HD (or AHV) inference error on the appropriate heat map. Thus, for each model network, we have an iso-error contour for HD and an iso-error contour for AHV. We then overlaid one iso-error contour on top of the other and examined where they intersected, if at all. We determined the coordinates of their intersection, (*σ*_ob,*ω*_, *σ*_ob,*θ*_), to the nearest 1*/*8 = 0.125, which provided the observation noise model parameters for light periods. Since visual landmark information is absent in darkness, we set *σ*_ob,*θ*_ = 1000 for dark periods to model the much higher HD observation noise.

To find the decoding error fractions that best explained the data, we tuned them separately for the fully connected and constrained networks to optimize the match between model predictions and neural data (see Methods section “Model comparison”). Tables 1 and 2 show the values of *σ*_ob,*θ*_ and *σ*_ob,*ω*_ for different fractional splits of the decoding errors for both model networks. We started with the following fractional contributions of the measurement error: 5%, 25%, 50%, 75%, and 95%. Combinations of fractions that did not lead to intersecting iso-contours are left without numerical values in the tables. For the fully connected network, the iso-error contours did not intersect when the AHV measurement error accounted for less than 75% of the decoding error. Since many combinations for the fully connected network did not lead to intersecting iso-contours, we additionally considered the cases in which the AHV measurement error accounts for 85% of the decoding error and when the HD measurement error accounts for 10%, 15%, and 20% of the decoding error. Table 2B does not show different fractional splits of the HD decoding error as the AHV inference error of the constrained network is independent of *σ*_ob,*θ*_; the estimated *σ*_ob,*ω*_ is the same across different HD inference errors.

To mirror how we computed the correlations shown in Figures 7E and 7F (that is, the data we wanted to fit), we needed to take into account that these correlations were computed using HD and AHV estimates perturbed by measurement noise. To do so, we first simulated sequences of HD and AHV estimates as follows. Given the parameters of the generative model {*λ*_*ω*_, *σ*_*η*_, *σ*_ob,*θ*_, *σ*_ob,*ω*_}, we optimized the fully connected and constrained networks’ respective prediction and observation weights {*W*_pr_, *W*_ob_}, which we then used to compute sequences of their (unwrapped) HD estimate 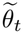 and AHV estimate 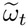. Since the animal’s internal inference process and behavior are continuous, we discretized time using a simulation step size of *δt* = 0.0001 s that is much smaller than the bin size Δ*t* = 1*/*30 = 0.033 s of the data. To match the sampling rate at which the data were acquired, we subsampled 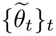 and 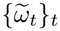 at intervals of Δ*t* = 0.033 s. We then added zero-mean Gaussian noise, whose variance is determined by the (squared) measurement error from decomposing the decoding error, to the subsampled estimates to obtain the measurement-noise-corrupted HD and AHV estimates, 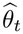 and 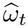, respectively. We used these noise-corrupted model estimates to compute the correlation magnitudes predicted by our models for a particular, assumed pair of fractions of how measurement error contributes to the HD and AHV decoding error we observed.

### Model comparison

#### Assessing the self-consistency of HD and AHV estimates

We assessed the self-consistency of the joint HD and AHV estimates, 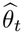 and 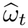, either decoded from neural data or computed from model simulations, using Pearson correlation. For this analysis, we use 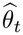 to refer to the unwrapped HD estimate, akin to accumulated head rotations, unless noted otherwise, to avoid periodic boundary effects. For each session, we calculated four quantities. We calculated the correlation *ρ*_HD_ between the HD estimates 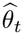 and the time-integrals of the AHV estimates 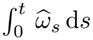 d*s* for light and dark periods separately. We also calculated the correlation *ρ*_AHV_ between the AHV estimate 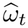 and the time-derivative of the HD estimates 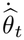 for light and dark periods separately.

To compute *ρ*_HD_ for either the light or dark period in each session, we approximated the time-integral of the AHV estimates in the test set with a Riemann sum: 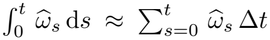. We then aligned 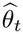 and 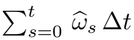 at the start of the test set, which lasted for 24 s (each simulation likewise lasted for 24 s), and computed their Pearson correlation,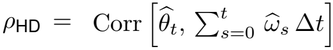. For *ρ*_AHV_, we used central differences to numerically compute 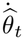 from 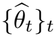 and then computed the Pearson correlation between 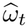 and 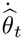 in the test set,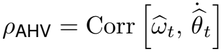.

#### Comparing correlations measured in neural data with correlations observed in model simulations

We first characterized the distributions of *ρ*_HD_ and *ρ*_AHV_ estimated from neural data across light and dark periods in all included sessions. To do so, we transformed each *ρ*_HD_ and *ρ*_AHV_ by the inverse hyperbolic tangent (also known as Fisher’s *z*-transformation) such that the transformed correlations lie on the real line rather than on the bounded interval [−1, 1], eliminating boundary effects. After this transformation, arctanh(*ρ*_HD_) and arctanh(*ρ*_AHV_) (dark vs. light) each approximately followed a bivariate normal distribution, as supported by *χ*^2^ quantile–quantile plots approximately following the unity line (Figure S3). We thus summarized the distribution of arctanh(*ρ*_HD_) and the distribution of arctanh(*ρ*_AHV_) by their means {*µ*_*θ*,data_, *µ*_*ω*,data_} and covariance matrices {Σ_*θ*,data_, Σ_*ω*,data_}.

We repeated the above procedure for the fully connected and constrained networks. For each network architecture, we fit arctanh(*ρ*_HD_) and arctanh(*ρ*_AHV_) estimated from synthetic data to bivariate normal distributions as they also appear approximately normally distributed (Figure S3). Thus, we summarized the transformed correlations for the fully connected network by {*µ*_*θ*,full_, Σ_*θ*,full_, *µ*_*ω*,full_, Σ_*ω*,full_} and those for the constrained network by {*µ*_*θ*,constr_, Σ_*θ*,constr_, *µ*_*ω*,constr_, Σ_*ω*,constr_}.

To determine whether the fully connected or constrained network explained the neural data better, we quantified the similarity between each network architecture’s distributions of transformed correlations and the ADn’s distributions of transformed correlations using the Hellinger distance. For each network architecture, we computed

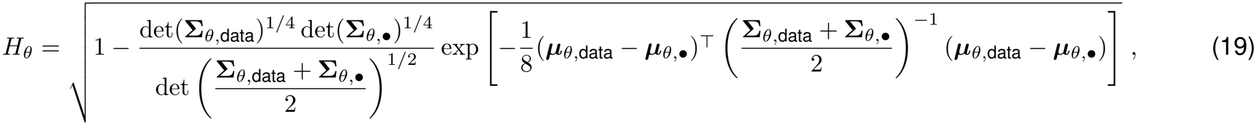

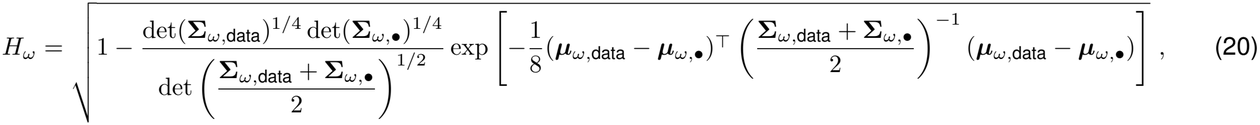

where *•* refers to either the fully connected network (full) or the constrained network (constr). We averaged these two quantities to obtain a composite measure

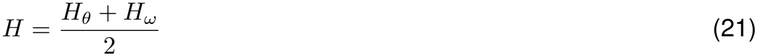

that quantifies how well each network architecture describes the patterns of correlations measured in neural data. We chose the Hellinger distance as the basis of our measure for three reasons. First, it is a metric on probability distributions: It is nonnegative and equals zero only when the distributions are identical, it is symmetric, and it satisfies the triangle inequality. Second, it is invariant when the same invertible transformation, such as Fisher’s *z*-transformation, is applied to both distributions that are being compared. Therefore, we can interpret *H*_*θ*_ and *H*_*ω*_ as distances between distributions of *ρ*_HD_ and of *ρ*_AHV_. Finally, the Hellinger distance admits a closed-form expression for multivariate normal distributions. The Hellinger distance is bounded between 0 and 1. We found *H* = 0.571 for the fully connected network and *H* = 0.429 for the constrained network. The 95% confidence interval of their difference Δ*H* estimated with 10,000 bootstrap samples is [0.093, 0.177].

## Figure generation

Figure 1. We fixed the stationary variance Var [*z*_*t*_] of the latent state at 10 a.u.^2^ for panels **E**–**H.** We generated example trajectories of the latent state in panel **E** by discretizing and simulating Eq. 3 using a step size of *δt* = 0.001 s. We generated 100 values of the time scale *τ*, spaced log-evenly on the interval [10^−1^ s, 10 s], and used the 30th and 70th values as the representative fast and slow time scales, respectively. We calculated the corresponding standard deviation *σ*_*η*_ of the diffusion noise in Eq. 3 using 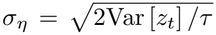. In panel **F**, we took one of the latent trajectories from panel **E** simulated under fast time scale and generated observations according to the discrete-time observation model 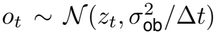, where Δ*t* = 100 *δt* is the time interval between successive observations. We generated observations under either low observation noise magnitude, *σ*_ob_ = 0.1, or high observation noise magnitude, *σ*_ob_ = 1. In panels **G** and **H**, we generated 100 values of observation reliability (inverse variance 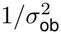), spaced log-evenly on the interval [10^−1^, 10^0.6^]. We computed the continuous-time prediction and observation inference weights in panel **G** using Eq. 9 for five of the 100 log-evenly spaced values of *τ* from above (we chose the 10th, 30th, 50th, 70th, and 90th values). We computed the relative contribution of observations to the estimate using Eq. 10 for the same values of *τ* . To visualize the normalized error in panel **H**, we first found the (unnormalized) MSE in inferring the latent state by computing the product of the continuous-time observation weight *w*_ob_ and the observation-noise intensity 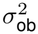 (see Sec. 1.5 in Supplemental Information) for all 100 values of *τ* and 100 values of the observation reliability 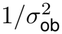. Then, we divided the MSE by the stationary variance Var [*z*_*t*_] to obtain the normalized error.

Figure 2. We analyzed the ideal observer in panels **D**–**G** by varying the correlation *ρ* between *z*_1_ and *z*_2_, their relative time scale *τ*_2_*/τ*_1_, and the relative observation noise strength *σ*_ob,2_*/σ*_ob,1_. Meanwhile, we held the product of the latent time scales *τ*_1_*τ*_2_ fixed at 0.1 s^2^ and the product of the observation noise magnitudes *σ*_ob,1_*σ*_ob,2_ fixed at 5 a.u.^2^. We also fixed the sum of the marginal (stationary) variances: Var[*z*_1,*t*_] + Var[*z*_2,*t*_] = 20. In panel **D**, we visualized representative iso-density contours of the stationary latent state distributions for *ρ* ∈ {0.1, 0.5, 0.9} and for *τ*_2_*/τ*_1_ *∈ {*10^−1.6^, 10^−0.4^, 1, 10^0.4^, 10^1.6^}.

In panels **E**–**G**, we used 101 values of *ρ*, spaced evenly between 0.001 and 0.999; 101 values of *τ*_2_*/τ*_1_, spaced log-evenly between 0.01 and 100; and 101 values of *σ*_ob,2_*/σ*_ob,1_, spaced log-evenly between 0.1 and 10. We obtained the parameters of the generative model, {*F, Q, R*} using Eqs. 4 and 6, where we used the following to find the appropriate *α* given *ρ*:

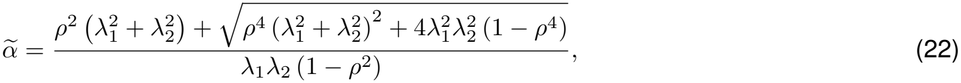

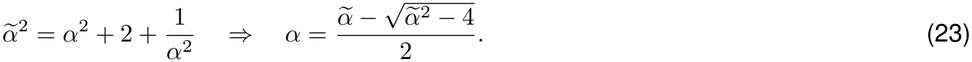

Then, we calculated the standard deviation *σ*_*η*_ of the diffusion noise from {*α, τ*_1_, *τ*_2_, Var[*z*_1,*t*_] + Var[*z*_2,*t*_]} (see Sec. 3 in Supplemental Information for full details). In panel **E**, we solved for the Kalman-Bucy filter solution (see Methods section “Steady-state inference dynamics”) and computed the relative contribution of observations *o*_1_ to estimate 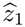 by taking 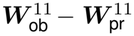. We computed the relative contribution of *o*_2_ to 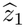 in panel **F** by taking 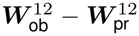. We showed five representative values of relative observation noise strength *σ*_ob,2_*/σ*_ob,1_ *∈ {*10^−0.8^, 10^−0.4^, 1, 10^0.4^, 10^0.8^} in the second column. To compute the normalized error in panel **G**, we computed the (unnormalized) MSE in inferring *z*_1_ (or *z*_2_) by solving Eq. 12 for *P* and taking the diagonal element *P*_11_ (or *P*_22_); we then divided the MSE by the marginal variance Var[*z*_1_] (or Var[*z*_2_]).

Figure 3. In panels **B**–**D**, we computed the weights and normalized error for the fully connected network (ideal observer) as in Figure 2. We optimized the weights of the constrained network via gradient descent and calculated its (unnormalized) MSE as described in Methods section “Optimization of constrained network weight matrices”. We again divided the MSE by Var[*z*_1_] (or Var[*z*_2_]) to obtain the normalized error in inferring *z*_1_ (or *z*_2_) for the constrained network. We used the same parameters values for {*ρ, τ*_2_*/τ*_1_, *σ*_ob,2_*/σ*_ob,1_, *τ*_1_*τ*_2_, *σ*_ob,1_*σ*_ob,2_, Var[*z*_1,*t*_] + Var[*z*_2,*t*_]} as in Figures 2E–2G, with two exceptions. In the third column where we varied the relative time scale *τ*_2_*/τ*_1_, we set *σ*_ob,1_*σ*_ob,2_ = 1 a.u.^2^. For the constrained network, we varied *τ*_2_*/τ*_1_ across 25 log-evenly spaced values on the interval [0.01, 100]. (For the fully connected network, we still used 101 values.) We computed the relative contribution of observation *o*_2_ to estimate 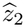 in panel **C** by 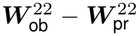. We computed the fraction that 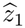 contributes to the prediction of *z*_1_ in panel **D** by 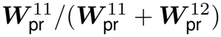.

Figure 4. We visualized the latent states dynamics underlying either leaky or perfect integration in panel **C** by discretizing and simulating Eq. 2 using a step size of *δt* = 0.01 s. We constructed an arbitrary 2-by-2 lower-triangular matrix whose nonzero elements are drawn uniformly from the interval [0, 1). We used this triangular matrix as the (discrete-time) state-transition matrix *I* + *F δt* for leaky integration. For perfect integration, we replaced the (2, 2)-element of the triangular matrix with 1, such that *z*_2_ accumulates all the fluctuations in *z*_1_ with no memory decay. For both leaky and perfect integration, we used the same process-noise intensity matrix *Q*, which we constructed from *Q*^1*/*2^ whose elements are drawn uniformly from [0, 1). For each simulation, we initialized the latent state at the origin and ran the simulation for 10,000 steps (100 s).

In panels **D**–**E**, we showed the inference performance over time during path integration for networks with different inference weights. The parameters {*F, Q*} governing the dynamics of the position *x*_*t*_ and velocity *v*_*t*_ latent states are given by Eqs. 7 and 8, with *λ*_*v*_ = 0.153 s^-1^ and *σ*_*η*_ = 43.3 cm *·* s^-3/2^. We again initialized the latent states at the origin and ran Eq. 2 forward for 10,000 steps (100s) in steps of *δt* = 0.01 s. We repeated the simulation for 1,000 synthetic trials. On each trial, we estimated the latent states at each moment in time using three separate networks. First, we used the fully connected network, which implements the Bayes-optimal Kalman filter in discrete time (see Sec. 2.1 in Supplemental Information for full details). Second, we used a network whose weights are not optimally tuned but satisfy Eq. 13 such that the inference error remains bounded. For the (discrete-time) prediction weight *W*_d,pr_, we constructed an arbitrary (Schur-)stable matrix by generating a diagonal matrix whose diagonal elements are sampled uniformly from [0, 1) and conjugating this diagonal matrix with an orthogonal matrix we obtained by QR factorization; we then obtained the (discrete-time) observation weight *W*_d,ob_ by *W*_d,ob_ = *I −W*_d,pr_(*I* +*F δt*)^−1^. Finally, we used a network whose weights fail to satisfy Eq. 13. We used the same prediction weight *W*_d,pr_ from the preceding network but we corrupted the observation weight *W*_d,ob_ element-wise by zero-mean, unit-variance Gaussian noise. We visualized the estimates 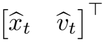 of each network on an example trial and each network’s RMSE (average taken over 1,000 trials) during the first 10 s of the simulations in panels **D** and **E**, respectively.

Figure 5. We used the same latent dynamics parameters {*F, Q*} as in Figures 4D and 4E. Here, we quantified the inference performance using the unnormalized RMSE because the observer’s error in the absence of any observation grows unbounded with time, as shown in Figure 4C. For each heat map in panels **B**–**F**, we evaluated the relevant quantity across a 65×65 grid of position and velocity observation noise magnitudes {*σ*_ob,*x*_, *σ*_ob,*v*_}, with each log-evenly spaced on the interval [0.1, 1000]. We computed the weights and RMSEs for the fully connected network (full) as described in Methods section “Bayesian filtering”. We computed the weights and RMSEs for the constrained network (constr) as described in Methods section “Optimization of constrained network weight matrices” using Eqs. 14 and 15. Percent changes were relative to the fully connected network, calculated according to (constr−full)*/*full×100%. In panels **D** and **E**, we quantified each network’s relative reliance on observations over predictions by 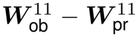 and 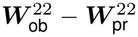, respectively. In panel **F**, we quantified the relative reliance of the position estimate 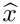 on velocity observations *o*^*v*^ by the observation weight 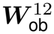 conveying *o*^*v*^ to 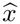 alone. Unlike in prey-tracking, the latent states in path integration, *x* and *v*, have different units; hence, the (continuous-time) prediction weight 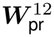 cannot be readily interpreted as a forgetting rate. Nonetheless, since 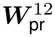and 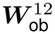 in path integration sum to 1 (by Eq. 13) and 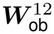 is non-negative, 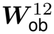 alone reflects the contribution of *o*^*v*^ to 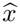 relative to velocity predictions.

Figure 6. We decoded HD and AHV from ADn population activity as described in “Decoding HD” and “Decoding AHV” in Methods section “Analysis of ADn population activity”. We visualized the moment-by-moment estimates of HD and AHV in an example session in panels **B**–**C** and the mean decoding errors across sessions in panel **D**.

Figure 7. In addition to the decoded HD and AHV estimates, we visualized the time-integral of the AHV estimates and the time-derivatives of the HD estimates, which we computed as described in Methods section “Assessing the self-consistency of HD and AHV estimates”, in panels **A**–**B.** We visualized histograms of the correlations *ρ*_HD_ and *ρ*_AHV_, which we computed also as described in “Assessing the self-consistency of HD and AHV estimates”, in panels **C** and **D**, respectively. In panels **E**–**F**, we visualized Fisher *z*-transformed correlations computed either from neural data or from model simulations as described in Methods section “Model network simulations”. We inferred the parameters of the latent dynamics in the model simulations as described in Methods section “Fitting parameters of latent dynamics to behavior”. In panel **G**, we quantified the distance between the distribution of Fisher *z*-transformed correlations measured in neural data and the distribution of Fisher *z*-transformed correlations observed in model simulations as described in Methods section “Comparing correlations measured in neural data with correlations observed in model simulations”.

