## Supplemental Information for "A theory of dynamic inference under biological constraint explains neural error patterns during spatial navigation"

**5 Supplemental Figures** **18**

### Supplemental Information

In this supplement, we provide the discrete-time and continuous-time formulations of our generative model. Furthermore, we describe how we compute the gradients and Hessian for use by the gradient-based optimization (gradient descent and Newton's method) for optimizing the network weights of the constrained network under both formulations, as described in Methods. In the discrete-time formulation, we denote the temporal step size with $\delta t$ and assume $\delta t$ to be small such that we can drop terms that are $\mathcal{O}(\delta t^2)$ or higher. We label parameters in the discrete-time formulation with the subscript $\mathrm{d}$, and we use the same symbol to refer to their continuous-time analogs but without the subscript. Analogous results for the discrete-time and continuous-time formulations are presented side by side. Unless otherwise noted, scalar quantities are written in regular font, vectors in boldface lowercase, and matrices in boldface uppercase. We refer to the scalar (or vector) latent state at time $t$ by $z_t$ (or $\boldsymbol{z}_t$); we use the hat notation to denote an observer's estimate $\widehat{z}_t$ of the ground-truth latent state $z_t$.

The supplement is organized as follows. We first present the one-dimensional case of our generative model and the Bayesian filtering solution given by the discrete-time Kalman filter and continuous-time Kalman-Bucy filter. In particular, we provide closed-form expressions for the Kalman(-Bucy) filter's prediction and observation weights as well as the steady-state inference error. We then present our generative model for arbitrary dimensions and the corresponding Kalman(-Bucy) filter. Next, we introduce our framework for imposing constraints on interactions between latent state estimates and describe how we compute the gradients and Hessians for optimizing dynamic inference under those constraints. We show that under certain conditions (which are relevant to spatial navigation), it suffices for the prediction and observation weights to satisfy additional constraints, which further simplifies the gradients required to perform gradient descent. Finally, we provide details of how we parameterize the generative models specific to prey-tracking and to spatial navigation.

### 1 Optimal dynamic inference in one dimension

We begin by deriving analytic expressions for a Bayesian ideal observer inferring a one-dimensional scalar time-varying latent state to gain intuition. The weights of the associated inference algorithm are shown in Figure 1G in the main text.

#### 1.1 Generative model

We assume a linear-Gaussian state-space model in which state transitions are linear and noise terms are additive and Gaussian. In the discrete-time formulation, the latent state follows an AR(1) process; in the continuous-time formulation, the latent state evolves according to an Ornstein-Uhlenbeck (OU) process

$$z_t = \lambda_{\mathrm{d}} z_{t-\delta t} + \eta_t, \qquad\qquad \mathrm{d}z_t = -\lambda z_t \, \mathrm{d}t + \sigma_\eta \, \mathrm{d}B_t. \tag{S1}$$

We assume the latent process to have zero mean. The discrete-time process noise $\eta_t$ is normally distributed according to $\eta_t \sim \mathcal{N}(0, \sigma_\eta^2 \, \delta t)$. In the corresponding continuous-time formulation, $B_t$ is Brownian motion, or the Wiener process, with $B_{t+\delta t} - B_t \sim \mathcal{N}(0, \delta t)$. To translate the continuous-time formulation into its discrete-time counterpart, we multiply the OU process in (S1) by $e^{\lambda t}$ and integrate the result from $t - \delta t$ to $t$:

$$\begin{aligned}
e^{\lambda t} \, \mathrm{d}z_t + \lambda z_t \, e^{\lambda t} \, \mathrm{d}t &= \sigma_\eta \, e^{\lambda t} \, \mathrm{d}B_t \\
\mathrm{d}\left(e^{\lambda t} \, z_t\right) &= \sigma_\eta \, e^{\lambda t} \, \mathrm{d}B_t \\
e^{\lambda t} \, z_t - e^{\lambda (t-\delta t)} \, z_{t-\delta t} &= \sigma_\eta \int_{t-\delta t}^{t} e^{\lambda t'} \, \mathrm{d}B_{t'} \\
z_t &= e^{-\lambda \, \delta t} \, z_{t-\delta t} + \underbrace{\sigma_\eta \int_{t-\delta t}^{t} e^{-\lambda (t-t')} \, \mathrm{d}B_{t'}}_{= \, \eta_t}.
\end{aligned} \tag{S2}$$

Since $B_t$ has zero mean, $\eta_t$ also has zero mean and its variance is

$$\mathrm{Var}\left[\eta_t\right] = \sigma_\eta^2 \int_{t-\delta t}^{t} e^{-2\lambda (t-t')} \, \mathrm{d}t' = \sigma_\eta^2 \int_{0}^{\delta t} e^{-2\lambda u} \, \mathrm{d}u = \frac{\sigma_\eta^2}{2\lambda} \left(1 - e^{-2\lambda \, \delta t}\right) \approx \frac{\sigma_\eta^2}{\cancel{2\lambda}} \left(\bcancel{1} - \left(\bcancel{1} - \cancel{2\lambda} \, \delta t\right)\right) = \sigma_\eta^2 \, \delta t, \tag{S3}$$

where we replaced $e^{-2\lambda \, \delta t}$ with its first-order Taylor expansion $e^{-2\lambda \, \delta t} \approx 1 - 2\lambda \, \delta t$, given our assumption that $\delta t$ is small. We similarly approximated $e^{-\lambda \, \delta t}$ in (S2) by its first-order Taylor expansion to obtain the conversion,

$$e^{-\lambda \, \delta t} \approx 1 - \lambda \, \delta t = \lambda_{\mathrm{d}}, \tag{S4}$$

to move between the discrete-time and continuous-time latent processes. At each moment in time, the observer makes a noisy observation of the latent state, which is corrupted by zero-mean additive Gaussian noise $\varepsilon_t$,

$$o_t = z_t + \varepsilon_t. \tag{S5}$$

In discrete time, the variance of the observation noise $\varepsilon_t \sim \mathcal{N}(0, \sigma_{\text{ob}}^2/\delta t)$ scales inversely with $\delta t$ since observations become more precise with longer windows of observation. To define the corresponding continuous-time formulation, we define the accumulated observation process $Y_t$ as

$$\mathrm{d}Y_t = z_t\,\mathrm{d}t + \sigma_{\text{ob}}\,\mathrm{d}V_t, \tag{S6}$$

where $V_t$ is another Wiener process that is independent of $B_t$, and where we recover the previous $o_t$ through $o_t \equiv (Y_t - Y_{t-\delta t})/\delta t = z_t + \varepsilon_t$ to leading order in $\delta t$.

#### 1.2 Bayesian filtering

Our aim is to keep track of the best estimate of $z_t$ given all observations made so far. At time $t$, this best estimate (in the least squared error sense) is given by the mean of the posterior $p(z_t|o_{0:t})$, where $o_{0:t}$ denotes all past observations up to time $t$ in discrete time, and corresponds to the observation path $\{Y_s\}_{s\leq t}$ in continuous time. For our generative model, this posterior can be updated incrementally with every new observation via the Kalman and Kalman-Bucy filter for discrete and continuous time, respectively [1, 2]. We first consider the discrete-time Kalman filter, and then take $\delta t \to 0$ to obtain the continuous-time Kalman-Bucy filter.

Suppose the Kalman filter's posterior at time $t - \delta t$, $p\left(z_{t-\delta t}|o_{0:t-\delta t}\right) = \mathcal{N}\left(z_{t-\delta t}|\widehat{z}_{t-\delta t}, p_{t-\delta t|t-\delta t}\right)$, is normal with mean $\widehat{z}_{t-\delta t}$ and variance $p_{t-\delta t|t-\delta t}$. Then, the predicted distribution for time $t$ before receiving observation $o_t$ is computed by

$$p\left(z_t|o_{0:t-\delta t}\right) = \int p\left(z_t|z_{t-\delta t}\right) p\left(z_{t-\delta t}|o_{0:t-\delta t}\right) \mathrm{d}z_{t-\delta t} = \mathcal{N}\left(z_t|\widehat{z}_{t|t-\delta t}, p_{t|t-\delta t}\right), \tag{S7}$$

with mean $\widehat{z}_{t|t-\delta t} = \lambda_{\mathrm{d}}\widehat{z}_{t-\delta t}$, and its associated uncertainty is the predicted (or *a priori*) variance

$$p_{t|t-\delta t} = \lambda_{\mathrm{d}}^2\, p_{t-\delta t|t-\delta t} + \sigma_\eta^2\, \delta t, \tag{S8}$$

which grows from $p_{t-\delta t|t-\delta t}$. Here, we have used the transition model $p\left(z_t|z_{t-\delta t}\right) = \mathcal{N}\left(z_t|\lambda_{\mathrm{d}} z_{t-\delta t}, \sigma_\eta^2\, \delta t\right)$ that follows from the above discrete-time latent state dynamics model in (S1). Once $o_t$ is observed, the updated posterior is computed by

$$p\left(z_t|o_{0:t}\right) \propto p\left(o_t|z_t\right) p\left(z_t|o_{0:t-\delta t}\right) \propto \mathcal{N}\left(z_t|\widehat{z}_t, p_{t|t}\right), \tag{S9}$$

where $p\left(o_t|z_t\right) = \mathcal{N}\left(o_t|z_t, \sigma_{\text{ob}}^2/\delta t\right)$, in line with the above discrete-time observation model. The update for the mean estimate corresponds to a cue combination between the predicted estimate $\widehat{z}_{t|t-\delta t}$ and the observation $o_t$, resulting in

$$\widehat{z}_t = (1 - w_{\mathrm{d,ob}})\widehat{z}_{t|t-\delta t} + w_{\mathrm{d,ob}} o_t, \quad \text{with} \quad w_{\mathrm{d,ob}} = \frac{p_{t|t-\delta t}}{p_{t|t-\delta t} + \sigma_{\text{ob}}^2/\delta t}, \tag{S10}$$

where the discrete-time observation weight $w_{\mathrm{d,ob}}$, or the “Kalman gain”, is the precision (inverse variance) of $o_t$ relative to the summed precisions of $o_t$ and $\widehat{z}_{t|t-\delta t}$. The posterior variance at $t$ decreases from the predicted variance $p_{t|t-\delta t}$ and is obtained by taking the inverse of the sum of the precision of $\widehat{z}_{t|t-\delta t}$ and the precision of $o_t$:

$$p_{t|t} = \frac{1}{\dfrac{1}{p_{t|t-\delta t}} + \dfrac{\delta t}{\sigma_{\text{ob}}^2}} = \frac{p_{t|t-\delta t}\, \sigma_{\text{ob}}^2/\delta t}{p_{t|t-\delta t} + \sigma_{\text{ob}}^2/\delta t} = w_{\mathrm{d,ob}}\, \frac{\sigma_{\text{ob}}^2}{\delta t} = (1 - w_{\mathrm{d,ob}})\, p_{t|t-\delta t} = (1 - w_{\mathrm{d,ob}}) \left(\lambda_{\mathrm{d}}^2\, p_{t-\delta t|t-\delta t} + \sigma_\eta^2\, \delta t\right), \tag{S11}$$

where (S8) is substituted in the last equality. Here, (S11) relates the posterior variance from $t - \delta t$ to the posterior variance at $t$.

#### 1.3 Steady-state inference dynamics

In general, the posterior variance changes with each additional time step, implying that the Kalman gain is time-varying. However, the posterior variance and the Kalman gain do not depend on the observations or the estimates; they can be computed offline from only the parameters of our generative model $\{\lambda_{\mathrm{d}}, \sigma_\eta, \sigma_{\text{ob}}\}$. Since these parameters are constant in time, the posterior variance will reach some steady state after some time. This implies that, at steady state, the posterior mean $\widehat{z}_t$ at time $t$, which we will refer to simply as the “estimate”, can be computed as a weighted sum of the previous estimate $\widehat{z}_{t-\delta t}$ and the incoming observation $o_t$ with fixed weights. In the corresponding continuous-time formulation, the increment $\mathrm{d}\widehat{z}_t$ in the estimate is a weighted sum of the current estimate and observation:

$$\widehat{z}_t = w_{\mathrm{d,pr}}\, \widehat{z}_{t-\delta t} + w_{\mathrm{d,ob}}\, o_t, \qquad\qquad \mathrm{d}\widehat{z}_t = w_{\mathrm{pr}}\, \widehat{z}_t\, \mathrm{d}t + w_{\mathrm{ob}}\, \mathrm{d}Y_t, \tag{S12}$$

where the discrete-time prediction weight is given by

$$w_{\mathrm{d,pr}} = (1 - w_{\mathrm{d,ob}})\lambda_{\mathrm{d}}, \tag{S13}$$

and the mapping between discrete- and continuous-time prediction and observation weights is given by

$$w_{\mathrm{d,pr}} = 1 + w_{\mathrm{pr}}\,\delta t, \qquad\qquad w_{\mathrm{d,ob}} = w_{\mathrm{ob}}\,\delta t. \tag{S14}$$

For our generative model, the dynamics in (S12) are sufficient to implement the Kalman and Kalman-Bucy filter to perform Bayes-optimal steady-state inference in discrete and continuous time, respectively.

#### 1.4 Continuous-time prediction and observation weights

Assuming that the system has reached steady state, we analyze how the continuous-time prediction and observation weights are determined by the parameters of the generative model $\{\lambda, \sigma_\eta, \sigma_{\text{ob}}\}$. At steady state, the discrete-time posterior variance will become time-independent,

$$p = p_{t|t} = p_{t-\delta t|t-\delta t}. \tag{S15}$$

Then, (S11) and (S14) together give

$$\begin{gather}
w_{\mathrm{ob}}\,\cancel{\delta t}\,\frac{\sigma_{\text{ob}}^2}{\cancel{\delta t}} = (1 - w_{\mathrm{ob}}\,\delta t)\left(\lambda_{\mathrm{d}}^2\, w_{\mathrm{ob}}\,\cancel{\delta t}\,\frac{\sigma_{\text{ob}}^2}{\cancel{\delta t}} + \sigma_\eta^2\,\delta t\right) \notag \\
w_{\mathrm{ob}}^2\left(\lambda_{\mathrm{d}}^2\,\sigma_{\text{ob}}^2\,\delta t\right) + w_{\mathrm{ob}}\left(\sigma_{\text{ob}}^2 + \sigma_\eta^2\,\delta t^2 - \lambda_{\mathrm{d}}^2\sigma_{\text{ob}}^2\right) - \sigma_\eta^2\,\delta t = 0. \tag{S16}
\end{gather}$$

The solution to the above quadratic equation yields

$$w_{\mathrm{ob}} = \frac{-\left(\sigma_{\text{ob}}^2 + \sigma_\eta^2\,\delta t^2 - \lambda_{\mathrm{d}}^2\sigma_{\text{ob}}^2\right) + \sqrt{\left(\sigma_{\text{ob}}^2 + \sigma_\eta^2\,\delta t^2 - \lambda_{\mathrm{d}}^2\sigma_{\text{ob}}^2\right)^2 + 4\lambda_{\mathrm{d}}^2\sigma_\eta^2\sigma_{\text{ob}}^2\,\delta t^2}}{2\lambda_{\mathrm{d}}^2\sigma_{\text{ob}}^2\,\delta t}. \tag{S17}$$

Substituting (S4) into (S16) and grouping terms based on whether they are $\mathcal{O}(\delta t)$ or $\mathcal{O}(\delta t^2)$, we have that

$$\begin{gather}
w_{\mathrm{ob}}^2\left[\left(1 - 2\lambda\,\delta t + \lambda^2\,\delta t^2\right)\sigma_{\text{ob}}^2\,\delta t\right] + w_{\mathrm{ob}}\left[\sigma_{\text{ob}}^2 + \sigma_\eta^2\,\delta t^2 - \left(1 - 2\lambda\,\delta t + \lambda^2\,\delta t^2\right)\sigma_{\text{ob}}^2\right] - \sigma_\eta^2\,\delta t = 0 \notag \\
\left(w_{\mathrm{ob}}^2\sigma_{\text{ob}}^2 + w_{\mathrm{ob}}\left(2\lambda\sigma_{\text{ob}}^2\right) - \sigma_\eta^2\right)\delta t + \mathcal{O}\left(\delta t^2\right) = 0. \tag{S18}
\end{gather}$$

Using $\mathcal{O}(\delta t^2) \to 0$ and solving for $w_{\mathrm{ob}}$, we have that

$$w_{\mathrm{ob}} = \frac{-\lambda\sigma_{\text{ob}}^2 + \sigma_{\text{ob}}\sqrt{\lambda^2\sigma_{\text{ob}}^2 + \sigma_\eta^2}}{\sigma_{\text{ob}}^2} = -\lambda + \sqrt{\lambda^2 + \frac{\sigma_\eta^2}{\sigma_{\text{ob}}^2}}. \tag{S19}$$

Thus, we arrive at the analytic expression for the continuous-time observation weight, which is also the Kalman-Bucy gain. Using (S13) and (S14), we find that the continuous-time prediction weight is given by

$$w_{\mathrm{pr}} = -\sqrt{\lambda^2 + \frac{\sigma_\eta^2}{\sigma_{\text{ob}}^2}}. \tag{S20}$$

#### 1.5 Steady-state inference error

We quantify the inference error using the mean squared error (MSE) between the latent $z_t$ and the estimate $\widehat{z}_t$, which is a weighted sum of all past and current observations $o_{0:t}$ (in continuous time captured by the observation path $\{Y_s\}_{s \leq t}$). This is given by the error variance, which for the Kalman-Bucy filter is the posterior variance $p_t$:

$$p_t = \mathrm{Var}\left[z_t \middle| \{Y_s\}_{s \leq t}\right] = \left\langle \left(z_t - \left\langle z_t \middle| \{Y_s\}_{s \leq t}\right\rangle\right)^2 \middle| \{Y_s\}_{s \leq t}\right\rangle = \left\langle \left(z_t - \widehat{z}_t(\{Y_s\}_{s \leq t})\right)^2 \middle| \{Y_s\}_{s \leq t}\right\rangle. \tag{S21}$$

Using (S10) and (S14), we can relate $p_t$ to the continuous-time observation weight $w_{\mathrm{ob}}$ (Kalman-Bucy gain),

$$w_{\mathrm{d,ob}} = \frac{p_{t|t-\delta t}}{p_{t|t-\delta t} + \sigma_{\text{ob}}^2/\delta t} \quad \Rightarrow \quad w_{\mathrm{ob}} = \frac{w_{\mathrm{d,ob}}}{\delta t} = \frac{p_{t|t-\delta t}}{p_{t|t-\delta t}\delta t + \sigma_{\text{ob}}^2} \overset{\delta t \to 0}{=} \frac{p_t}{\sigma_{\text{ob}}^2}. \tag{S22}$$

We note that $w_{\mathrm{d,ob}}$ is $\mathcal{O}(\delta t)$ whereas $w_{\mathrm{ob}}$ is $\mathcal{O}(1)$ and that in continuous time there is no distinction between the predicted and posterior covariances. We use (S22) and (S19) to arrive at the steady-state inference error

$$p = \sigma_{\text{ob}}^2\left(-\lambda + \sqrt{\lambda^2 + \frac{\sigma_\eta^2}{\sigma_{\text{ob}}^2}}\right). \tag{S23}$$

### 2 Dynamic inference in higher dimensions

We now generalize our setup to higher dimensions. The discrete-time and continuous-time dynamics of the latent state $\boldsymbol{z}_t$ are now the multi-dimensional AR(1) and OU processes, respectively,

$$\boldsymbol{z}_t = \boldsymbol{F}_{\mathrm{d}} \boldsymbol{z}_{t-\delta t} + \boldsymbol{\eta}_t, \qquad\qquad \mathrm{d}\boldsymbol{z}_t = \boldsymbol{F} \boldsymbol{z}_t \, \mathrm{d}t + \boldsymbol{Q}^{1/2} \, \mathrm{d}\boldsymbol{B}_t, \tag{S24}$$

where $\boldsymbol{\eta}_t$ is distributed according to a multivariate Gaussian distribution $\boldsymbol{\eta}_t \sim \mathcal{N}(0, \boldsymbol{Q}_{\mathrm{d}})$ with covariance $\boldsymbol{Q}_{\mathrm{d}}$ while $\boldsymbol{B}_t$ is a multi-dimensional Wiener process and $\boldsymbol{Q} = \boldsymbol{Q}^{1/2} \left(\boldsymbol{Q}^{1/2}\right)^\top$. The observations are again Gaussian noise-corrupted versions of the latent state,

$$\boldsymbol{o}_t = \boldsymbol{z}_t + \boldsymbol{\varepsilon}_t, \qquad\qquad \mathrm{d}\boldsymbol{Y}_t = \boldsymbol{z}_t \, \mathrm{d}t + \boldsymbol{R}^{1/2} \, \mathrm{d}\boldsymbol{V}_t, \tag{S25}$$

where $\boldsymbol{\varepsilon}_t \sim \mathcal{N}(0, \boldsymbol{R}_{\mathrm{d}})$ for discrete time and $\boldsymbol{V}_t$ is a standard multivariate Wiener process for continuous time. We can move between discrete-time and continuous-time formulations using the following conversions

$$\boldsymbol{F}_{\mathrm{d}} = \boldsymbol{I} + \boldsymbol{F} \, \delta t, \qquad\qquad \boldsymbol{Q}_{\mathrm{d}} = \boldsymbol{Q} \, \delta t, \qquad\qquad \boldsymbol{R}_{\mathrm{d}} = \boldsymbol{R}/\delta t. \tag{S26}$$

In higher dimensions, the MSE between the latent $\boldsymbol{z}_t$ and its estimate $\widehat{\boldsymbol{z}}_t$ is given by the trace of the error covariance

$$\text{MSE} = \mathrm{tr}(\boldsymbol{P}_t) = \mathrm{tr}\Big[\big\langle (\boldsymbol{z}_t - \widehat{\boldsymbol{z}}_t)(\boldsymbol{z}_t - \widehat{\boldsymbol{z}}_t)^\top \big\rangle\Big]. \tag{S27}$$

Here, the error along each dimension is weighted equally. If we wanted to assign more weight to particular dimensions, we could multiply $\boldsymbol{P}_t$ by a diagonal matrix containing the weights on the errors before taking the trace.

#### 2.1 Bayes-optimal inference: Kalman-Bucy filter

We first derive the Kalman-Bucy filter, which establishes the Bayes-optimal benchmark. The Kalman-Bucy filter is implemented by the fully connected network, which we visualize in Figure 2 and to which we compare the constrained network. As in the one-dimensional case, the error covariance for the Kalman-Bucy filter is the posterior covariance

$$\begin{aligned}
\boldsymbol{P}_t &= \mathrm{Cov}\left[\boldsymbol{z}_t \Big| \{\boldsymbol{Y}_s\}_{s \leq t}\right] \\
&= \left\langle \left(\boldsymbol{z}_t - \left\langle \boldsymbol{z}_t \Big| \{\boldsymbol{Y}_s\}_{s \leq t} \right\rangle\right) \left(\boldsymbol{z}_t - \left\langle \boldsymbol{z}_t \Big| \{\boldsymbol{Y}_s\}_{s \leq t} \right\rangle\right)^\top \bigg| \{\boldsymbol{Y}_s\}_{s \leq t} \right\rangle \\
&= \left\langle \left(\boldsymbol{z}_t - \widehat{\boldsymbol{z}}_t(\{\boldsymbol{Y}_s\}_{s \leq t})\right) \left(\boldsymbol{z}_t - \widehat{\boldsymbol{z}}_t(\{\boldsymbol{Y}_s\}_{s \leq t})\right)^\top \bigg| \{\boldsymbol{Y}_s\}_{s \leq t} \right\rangle.
\end{aligned} \tag{S28}$$

We find the posterior covariance again by first considering the discrete-time system and then taking $\delta t \to 0$. Given the discrete-time posterior mean and covariance $(\widehat{\boldsymbol{z}}_{t-\delta t}, \boldsymbol{P}_{t-\delta t|t-\delta t})$ at time $t - \delta t$, the predicted covariance for $t$ is

$$\boldsymbol{P}_{t|t-\delta t} = \boldsymbol{F}_{\mathrm{d}} \boldsymbol{P}_{t-\delta t|t-\delta t} \boldsymbol{F}_{\mathrm{d}}^\top + \boldsymbol{Q}_{\mathrm{d}}. \tag{S29}$$

The posterior mean at $t$ is given by the multi-dimensional cue combination between the predicted estimate $\widehat{\boldsymbol{z}}_{t|t-\delta t} = \boldsymbol{F}_{\mathrm{d}} \widehat{\boldsymbol{z}}_{t-\delta t}$ and the observation $\boldsymbol{o}_t$:

$$\widehat{\boldsymbol{z}}_t = (\boldsymbol{I} - \boldsymbol{K}_{\mathrm{d}}) \boldsymbol{F}_{\mathrm{d}} \widehat{\boldsymbol{z}}_{t-\delta t} + \boldsymbol{K}_{\mathrm{d}} \boldsymbol{o}_t, \quad \text{with} \quad \boldsymbol{K}_{\mathrm{d}} = \boldsymbol{P}_{t|t-\delta t} (\boldsymbol{P}_{t|t-\delta t} + \boldsymbol{R}_{\mathrm{d}})^{-1}. \tag{S30}$$

Here, $\boldsymbol{K}_{\mathrm{d}}$ is the discrete-time Kalman gain matrix (cf. (S10)). In general, $\boldsymbol{K}_{\mathrm{d}}$ is time-varying; only at steady state is it constant. We omitted the subscript $t$ since we are primarily concerned with its steady-state value. Similar to (S14), $\boldsymbol{K}_{\mathrm{d}}$ is related to its continuous-time counterpart, the Kalman-Bucy gain matrix $\boldsymbol{K}$, by $\delta t$: $\boldsymbol{K}_{\mathrm{d}} = \boldsymbol{K} \, \delta t$. The posterior covariance at $t$ is given by

$$\boldsymbol{P}_{t|t} = (\boldsymbol{I} - \boldsymbol{K}_{\mathrm{d}}) \boldsymbol{P}_{t|t-\delta t} (\boldsymbol{I} - \boldsymbol{K}_{\mathrm{d}})^\top + \boldsymbol{K}_{\mathrm{d}} \boldsymbol{R}_{\mathrm{d}} \boldsymbol{K}_{\mathrm{d}}^\top \tag{S31}$$

$$= (\boldsymbol{I} - \boldsymbol{K}_{\mathrm{d}}) \boldsymbol{P}_{t|t-\delta t} = \boldsymbol{K}_{\mathrm{d}} \boldsymbol{R}_{\mathrm{d}}. \tag{S32}$$

We now substitute (S29) into (S31) and then use (S26) to express $\boldsymbol{P}_{t|t}$ in terms of $\boldsymbol{P}_{t-\delta t|t-\delta t}$ and the continuous-time parameters $\{\boldsymbol{F}, \boldsymbol{Q}, \boldsymbol{R}, \boldsymbol{K}\}$:

$$\boldsymbol{P}_{t|t} = (\boldsymbol{I} - \boldsymbol{K}_{\mathrm{d}}) \boldsymbol{F}_{\mathrm{d}} \boldsymbol{P}_{t-\delta t|t-\delta t} \boldsymbol{F}_{\mathrm{d}}^\top (\boldsymbol{I} - \boldsymbol{K}_{\mathrm{d}})^\top + (\boldsymbol{I} - \boldsymbol{K}_{\mathrm{d}}) \boldsymbol{Q}_{\mathrm{d}} (\boldsymbol{I} - \boldsymbol{K}_{\mathrm{d}})^\top + \boldsymbol{K}_{\mathrm{d}} \boldsymbol{R}_{\mathrm{d}} \boldsymbol{K}_{\mathrm{d}}^\top \tag{S33}$$

$$= (\boldsymbol{I} - \delta t \boldsymbol{K})(\boldsymbol{I} + \delta t \boldsymbol{F}) \boldsymbol{P}_{t-\delta t|t-\delta t} (\boldsymbol{I} + \delta t \boldsymbol{F})^\top (\boldsymbol{I} - \delta t \boldsymbol{K})^\top + \delta t (\boldsymbol{I} - \delta t \boldsymbol{K}) \boldsymbol{Q} (\boldsymbol{I} - \delta t \boldsymbol{K})^\top + \delta t^2 \boldsymbol{K} (\boldsymbol{R}/\delta t) \boldsymbol{K}^\top. \tag{S34}$$

Rearranging the terms above, we have that

$$
\begin{aligned}
\frac{\boldsymbol{P}_{t|t} - \boldsymbol{P}_{t-\delta t|t-\delta t}}{\delta t} = {} & (-\boldsymbol{K} + \boldsymbol{F} - \delta t\, \boldsymbol{K}\boldsymbol{F})\boldsymbol{P}_{t-\delta t|t-\delta t} + \boldsymbol{P}_{t-\delta t|t-\delta t}(-\boldsymbol{K} + \boldsymbol{F} - \delta t\, \boldsymbol{K}\boldsymbol{F})^\top \\
& + \delta t\, (-\boldsymbol{K} + \boldsymbol{F} - \delta t\, \boldsymbol{K}\boldsymbol{F})\boldsymbol{P}_{t-\delta t|t-\delta t}(-\boldsymbol{K} + \boldsymbol{F} - \delta t\, \boldsymbol{K}\boldsymbol{F})^\top \\
& + \boldsymbol{Q} - \delta t\, \boldsymbol{K}\boldsymbol{Q} - \delta t\, \boldsymbol{Q}\boldsymbol{K}^\top + \delta t^2\, \boldsymbol{K}\boldsymbol{Q}\boldsymbol{K}^\top + \boldsymbol{K}\boldsymbol{R}\boldsymbol{K}^\top.
\end{aligned} \tag{S35}
$$

Taking $\delta t \to 0$, we have the continuous-time dynamics of the posterior covariance

$$
\begin{align}
\dot{\boldsymbol{P}}_t &= (-\boldsymbol{K} + \boldsymbol{F})\boldsymbol{P}_t + \boldsymbol{P}_t(-\boldsymbol{K} + \boldsymbol{F})^\top + \boldsymbol{Q} + \boldsymbol{K}\boldsymbol{R}\boldsymbol{K}^\top \tag{S36} \\
&= \boldsymbol{F}\boldsymbol{P}_t + \boldsymbol{P}_t\boldsymbol{F}^\top + \boldsymbol{Q} - \boldsymbol{K}\boldsymbol{P}_t - \boldsymbol{P}_t\boldsymbol{K}^\top + \boldsymbol{K}\boldsymbol{R}\boldsymbol{K}^\top \tag{S37} \\
&= \boldsymbol{F}\boldsymbol{P}_t + \boldsymbol{P}_t\boldsymbol{F}^\top + \boldsymbol{Q} - \boldsymbol{K}\boldsymbol{P}_t - \cancel{\boldsymbol{P}_t\boldsymbol{K}^\top} + \cancel{\boldsymbol{P}_t\boldsymbol{K}^\top} \tag{S38} \\
&= \boldsymbol{F}\boldsymbol{P}_t + \boldsymbol{P}_t\boldsymbol{F}^\top + \boldsymbol{Q} - \boldsymbol{P}_t\boldsymbol{R}^{-1}\boldsymbol{P}_t, \tag{S39}
\end{align}
$$

where we have used $\boldsymbol{K} = \boldsymbol{P}_t\boldsymbol{R}^{-1}$ for the third and fourth equality, which is the multivariate analog of (S22). To find the steady-state value of $\boldsymbol{P}_t$, we set the left hand side to zero and arrive at the continuous-time algebraic Riccati equation (CARE)

$$
0 = \boldsymbol{F}\boldsymbol{P} + \boldsymbol{P}\boldsymbol{F}^\top + \boldsymbol{Q} - \boldsymbol{P}\boldsymbol{R}^{-1}\boldsymbol{P}, \tag{S40}
$$

which can be solved efficiently with numerical solvers.

#### 2.2 Constrained inference

In general, the discrete-time and continuous-time update equations for $\widehat{\boldsymbol{z}}_t$ are the multi-dimensional analogs to (S12):

$$
\widehat{\boldsymbol{z}}_t = \boldsymbol{W}_{\mathrm{d,pr}}\widehat{\boldsymbol{z}}_{t-\delta t} + \boldsymbol{W}_{\mathrm{d,ob}}\boldsymbol{o}_t, \qquad\qquad \mathrm{d}\widehat{\boldsymbol{z}}_t = \boldsymbol{W}_{\mathrm{pr}}\widehat{\boldsymbol{z}}_t\, \mathrm{d}t + \boldsymbol{W}_{\mathrm{ob}}\, \mathrm{d}\boldsymbol{Y}_t. \tag{S41}
$$

We can similarly (cf. (S14)) switch from discrete-time to continuous-time and back using

$$
\boldsymbol{W}_{\mathrm{d,pr}} = \boldsymbol{I} + \boldsymbol{W}_{\mathrm{pr}}\, \delta t, \qquad\qquad \boldsymbol{W}_{\mathrm{d,ob}} = \boldsymbol{W}_{\mathrm{ob}}\, \delta t. \tag{S42}
$$

For constrained inference, we set some elements of the prediction and observation weights, $\boldsymbol{W}_{\mathrm{pr}}$ and $\boldsymbol{W}_{\mathrm{ob}}$, to zero while optimizing the remaining elements to minimize the MSE, whose computation requires the error covariance. This error covariance decomposes into

$$
\boldsymbol{P}_{t|t} = \left\langle (\boldsymbol{z}_t - \widehat{\boldsymbol{z}}_t)(\boldsymbol{z}_t - \widehat{\boldsymbol{z}}_t)^\top \right\rangle = \left\langle \boldsymbol{z}_t\boldsymbol{z}_t^\top \right\rangle - \left\langle \boldsymbol{z}_t\widehat{\boldsymbol{z}}_t^\top \right\rangle - \left\langle \widehat{\boldsymbol{z}}_t\boldsymbol{z}_t^\top \right\rangle + \left\langle \widehat{\boldsymbol{z}}_t\widehat{\boldsymbol{z}}_t^\top \right\rangle \tag{S43}
$$

as the sum of four second-order moments (covariances). The first term is the covariance of the latent state. We can use (S24) to write down its discrete-time update equation and (S26) to convert it to continuous-time, dropping $\mathcal{O}(\delta t^2)$ terms:

$$
\begin{align}
\left\langle \boldsymbol{z}_t\boldsymbol{z}_t^\top \right\rangle &= \left\langle (\boldsymbol{F}_{\mathrm{d}}\boldsymbol{z}_{t-\delta t} + \boldsymbol{\eta}_t)(\boldsymbol{F}_{\mathrm{d}}\boldsymbol{z}_{t-\delta t} + \boldsymbol{\eta}_t)^\top \right\rangle \notag \\
&= \boldsymbol{F}_{\mathrm{d}} \left\langle \boldsymbol{z}_{t-\delta t}\boldsymbol{z}_{t-\delta t}^\top \right\rangle \boldsymbol{F}_{\mathrm{d}}^\top + \boldsymbol{Q}_{\mathrm{d}} \tag{S44} \\
&= (\boldsymbol{I} + \delta t\, \boldsymbol{F}) \left\langle \boldsymbol{z}_{t-\delta t}\boldsymbol{z}_{t-\delta t}^\top \right\rangle (\boldsymbol{I} + \delta t\, \boldsymbol{F})^\top + \delta t\, \boldsymbol{Q}, \notag \\
\Rightarrow \quad \frac{\mathrm{d}}{\mathrm{d}t} \left\langle \boldsymbol{z}_t\boldsymbol{z}_t^\top \right\rangle &= \boldsymbol{F} \left\langle \boldsymbol{z}_t\boldsymbol{z}_t^\top \right\rangle + \left\langle \boldsymbol{z}_t\boldsymbol{z}_t^\top \right\rangle \boldsymbol{F}^\top + \boldsymbol{Q}. \tag{S45}
\end{align}
$$

At steady state, (S44) and (S45) lead to the discrete-time and continuous-time Lyapunov equations, respectively,

$$
\left\langle \boldsymbol{z}\boldsymbol{z}^\top \right\rangle = \boldsymbol{F}_{\mathrm{d}} \left\langle \boldsymbol{z}\boldsymbol{z}^\top \right\rangle \boldsymbol{F}_{\mathrm{d}}^\top + \boldsymbol{Q}_{\mathrm{d}}, \qquad\qquad 0 = \boldsymbol{F} \left\langle \boldsymbol{z}\boldsymbol{z}^\top \right\rangle + \left\langle \boldsymbol{z}\boldsymbol{z}^\top \right\rangle \boldsymbol{F}^\top + \boldsymbol{Q}. \tag{S46}
$$

The solution to the Lyapunov equation gives the stationary value $\boldsymbol{\Sigma}_z = \left\langle \boldsymbol{z}\boldsymbol{z}^\top \right\rangle$ of the state covariance. The second and third terms in (S43) are the cross-covariance matrices of the latent state $\boldsymbol{z}_t$ and its estimate $\widehat{\boldsymbol{z}}_t$. Using (S24–S26) and (S41–S42), we have that

$$
\begin{align}
\left\langle \boldsymbol{z}_t\widehat{\boldsymbol{z}}_t^\top \right\rangle &= \left\langle (\boldsymbol{F}_{\mathrm{d}}\boldsymbol{z}_{t-\delta t} + \boldsymbol{\eta}_t)\,(\boldsymbol{W}_{\mathrm{d,pr}}\widehat{\boldsymbol{z}}_{t-\delta t} + \boldsymbol{W}_{\mathrm{d,ob}}\boldsymbol{o}_t)^\top \right\rangle \notag \\
&= \left\langle (\boldsymbol{F}_{\mathrm{d}}\boldsymbol{z}_{t-\delta t} + \boldsymbol{\eta}_t)(\boldsymbol{W}_{\mathrm{d,pr}}\widehat{\boldsymbol{z}}_{t-\delta t} + \boldsymbol{W}_{\mathrm{d,ob}}(\boldsymbol{F}_{\mathrm{d}}\boldsymbol{z}_{t-\delta t} + \boldsymbol{\eta}_t + \boldsymbol{\varepsilon}_t))^\top \right\rangle \notag \\
&= \boldsymbol{F}_{\mathrm{d}} \left\langle \boldsymbol{z}_{t-\delta t}\widehat{\boldsymbol{z}}_{t-\delta t}^\top \right\rangle \boldsymbol{W}_{\mathrm{d,pr}}^\top + \left( \boldsymbol{F}_{\mathrm{d}} \left\langle \boldsymbol{z}_{t-\delta t}\boldsymbol{z}_{t-\delta t}^\top \right\rangle \boldsymbol{F}_{\mathrm{d}}^\top + \boldsymbol{Q}_{\mathrm{d}} \right) \boldsymbol{W}_{\mathrm{d,ob}}^\top \tag{S47} \\
&= (\boldsymbol{I} + \delta t\, \boldsymbol{F}) \left\langle \boldsymbol{z}_{t-\delta t}\widehat{\boldsymbol{z}}_{t-\delta t}^\top \right\rangle (\boldsymbol{I} + \delta t\, \boldsymbol{W}_{\mathrm{pr}})^\top + \delta t \left( (\boldsymbol{I} + \delta t\, \boldsymbol{F}) \left\langle \boldsymbol{z}_{t-\delta t}\boldsymbol{z}_{t-\delta t}^\top \right\rangle (\boldsymbol{I} + \delta t\, \boldsymbol{F})^\top + \delta t\, \boldsymbol{Q} \right)^\top \boldsymbol{W}_{\mathrm{ob}}^\top \notag
\end{align}
$$

$$= \left\langle \boldsymbol{z}_{t-\delta t} \widehat{\boldsymbol{z}}_{t-\delta t}^\top \right\rangle + \delta t\, \boldsymbol{F} \left\langle \boldsymbol{z}_{t-\delta t} \widehat{\boldsymbol{z}}_{t-\delta t}^\top \right\rangle + \delta t \left\langle \boldsymbol{z}_{t-\delta t} \widehat{\boldsymbol{z}}_{t-\delta t}^\top \right\rangle \boldsymbol{W}_{\mathrm{pr}}^\top + \delta t \left\langle \boldsymbol{z}_{t-\delta t} \boldsymbol{z}_{t-\delta t}^\top \right\rangle \boldsymbol{W}_{\mathrm{ob}}^\top + \mathcal{O}\left(\delta t^2\right)$$

$$\Rightarrow \quad \frac{\mathrm{d}}{\mathrm{d}t} \left\langle \boldsymbol{z}_t \widehat{\boldsymbol{z}}_t^\top \right\rangle = \boldsymbol{F} \left\langle \boldsymbol{z}_t \widehat{\boldsymbol{z}}_t^\top \right\rangle + \left\langle \boldsymbol{z}_t \widehat{\boldsymbol{z}}_t^\top \right\rangle \boldsymbol{W}_{\mathrm{pr}}^\top + \left\langle \boldsymbol{z}_t \boldsymbol{z}_t^\top \right\rangle \boldsymbol{W}_{\mathrm{ob}}^\top. \tag{S48}$$

At steady state, (S47) and (S48) lead to the discrete-time and continuous-time Sylvester equations, respectively, and transposing them gives the analogous results for $\left\langle \widehat{\boldsymbol{z}} \boldsymbol{z}^\top \right\rangle$:

$$\left\langle \boldsymbol{z} \widehat{\boldsymbol{z}}^\top \right\rangle = \boldsymbol{F}_{\mathrm{d}} \left\langle \boldsymbol{z} \widehat{\boldsymbol{z}}^\top \right\rangle \boldsymbol{W}_{\mathrm{d,pr}}^\top + \left\langle \boldsymbol{z} \boldsymbol{z}^\top \right\rangle \boldsymbol{W}_{\mathrm{d,ob}}^\top, \qquad 0 = \boldsymbol{F} \left\langle \boldsymbol{z} \widehat{\boldsymbol{z}}^\top \right\rangle + \left\langle \boldsymbol{z} \widehat{\boldsymbol{z}}^\top \right\rangle \boldsymbol{W}_{\mathrm{pr}}^\top + \left\langle \boldsymbol{z} \boldsymbol{z}^\top \right\rangle \boldsymbol{W}_{\mathrm{ob}}^\top, \tag{S49}$$

$$\left\langle \widehat{\boldsymbol{z}} \boldsymbol{z}^\top \right\rangle = \boldsymbol{W}_{\mathrm{d,pr}} \left\langle \widehat{\boldsymbol{z}} \boldsymbol{z}^\top \right\rangle \boldsymbol{F}_{\mathrm{d}}^\top + \boldsymbol{W}_{\mathrm{d,ob}} \left\langle \boldsymbol{z} \boldsymbol{z}^\top \right\rangle, \qquad 0 = \boldsymbol{W}_{\mathrm{pr}} \left\langle \widehat{\boldsymbol{z}} \boldsymbol{z}^\top \right\rangle + \left\langle \widehat{\boldsymbol{z}} \boldsymbol{z}^\top \right\rangle \boldsymbol{F}^\top + \boldsymbol{W}_{\mathrm{ob}} \left\langle \boldsymbol{z} \boldsymbol{z}^\top \right\rangle. \tag{S50}$$

The final term in (S43) is the covariance of the estimate $\widehat{\boldsymbol{z}}_t$. Using (S24–S26) and (S41–S42) again, we have that

$$\begin{aligned}
\left\langle \widehat{\boldsymbol{z}}_t \widehat{\boldsymbol{z}}_t^\top \right\rangle &= \left\langle \left( \boldsymbol{W}_{\mathrm{d,pr}} \widehat{\boldsymbol{z}}_{t-\delta t} + \boldsymbol{W}_{\mathrm{d,ob}} \boldsymbol{o}_t \right) \left( \boldsymbol{W}_{\mathrm{d,pr}} \widehat{\boldsymbol{z}}_{t-\delta t} + \boldsymbol{W}_{\mathrm{d,ob}} \boldsymbol{o}_t \right)^\top \right\rangle \\
&= \boldsymbol{W}_{\mathrm{d,pr}} \left\langle \widehat{\boldsymbol{z}}_{t-\delta t} \widehat{\boldsymbol{z}}_{t-\delta t}^\top \right\rangle \boldsymbol{W}_{\mathrm{d,pr}}^\top + \boldsymbol{W}_{\mathrm{d,ob}} \left\langle \left( \boldsymbol{F}_{\mathrm{d}} \boldsymbol{z}_{t-\delta t} + \boldsymbol{\eta}_t + \boldsymbol{\varepsilon}_t \right) \widehat{\boldsymbol{z}}_{t-\delta t}^\top \right\rangle \boldsymbol{W}_{\mathrm{d,pr}}^\top \\
&\quad + \boldsymbol{W}_{\mathrm{d,pr}} \left\langle \widehat{\boldsymbol{z}}_{t-\delta t} \left( \boldsymbol{F}_{\mathrm{d}} \boldsymbol{z}_{t-\delta t} + \boldsymbol{\eta}_t + \boldsymbol{\varepsilon}_t \right)^\top \right\rangle \boldsymbol{W}_{\mathrm{d,ob}}^\top + \boldsymbol{W}_{\mathrm{d,ob}} \left\langle \left( \boldsymbol{F}_{\mathrm{d}} \boldsymbol{z}_{t-\delta t} + \boldsymbol{\eta}_t + \boldsymbol{\varepsilon}_t \right) \left( \boldsymbol{F}_{\mathrm{d}} \boldsymbol{z}_{t-\delta t} + \boldsymbol{\eta}_t + \boldsymbol{\varepsilon}_t \right)^\top \right\rangle \boldsymbol{W}_{\mathrm{d,ob}}^\top \\
&= \boldsymbol{W}_{\mathrm{d,pr}} \left\langle \widehat{\boldsymbol{z}}_{t-\delta t} \widehat{\boldsymbol{z}}_{t-\delta t}^\top \right\rangle \boldsymbol{W}_{\mathrm{d,pr}}^\top + \boldsymbol{W}_{\mathrm{d,ob}} \boldsymbol{F}_{\mathrm{d}} \left\langle \boldsymbol{z}_{t-\delta t} \widehat{\boldsymbol{z}}_{t-\delta t}^\top \right\rangle \boldsymbol{W}_{\mathrm{d,pr}}^\top + \boldsymbol{W}_{\mathrm{d,pr}} \left\langle \widehat{\boldsymbol{z}}_{t-\delta t} \boldsymbol{z}_{t-\delta t}^\top \right\rangle \boldsymbol{F}_{\mathrm{d}}^\top \boldsymbol{W}_{\mathrm{d,ob}}^\top \\
&\quad + \boldsymbol{W}_{\mathrm{d,ob}} \left( \boldsymbol{F}_{\mathrm{d}} \left\langle \boldsymbol{z}_{t-\delta t} \boldsymbol{z}_{t-\delta t}^\top \right\rangle \boldsymbol{F}_{\mathrm{d}}^\top + \boldsymbol{Q}_{\mathrm{d}} \right) \boldsymbol{W}_{\mathrm{d,ob}}^\top + \boldsymbol{W}_{\mathrm{d,ob}} \boldsymbol{R}_{\mathrm{d}} \boldsymbol{W}_{\mathrm{d,ob}}^\top
\end{aligned} \tag{S51}$$

$$\begin{aligned}
&= \left\langle \widehat{\boldsymbol{z}}_{t-\delta t} \widehat{\boldsymbol{z}}_{t-\delta t}^\top \right\rangle \\
&\quad + \delta t \left( \boldsymbol{W}_{\mathrm{pr}} \left\langle \widehat{\boldsymbol{z}}_{t-\delta t} \widehat{\boldsymbol{z}}_{t-\delta t}^\top \right\rangle + \left\langle \widehat{\boldsymbol{z}}_{t-\delta t} \widehat{\boldsymbol{z}}_{t-\delta t}^\top \right\rangle \boldsymbol{W}_{\mathrm{pr}}^\top + \boldsymbol{W}_{\mathrm{ob}} \left\langle \boldsymbol{z}_{t-\delta t} \widehat{\boldsymbol{z}}_{t-\delta t}^\top \right\rangle + \left\langle \widehat{\boldsymbol{z}}_{t-\delta t} \boldsymbol{z}_{t-\delta t}^\top \right\rangle \boldsymbol{W}_{\mathrm{ob}}^\top + \boldsymbol{W}_{\mathrm{ob}} \boldsymbol{R} \boldsymbol{W}_{\mathrm{ob}}^\top \right) \\
&\quad + \mathcal{O}\left(\delta t^2\right)
\end{aligned}$$

$$\Rightarrow \quad \frac{\mathrm{d}}{\mathrm{d}t} \left\langle \widehat{\boldsymbol{z}}_t \widehat{\boldsymbol{z}}_t^\top \right\rangle = \boldsymbol{W}_{\mathrm{pr}} \left\langle \widehat{\boldsymbol{z}}_t \widehat{\boldsymbol{z}}_t^\top \right\rangle + \left\langle \widehat{\boldsymbol{z}}_t \widehat{\boldsymbol{z}}_t^\top \right\rangle \boldsymbol{W}_{\mathrm{pr}}^\top + \boldsymbol{W}_{\mathrm{ob}} \left\langle \boldsymbol{z}_t \widehat{\boldsymbol{z}}_t^\top \right\rangle + \left\langle \widehat{\boldsymbol{z}}_t \boldsymbol{z}_t^\top \right\rangle \boldsymbol{W}_{\mathrm{ob}}^\top + \boldsymbol{W}_{\mathrm{ob}} \boldsymbol{R} \boldsymbol{W}_{\mathrm{ob}}^\top. \tag{S52}$$

At steady state, (S51) and (S52) lead to another set of Lyapunov equations

$$\begin{aligned}
\left\langle \widehat{\boldsymbol{z}} \widehat{\boldsymbol{z}}^\top \right\rangle &= \boldsymbol{W}_{\mathrm{d,pr}} \left\langle \widehat{\boldsymbol{z}} \widehat{\boldsymbol{z}}^\top \right\rangle \boldsymbol{W}_{\mathrm{d,pr}}^\top \\
&\quad + \boldsymbol{W}_{\mathrm{d,ob}} \boldsymbol{F}_{\mathrm{d}} \left\langle \boldsymbol{z} \widehat{\boldsymbol{z}}^\top \right\rangle \boldsymbol{W}_{\mathrm{d,pr}}^\top + \boldsymbol{W}_{\mathrm{d,pr}} \left\langle \widehat{\boldsymbol{z}} \boldsymbol{z}^\top \right\rangle \boldsymbol{F}_{\mathrm{d}}^\top \boldsymbol{W}_{\mathrm{d,ob}}^\top + \boldsymbol{W}_{\mathrm{d,ob}} \left\langle \boldsymbol{z} \boldsymbol{z}^\top \right\rangle \boldsymbol{W}_{\mathrm{d,ob}}^\top + \boldsymbol{W}_{\mathrm{d,ob}} \boldsymbol{R}_{\mathrm{d}} \boldsymbol{W}_{\mathrm{d,ob}}^\top,
\end{aligned} \tag{S53a}$$

$$0 = \boldsymbol{W}_{\mathrm{pr}} \left\langle \widehat{\boldsymbol{z}} \widehat{\boldsymbol{z}}^\top \right\rangle + \left\langle \widehat{\boldsymbol{z}} \widehat{\boldsymbol{z}}^\top \right\rangle \boldsymbol{W}_{\mathrm{pr}}^\top + \boldsymbol{W}_{\mathrm{ob}} \left\langle \boldsymbol{z} \widehat{\boldsymbol{z}}^\top \right\rangle + \left\langle \widehat{\boldsymbol{z}} \boldsymbol{z}^\top \right\rangle \boldsymbol{W}_{\mathrm{ob}}^\top + \boldsymbol{W}_{\mathrm{ob}} \boldsymbol{R} \boldsymbol{W}_{\mathrm{ob}}^\top. \tag{S53b}$$

##### 2.2.1 Gradients

We minimize the MSE by gradient descent subject to constraints on the prediction and observation weights (see Methods for details of the gradient descent procedure). We impose constraints on the information flow from the $j$-th latent state estimate (or observation) to the $i$-th latent state estimate by fixing the corresponding $(i, j)$-entry to zero, and we update the remaining entries during optimization. To do so, we need the gradients of the MSE with respect to individual entries in the prediction and observation weight matrices rather than the gradient with respect to the entire weight matrix. We can express the gradient of the MSE with respect to the individual $(i, j)$-entry of the weight $\boldsymbol{W}_\bullet \in \{\boldsymbol{W}_{\mathrm{d,pr}}, \boldsymbol{W}_{\mathrm{d,ob}}, \boldsymbol{W}_{\mathrm{pr}}, \boldsymbol{W}_{\mathrm{ob}}\}$ in terms of the stationary error covariance $\boldsymbol{P}$ using (S27) and (S43)

$$\frac{\partial\, \mathrm{tr}(\boldsymbol{P})}{\partial \boldsymbol{W}_\bullet^{ij}} = \mathrm{tr} \left[ \frac{\partial \boldsymbol{P}}{\partial \boldsymbol{W}_\bullet^{ij}} \right] = \mathrm{tr} \left[ -\frac{\partial \left\langle \boldsymbol{z}_t \widehat{\boldsymbol{z}}_t^\top \right\rangle}{\partial \boldsymbol{W}_\bullet^{ij}} - \frac{\partial \left\langle \widehat{\boldsymbol{z}}_t \boldsymbol{z}_t^\top \right\rangle}{\partial \boldsymbol{W}_\bullet^{ij}} + \frac{\partial \left\langle \widehat{\boldsymbol{z}}_t \widehat{\boldsymbol{z}}_t^\top \right\rangle}{\partial \boldsymbol{W}_\bullet^{ij}} \right]. \tag{S54}$$

To find the gradients on the right hand side, we differentiate (S49–S50) and (S53) with respect to $\boldsymbol{W}_\bullet^{ij}$. Differentiating (S49) with respect to the $(i, j)$-entry of the prediction and observation weights, we have

$$\frac{\partial \left\langle \boldsymbol{z} \widehat{\boldsymbol{z}}^\top \right\rangle}{\partial \boldsymbol{W}_{\mathrm{d,pr}}^{ij}} = \boldsymbol{F}_{\mathrm{d}} \frac{\partial \left\langle \boldsymbol{z} \widehat{\boldsymbol{z}}^\top \right\rangle}{\partial \boldsymbol{W}_{\mathrm{d,pr}}^{ij}} \boldsymbol{W}_{\mathrm{d,pr}}^\top + \boldsymbol{F}_{\mathrm{d}} \left\langle \boldsymbol{z} \widehat{\boldsymbol{z}}^\top \right\rangle \boldsymbol{J}^{ji}, \qquad 0 = \boldsymbol{F} \frac{\partial \left\langle \boldsymbol{z} \widehat{\boldsymbol{z}}^\top \right\rangle}{\partial \boldsymbol{W}_{\mathrm{pr}}^{ij}} + \frac{\partial \left\langle \boldsymbol{z} \widehat{\boldsymbol{z}}^\top \right\rangle}{\partial \boldsymbol{W}_{\mathrm{pr}}^{ij}} \boldsymbol{W}_{\mathrm{pr}}^\top + \left\langle \boldsymbol{z} \widehat{\boldsymbol{z}}^\top \right\rangle \boldsymbol{J}^{ji}, \tag{S55}$$

$$\frac{\partial \left\langle \boldsymbol{z} \widehat{\boldsymbol{z}}^\top \right\rangle}{\partial \boldsymbol{W}_{\mathrm{d,ob}}^{ij}} = \boldsymbol{F}_{\mathrm{d}} \frac{\partial \left\langle \boldsymbol{z} \widehat{\boldsymbol{z}}^\top \right\rangle}{\partial \boldsymbol{W}_{\mathrm{d,ob}}^{ij}} \boldsymbol{W}_{\mathrm{d,pr}}^\top + \left\langle \boldsymbol{z} \boldsymbol{z}^\top \right\rangle \boldsymbol{J}^{ji}, \qquad 0 = \boldsymbol{F} \frac{\partial \left\langle \boldsymbol{z} \widehat{\boldsymbol{z}}^\top \right\rangle}{\partial \boldsymbol{W}_{\mathrm{ob}}^{ij}} + \frac{\partial \left\langle \boldsymbol{z} \widehat{\boldsymbol{z}}^\top \right\rangle}{\partial \boldsymbol{W}_{\mathrm{ob}}^{ij}} \boldsymbol{W}_{\mathrm{pr}}^\top + \left\langle \boldsymbol{z} \boldsymbol{z}^\top \right\rangle \boldsymbol{J}^{ji}, \tag{S56}$$

where $\boldsymbol{J}^{ij}$ is the single-entry matrix with $1$ in the $(i, j)$-entry and zero everywhere else, such that any $(k, l)$-entry is given by

$$\left( \boldsymbol{J}^{ij} \right)_{kl} = \delta_{ik} \delta_{jl}. \tag{S57}$$

Differentiating (S50) with respect to the $(i,j)$-entry of the prediction and observation weights gives

$$\frac{\partial \langle \widehat{\boldsymbol{z}} \boldsymbol{z}^\top \rangle}{\partial \boldsymbol{W}_{\mathrm{d,pr}}^{ij}} = \boldsymbol{W}_{\mathrm{d,pr}} \frac{\partial \langle \widehat{\boldsymbol{z}} \boldsymbol{z}^\top \rangle}{\partial \boldsymbol{W}_{\mathrm{d,pr}}^{ij}} \boldsymbol{F}_{\mathrm{d}}^\top + \boldsymbol{J}^{ij} \langle \widehat{\boldsymbol{z}} \boldsymbol{z}^\top \rangle \boldsymbol{F}_{\mathrm{d}}^\top, \qquad 0 = \boldsymbol{W}_{\mathrm{pr}} \frac{\partial \langle \widehat{\boldsymbol{z}} \boldsymbol{z}^\top \rangle}{\partial \boldsymbol{W}_{\mathrm{pr}}^{ij}} + \frac{\partial \langle \widehat{\boldsymbol{z}} \boldsymbol{z}^\top \rangle}{\partial \boldsymbol{W}_{\mathrm{pr}}^{ij}} \boldsymbol{F}^\top + \boldsymbol{J}^{ij} \langle \widehat{\boldsymbol{z}} \boldsymbol{z}^\top \rangle \tag{S58}$$

$$\frac{\partial \langle \widehat{\boldsymbol{z}} \boldsymbol{z}^\top \rangle}{\partial \boldsymbol{W}_{\mathrm{d,ob}}^{ij}} = \boldsymbol{W}_{\mathrm{d,pr}} \frac{\partial \langle \widehat{\boldsymbol{z}} \boldsymbol{z}^\top \rangle}{\partial \boldsymbol{W}_{\mathrm{d,ob}}^{ij}} \boldsymbol{F}_{\mathrm{d}}^\top + \boldsymbol{J}^{ij} \langle \boldsymbol{z} \boldsymbol{z}^\top \rangle, \qquad 0 = \boldsymbol{W}_{\mathrm{pr}} \frac{\partial \langle \widehat{\boldsymbol{z}} \boldsymbol{z}^\top \rangle}{\partial \boldsymbol{W}_{\mathrm{ob}}^{ij}} + \frac{\partial \langle \widehat{\boldsymbol{z}} \boldsymbol{z}^\top \rangle}{\partial \boldsymbol{W}_{\mathrm{ob}}^{ij}} \boldsymbol{F}^\top + \boldsymbol{J}^{ij} \langle \boldsymbol{z} \boldsymbol{z}^\top \rangle. \tag{S59}$$

Finally, we differentiate (S53) with respect to the $(i,j)$-entry of the prediction and observation weights to get

$$\begin{aligned} \frac{\partial \langle \widehat{\boldsymbol{z}} \widehat{\boldsymbol{z}}^\top \rangle}{\partial \boldsymbol{W}_{\mathrm{d,pr}}^{ij}} = {} & \boldsymbol{W}_{\mathrm{d,pr}} \frac{\partial \langle \widehat{\boldsymbol{z}} \widehat{\boldsymbol{z}}^\top \rangle}{\partial \boldsymbol{W}_{\mathrm{d,pr}}^{ij}} \boldsymbol{W}_{\mathrm{d,pr}}^\top + \boldsymbol{J}^{ij} \langle \widehat{\boldsymbol{z}} \widehat{\boldsymbol{z}}^\top \rangle \boldsymbol{W}_{\mathrm{d,pr}}^\top + \boldsymbol{W}_{\mathrm{d,pr}} \langle \widehat{\boldsymbol{z}} \widehat{\boldsymbol{z}}^\top \rangle \boldsymbol{J}^{ji} \\ & + \boldsymbol{W}_{\mathrm{d,ob}} \boldsymbol{F}_{\mathrm{d}} \langle \boldsymbol{z} \widehat{\boldsymbol{z}}^\top \rangle \boldsymbol{J}^{ji} + \boldsymbol{W}_{\mathrm{d,ob}} \boldsymbol{F}_{\mathrm{d}} \frac{\partial \langle \boldsymbol{z} \widehat{\boldsymbol{z}}^\top \rangle}{\partial \boldsymbol{W}_{\mathrm{d,pr}}^{ij}} \boldsymbol{W}_{\mathrm{d,pr}}^\top + \boldsymbol{J}^{ij} \langle \widehat{\boldsymbol{z}} \boldsymbol{z}^\top \rangle \boldsymbol{F}_{\mathrm{d}}^\top \boldsymbol{W}_{\mathrm{d,ob}}^\top + \boldsymbol{W}_{\mathrm{d,pr}} \frac{\partial \langle \widehat{\boldsymbol{z}} \boldsymbol{z}^\top \rangle}{\partial \boldsymbol{W}_{\mathrm{d,pr}}^{ij}} \boldsymbol{F}_{\mathrm{d}}^\top \boldsymbol{W}_{\mathrm{d,ob}}^\top, \end{aligned} \tag{S60a}$$

$$0 = \boldsymbol{W}_{\mathrm{pr}} \frac{\partial \langle \widehat{\boldsymbol{z}} \widehat{\boldsymbol{z}}^\top \rangle}{\partial \boldsymbol{W}_{\mathrm{pr}}^{ij}} + \frac{\partial \langle \widehat{\boldsymbol{z}} \widehat{\boldsymbol{z}}^\top \rangle}{\partial \boldsymbol{W}_{\mathrm{pr}}^{ij}} \boldsymbol{W}_{\mathrm{pr}}^\top + \boldsymbol{J}^{ij} \langle \widehat{\boldsymbol{z}} \widehat{\boldsymbol{z}}^\top \rangle + \langle \widehat{\boldsymbol{z}} \widehat{\boldsymbol{z}}^\top \rangle \boldsymbol{J}^{ji} + \boldsymbol{W}_{\mathrm{ob}} \frac{\partial \langle \boldsymbol{z} \widehat{\boldsymbol{z}}^\top \rangle}{\partial \boldsymbol{W}_{\mathrm{pr}}^{ij}} + \frac{\partial \langle \widehat{\boldsymbol{z}} \boldsymbol{z}^\top \rangle}{\partial \boldsymbol{W}_{\mathrm{pr}}^{ij}} \boldsymbol{W}_{\mathrm{ob}}^\top, \tag{S60b}$$

$$\begin{aligned} \frac{\partial \langle \widehat{\boldsymbol{z}} \widehat{\boldsymbol{z}}^\top \rangle}{\partial \boldsymbol{W}_{\mathrm{d,ob}}^{ij}} = {} & \boldsymbol{W}_{\mathrm{d,pr}} \frac{\partial \langle \widehat{\boldsymbol{z}} \widehat{\boldsymbol{z}}^\top \rangle}{\partial \boldsymbol{W}_{\mathrm{d,ob}}^{ij}} \boldsymbol{W}_{\mathrm{d,pr}}^\top + \boldsymbol{J}^{ij} \boldsymbol{F}_{\mathrm{d}} \langle \boldsymbol{z} \widehat{\boldsymbol{z}}^\top \rangle \boldsymbol{W}_{\mathrm{d,pr}}^\top + \boldsymbol{W}_{\mathrm{d,ob}} \boldsymbol{F}_{\mathrm{d}} \frac{\partial \langle \boldsymbol{z} \widehat{\boldsymbol{z}}^\top \rangle}{\partial \boldsymbol{W}_{\mathrm{d,ob}}^{ij}} \boldsymbol{W}_{\mathrm{d,pr}}^\top + \boldsymbol{W}_{\mathrm{d,pr}} \langle \widehat{\boldsymbol{z}} \boldsymbol{z}^\top \rangle \boldsymbol{F}_{\mathrm{d}}^\top \boldsymbol{J}^{ji} \\ & + \boldsymbol{W}_{\mathrm{d,pr}} \frac{\partial \langle \widehat{\boldsymbol{z}} \boldsymbol{z}^\top \rangle}{\partial \boldsymbol{W}_{\mathrm{d,ob}}^{ij}} \boldsymbol{F}_{\mathrm{d}}^\top \boldsymbol{W}_{\mathrm{d,ob}}^\top + \boldsymbol{J}^{ij} \langle \boldsymbol{z} \boldsymbol{z}^\top \rangle \boldsymbol{W}_{\mathrm{d,ob}}^\top + \boldsymbol{W}_{\mathrm{d,ob}} \langle \boldsymbol{z} \boldsymbol{z}^\top \rangle \boldsymbol{J}^{ji} + \boldsymbol{J}^{ij} \boldsymbol{R}_{\mathrm{d}} \boldsymbol{W}_{\mathrm{d,ob}}^\top + \boldsymbol{W}_{\mathrm{d,ob}} \boldsymbol{R}_{\mathrm{d}} \boldsymbol{J}^{ji}, \end{aligned} \tag{S61a}$$

$$0 = \boldsymbol{W}_{\mathrm{pr}} \frac{\partial \langle \widehat{\boldsymbol{z}} \widehat{\boldsymbol{z}}^\top \rangle}{\partial \boldsymbol{W}_{\mathrm{ob}}^{ij}} + \frac{\partial \langle \widehat{\boldsymbol{z}} \widehat{\boldsymbol{z}}^\top \rangle}{\partial \boldsymbol{W}_{\mathrm{ob}}^{ij}} \boldsymbol{W}_{\mathrm{pr}}^\top + \boldsymbol{W}_{\mathrm{ob}} \frac{\partial \langle \boldsymbol{z} \widehat{\boldsymbol{z}}^\top \rangle}{\partial \boldsymbol{W}_{\mathrm{ob}}^{ij}} + \frac{\partial \langle \widehat{\boldsymbol{z}} \boldsymbol{z}^\top \rangle}{\partial \boldsymbol{W}_{\mathrm{ob}}^{ij}} \boldsymbol{W}_{\mathrm{ob}}^\top + \boldsymbol{J}^{ij} \langle \boldsymbol{z} \widehat{\boldsymbol{z}}^\top \rangle + \langle \widehat{\boldsymbol{z}} \boldsymbol{z}^\top \rangle \boldsymbol{J}^{ji} + \boldsymbol{J}^{ij} \boldsymbol{R} \boldsymbol{W}_{\mathrm{ob}}^\top + \boldsymbol{W}_{\mathrm{ob}} \boldsymbol{R} \boldsymbol{J}^{ji}. \tag{S61b}$$

The optimization procedure alternates between evaluating the second-order moments and computing the gradients. At each step of gradient descent, we first evaluate the second-order moments by solving (S46), (S49), (S50), and (S53). Then, we compute the gradient of the cross-covariances $\langle \boldsymbol{z} \widehat{\boldsymbol{z}}^\top \rangle$ and $\langle \widehat{\boldsymbol{z}} \boldsymbol{z}^\top \rangle$ with respect to individual entries in the weights by solving the Sylvester equations (S55–S56) and (S58–S59). Next, we compute the gradient of the estimate covariance $\langle \widehat{\boldsymbol{z}} \widehat{\boldsymbol{z}}^\top \rangle$ by solving the Lyapunov equations (S60–S61). The Sylvester and Lyapunov equations can be solved efficiently with numerical solvers. Finally, we update the weights according to

$$\boldsymbol{W}_{\mathrm{d,pr}}^{ij} \leftarrow \boldsymbol{W}_{\mathrm{d,pr}}^{ij} - \epsilon \, \mathrm{tr} \left[ \frac{\partial \boldsymbol{P}}{\partial \boldsymbol{W}_{\mathrm{d,pr}}^{ij}} \right], \qquad \boldsymbol{W}_{\mathrm{pr}}^{ij} \leftarrow \boldsymbol{W}_{\mathrm{pr}}^{ij} - \epsilon \, \mathrm{tr} \left[ \frac{\partial \boldsymbol{P}}{\partial \boldsymbol{W}_{\mathrm{pr}}^{ij}} \right], \tag{S62}$$

$$\boldsymbol{W}_{\mathrm{d,ob}}^{ij} \leftarrow \boldsymbol{W}_{\mathrm{d,ob}}^{ij} - \epsilon \, \mathrm{tr} \left[ \frac{\partial \boldsymbol{P}}{\partial \boldsymbol{W}_{\mathrm{d,ob}}^{ij}} \right], \qquad \boldsymbol{W}_{\mathrm{ob}}^{ij} \leftarrow \boldsymbol{W}_{\mathrm{ob}}^{ij} - \epsilon \, \mathrm{tr} \left[ \frac{\partial \boldsymbol{P}}{\partial \boldsymbol{W}_{\mathrm{ob}}^{ij}} \right], \tag{S63}$$

where $\epsilon$ sets the learning rate.

##### 2.2.2 Hessian

To speed up the optimization of the continuous-time prediction and observation weights, we use Newton's method whenever possible to take advantage of the curvature of the loss landscape. This involves computing the Hessian of the MSE with respect to the prediction and observation weights

$$\nabla^2 \mathsf{MSE} = \begin{bmatrix} \nabla^2_{\mathrm{pr,pr}} \mathsf{MSE} & \nabla^2_{\mathrm{pr,ob}} \mathsf{MSE} \\ \nabla^2_{\mathrm{ob,pr}} \mathsf{MSE} & \nabla^2_{\mathrm{ob,ob}} \mathsf{MSE} \end{bmatrix}. \tag{S64}$$

Here, each $\nabla^2_{\bullet,\bullet} \mathsf{MSE}$ is a block matrix whose $(n_{kl}, m_{ij})$-element is given by

$$\left( \nabla^2_{\bullet,\bullet} \mathsf{MSE} \right)_{n_{kl}, m_{ij}} = \mathrm{tr} \left[ \frac{\partial^2 \boldsymbol{P}}{\partial \boldsymbol{W}_{\bullet}^{kl} \partial \boldsymbol{W}_{\bullet}^{ij}} \right]. \tag{S65}$$

Note that we compute the second-order derivatives only for matrix elements that are not under constraint. We first consider the elements of the upper-left block $\nabla^2_{\mathrm{pr,pr}} \mathsf{MSE}$:

$$\frac{\partial^2 \boldsymbol{P}}{\partial \boldsymbol{W}_{\mathrm{pr}}^{kl} \partial \boldsymbol{W}_{\mathrm{pr}}^{ij}} = - \frac{\partial^2 \langle \boldsymbol{z} \widehat{\boldsymbol{z}}^\top \rangle}{\partial \boldsymbol{W}_{\mathrm{pr}}^{kl} \partial \boldsymbol{W}_{\mathrm{pr}}^{ij}} - \frac{\partial^2 \langle \widehat{\boldsymbol{z}} \boldsymbol{z}^\top \rangle}{\partial \boldsymbol{W}_{\mathrm{pr}}^{kl} \partial \boldsymbol{W}_{\mathrm{pr}}^{ij}} + \frac{\partial^2 \langle \widehat{\boldsymbol{z}} \widehat{\boldsymbol{z}}^\top \rangle}{\partial \boldsymbol{W}_{\mathrm{pr}}^{kl} \partial \boldsymbol{W}_{\mathrm{pr}}^{ij}}. \tag{S66}$$

We can find an expression for the second term on the right hand side of (S66) by differentiating (S58) with respect to the $(k, l)$-entry of the prediction weight

$$
\frac{\partial}{\partial \boldsymbol{W}_{\text{pr}}^{kl}} \left[ 0 = \boldsymbol{W}_{\text{pr}} \frac{\partial \left\langle \widehat{\boldsymbol{z}} \boldsymbol{z}^\top \right\rangle}{\partial \boldsymbol{W}_{\text{pr}}^{ij}} + \frac{\partial \left\langle \widehat{\boldsymbol{z}} \boldsymbol{z}^\top \right\rangle}{\partial \boldsymbol{W}_{\text{pr}}^{ij}} \boldsymbol{F}^\top + \boldsymbol{J}^{ij} \left\langle \widehat{\boldsymbol{z}} \boldsymbol{z}^\top \right\rangle \right]
$$

$$
0 = \boldsymbol{W}_{\text{pr}} \frac{\partial^2 \left\langle \widehat{\boldsymbol{z}} \boldsymbol{z}^\top \right\rangle}{\partial \boldsymbol{W}_{\text{pr}}^{kl} \partial \boldsymbol{W}_{\text{pr}}^{ij}} + \frac{\partial^2 \left\langle \widehat{\boldsymbol{z}} \boldsymbol{z}^\top \right\rangle}{\partial \boldsymbol{W}_{\text{pr}}^{kl} \partial \boldsymbol{W}_{\text{pr}}^{ij}} \boldsymbol{F}^\top + \left[ \boldsymbol{J}^{kl} \frac{\partial \left\langle \widehat{\boldsymbol{z}} \boldsymbol{z}^\top \right\rangle}{\partial \boldsymbol{W}_{\text{pr}}^{ij}} + \boldsymbol{J}^{ij} \frac{\partial \left\langle \widehat{\boldsymbol{z}} \boldsymbol{z}^\top \right\rangle}{\partial \boldsymbol{W}_{\text{pr}}^{kl}} \right]. \tag{S67}
$$

(S67) is a continuous-time Sylvester equation, the solution to which is the second term in (S66). Transposing the solution will give the first term in (S66). To obtain the third term, we differentiate (S60b) with respect to the $(k, l)$-entry of the prediction weight

$$
\frac{\partial}{\partial \boldsymbol{W}_{\text{pr}}^{kl}} \left[ 0 = \boldsymbol{W}_{\text{pr}} \frac{\partial \left\langle \widehat{\boldsymbol{z}} \widehat{\boldsymbol{z}}^\top \right\rangle}{\partial \boldsymbol{W}_{\text{pr}}^{ij}} + \frac{\partial \left\langle \widehat{\boldsymbol{z}} \widehat{\boldsymbol{z}}^\top \right\rangle}{\partial \boldsymbol{W}_{\text{pr}}^{ij}} \boldsymbol{W}_{\text{pr}}^\top + \boldsymbol{J}^{ij} \left\langle \widehat{\boldsymbol{z}} \widehat{\boldsymbol{z}}^\top \right\rangle + \left\langle \widehat{\boldsymbol{z}} \widehat{\boldsymbol{z}}^\top \right\rangle \boldsymbol{J}^{ji} + \boldsymbol{W}_{\text{ob}} \frac{\partial \left\langle \boldsymbol{z} \widehat{\boldsymbol{z}}^\top \right\rangle}{\partial \boldsymbol{W}_{\text{pr}}^{ij}} + \frac{\partial \left\langle \widehat{\boldsymbol{z}} \boldsymbol{z}^\top \right\rangle}{\partial \boldsymbol{W}_{\text{pr}}^{ij}} \boldsymbol{W}_{\text{ob}}^\top \right]
$$

$$
\begin{aligned}
0 = {} & \boldsymbol{W}_{\text{pr}} \frac{\partial^2 \left\langle \widehat{\boldsymbol{z}} \widehat{\boldsymbol{z}}^\top \right\rangle}{\partial \boldsymbol{W}_{\text{pr}}^{kl} \partial \boldsymbol{W}_{\text{pr}}^{ij}} + \frac{\partial^2 \left\langle \widehat{\boldsymbol{z}} \widehat{\boldsymbol{z}}^\top \right\rangle}{\partial \boldsymbol{W}_{\text{pr}}^{kl} \partial \boldsymbol{W}_{\text{pr}}^{ij}} \boldsymbol{W}_{\text{pr}}^\top \\
& + \left[ \boldsymbol{J}^{kl} \frac{\partial \left\langle \widehat{\boldsymbol{z}} \widehat{\boldsymbol{z}}^\top \right\rangle}{\partial \boldsymbol{W}_{\text{pr}}^{ij}} + \boldsymbol{J}^{ij} \frac{\partial \left\langle \widehat{\boldsymbol{z}} \widehat{\boldsymbol{z}}^\top \right\rangle}{\partial \boldsymbol{W}_{\text{pr}}^{kl}} + \frac{\partial \left\langle \widehat{\boldsymbol{z}} \widehat{\boldsymbol{z}}^\top \right\rangle}{\partial \boldsymbol{W}_{\text{pr}}^{ij}} \boldsymbol{J}^{lk} + \frac{\partial \left\langle \widehat{\boldsymbol{z}} \widehat{\boldsymbol{z}}^\top \right\rangle}{\partial \boldsymbol{W}_{\text{pr}}^{kl}} \boldsymbol{J}^{ji} + \boldsymbol{W}_{\text{ob}} \frac{\partial^2 \left\langle \boldsymbol{z} \widehat{\boldsymbol{z}}^\top \right\rangle}{\partial \boldsymbol{W}_{\text{pr}}^{kl} \partial \boldsymbol{W}_{\text{pr}}^{ij}} + \frac{\partial^2 \left\langle \widehat{\boldsymbol{z}} \boldsymbol{z}^\top \right\rangle}{\partial \boldsymbol{W}_{\text{pr}}^{kl} \partial \boldsymbol{W}_{\text{pr}}^{ij}} \boldsymbol{W}_{\text{ob}}^\top \right].
\end{aligned} \tag{S68}
$$

(S68) is a continuous-time Lyapunov equation. Solving (S68) gives the third term on the right hand side of (S66). Next, we consider

$$
\frac{\partial^2 \boldsymbol{P}}{\partial \boldsymbol{W}_{\text{ob}}^{kl} \partial \boldsymbol{W}_{\text{pr}}^{ij}} = -\frac{\partial^2 \left\langle \boldsymbol{z} \widehat{\boldsymbol{z}}^\top \right\rangle}{\partial \boldsymbol{W}_{\text{ob}}^{kl} \partial \boldsymbol{W}_{\text{pr}}^{ij}} - \frac{\partial^2 \left\langle \widehat{\boldsymbol{z}} \boldsymbol{z}^\top \right\rangle}{\partial \boldsymbol{W}_{\text{ob}}^{kl} \partial \boldsymbol{W}_{\text{pr}}^{ij}} + \frac{\partial^2 \left\langle \widehat{\boldsymbol{z}} \widehat{\boldsymbol{z}}^\top \right\rangle}{\partial \boldsymbol{W}_{\text{ob}}^{kl} \partial \boldsymbol{W}_{\text{pr}}^{ij}}. \tag{S69}
$$

We find expressions for the second-order derivatives on the right hand side of (S69) in a similar fashion by differentiating (S55) and (S60b) with respect to $\boldsymbol{W}_{\text{ob}}^{kl}$ to get

$$
0 = \boldsymbol{F} \frac{\partial^2 \left\langle \boldsymbol{z} \widehat{\boldsymbol{z}}^\top \right\rangle}{\partial \boldsymbol{W}_{\text{ob}}^{kl} \partial \boldsymbol{W}_{\text{pr}}^{ij}} + \frac{\partial^2 \left\langle \boldsymbol{z} \widehat{\boldsymbol{z}}^\top \right\rangle}{\partial \boldsymbol{W}_{\text{ob}}^{kl} \partial \boldsymbol{W}_{\text{pr}}^{ij}} \boldsymbol{W}_{\text{pr}}^\top + \frac{\partial \left\langle \boldsymbol{z} \widehat{\boldsymbol{z}}^\top \right\rangle}{\partial \boldsymbol{W}_{\text{ob}}^{kl}} \boldsymbol{J}^{ji}, \tag{S70}
$$

$$
\begin{aligned}
0 = {} & \boldsymbol{W}_{\text{pr}} \frac{\partial^2 \left\langle \widehat{\boldsymbol{z}} \widehat{\boldsymbol{z}}^\top \right\rangle}{\partial \boldsymbol{W}_{\text{ob}}^{kl} \partial \boldsymbol{W}_{\text{pr}}^{ij}} + \frac{\partial^2 \left\langle \widehat{\boldsymbol{z}} \widehat{\boldsymbol{z}}^\top \right\rangle}{\partial \boldsymbol{W}_{\text{ob}}^{kl} \partial \boldsymbol{W}_{\text{pr}}^{ij}} \boldsymbol{W}_{\text{pr}}^\top \\
& + \left[ \boldsymbol{J}^{ij} \frac{\partial \left\langle \widehat{\boldsymbol{z}} \widehat{\boldsymbol{z}}^\top \right\rangle}{\partial \boldsymbol{W}_{\text{ob}}^{kl}} + \frac{\partial \left\langle \widehat{\boldsymbol{z}} \widehat{\boldsymbol{z}}^\top \right\rangle}{\partial \boldsymbol{W}_{\text{ob}}^{kl}} \boldsymbol{J}^{ji} + \boldsymbol{J}^{kl} \frac{\partial \left\langle \boldsymbol{z} \widehat{\boldsymbol{z}}^\top \right\rangle}{\partial \boldsymbol{W}_{\text{pr}}^{ij}} + \frac{\partial \left\langle \widehat{\boldsymbol{z}} \boldsymbol{z}^\top \right\rangle}{\partial \boldsymbol{W}_{\text{pr}}^{ij}} \boldsymbol{J}^{lk} + \boldsymbol{W}_{\text{ob}} \frac{\partial^2 \left\langle \boldsymbol{z} \widehat{\boldsymbol{z}}^\top \right\rangle}{\partial \boldsymbol{W}_{\text{ob}}^{kl} \partial \boldsymbol{W}_{\text{pr}}^{ij}} + \frac{\partial^2 \left\langle \widehat{\boldsymbol{z}} \boldsymbol{z}^\top \right\rangle}{\partial \boldsymbol{W}_{\text{ob}}^{kl} \partial \boldsymbol{W}_{\text{pr}}^{ij}} \boldsymbol{W}_{\text{ob}}^\top \right].
\end{aligned} \tag{S71}
$$

Now, we consider

$$
\frac{\partial^2 \boldsymbol{P}}{\partial \boldsymbol{W}_{\text{pr}}^{kl} \partial \boldsymbol{W}_{\text{ob}}^{ij}} = -\frac{\partial^2 \left\langle \boldsymbol{z} \widehat{\boldsymbol{z}}^\top \right\rangle}{\partial \boldsymbol{W}_{\text{pr}}^{kl} \partial \boldsymbol{W}_{\text{ob}}^{ij}} - \frac{\partial^2 \left\langle \widehat{\boldsymbol{z}} \boldsymbol{z}^\top \right\rangle}{\partial \boldsymbol{W}_{\text{pr}}^{kl} \partial \boldsymbol{W}_{\text{ob}}^{ij}} + \frac{\partial^2 \left\langle \widehat{\boldsymbol{z}} \widehat{\boldsymbol{z}}^\top \right\rangle}{\partial \boldsymbol{W}_{\text{pr}}^{kl} \partial \boldsymbol{W}_{\text{ob}}^{ij}}. \tag{S72}
$$

We differentiate (S59) and (S61b) with respect to $\boldsymbol{W}_{\text{pr}}^{kl}$ and get

$$
0 = \boldsymbol{W}_{\text{pr}} \frac{\partial^2 \left\langle \widehat{\boldsymbol{z}} \boldsymbol{z}^\top \right\rangle}{\partial \boldsymbol{W}_{\text{pr}}^{kl} \partial \boldsymbol{W}_{\text{ob}}^{ij}} + \frac{\partial^2 \left\langle \widehat{\boldsymbol{z}} \boldsymbol{z}^\top \right\rangle}{\partial \boldsymbol{W}_{\text{pr}}^{kl} \partial \boldsymbol{W}_{\text{ob}}^{ij}} \boldsymbol{F}^\top + \boldsymbol{J}^{kl} \frac{\partial \left\langle \widehat{\boldsymbol{z}} \boldsymbol{z}^\top \right\rangle}{\partial \boldsymbol{W}_{\text{ob}}^{ij}}, \tag{S73}
$$

$$
\begin{aligned}
0 = {} & \boldsymbol{W}_{\text{pr}} \frac{\partial^2 \left\langle \widehat{\boldsymbol{z}} \widehat{\boldsymbol{z}}^\top \right\rangle}{\partial \boldsymbol{W}_{\text{pr}}^{kl} \partial \boldsymbol{W}_{\text{ob}}^{ij}} + \frac{\partial^2 \left\langle \widehat{\boldsymbol{z}} \widehat{\boldsymbol{z}}^\top \right\rangle}{\partial \boldsymbol{W}_{\text{pr}}^{kl} \partial \boldsymbol{W}_{\text{ob}}^{ij}} \boldsymbol{W}_{\text{pr}}^\top \\
& + \left[ \boldsymbol{J}^{kl} \frac{\partial \left\langle \widehat{\boldsymbol{z}} \widehat{\boldsymbol{z}}^\top \right\rangle}{\partial \boldsymbol{W}_{\text{ob}}^{ij}} + \frac{\partial \left\langle \widehat{\boldsymbol{z}} \widehat{\boldsymbol{z}}^\top \right\rangle}{\partial \boldsymbol{W}_{\text{ob}}^{ij}} \boldsymbol{J}^{lk} + \boldsymbol{J}^{ij} \frac{\partial \left\langle \boldsymbol{z} \widehat{\boldsymbol{z}}^\top \right\rangle}{\partial \boldsymbol{W}_{\text{pr}}^{kl}} + \frac{\partial \left\langle \widehat{\boldsymbol{z}} \boldsymbol{z}^\top \right\rangle}{\partial \boldsymbol{W}_{\text{pr}}^{kl}} \boldsymbol{J}^{ji} + \boldsymbol{W}_{\text{ob}} \frac{\partial^2 \left\langle \boldsymbol{z} \widehat{\boldsymbol{z}}^\top \right\rangle}{\partial \boldsymbol{W}_{\text{pr}}^{kl} \partial \boldsymbol{W}_{\text{ob}}^{ij}} + \frac{\partial^2 \left\langle \widehat{\boldsymbol{z}} \boldsymbol{z}^\top \right\rangle}{\partial \boldsymbol{W}_{\text{pr}}^{kl} \partial \boldsymbol{W}_{\text{ob}}^{ij}} \boldsymbol{W}_{\text{ob}}^\top \right].
\end{aligned} \tag{S74}
$$

Finally, we consider

$$
\frac{\partial^2 \boldsymbol{P}}{\partial \boldsymbol{W}_{\text{ob}}^{kl} \partial \boldsymbol{W}_{\text{ob}}^{ij}} = -\frac{\partial^2 \left\langle \boldsymbol{z} \widehat{\boldsymbol{z}}^\top \right\rangle}{\partial \boldsymbol{W}_{\text{ob}}^{kl} \partial \boldsymbol{W}_{\text{ob}}^{ij}} - \frac{\partial^2 \left\langle \widehat{\boldsymbol{z}} \boldsymbol{z}^\top \right\rangle}{\partial \boldsymbol{W}_{\text{ob}}^{kl} \partial \boldsymbol{W}_{\text{ob}}^{ij}} + \frac{\partial^2 \left\langle \widehat{\boldsymbol{z}} \widehat{\boldsymbol{z}}^\top \right\rangle}{\partial \boldsymbol{W}_{\text{ob}}^{kl} \partial \boldsymbol{W}_{\text{ob}}^{ij}}. \tag{S75}
$$

We differentiate (S56) and (S61b) with respect to $\boldsymbol{W}_{\text{ob}}^{kl}$ and get

$$
0 = \boldsymbol{F} \frac{\partial^2 \left\langle \boldsymbol{z} \widehat{\boldsymbol{z}}^\top \right\rangle}{\partial \boldsymbol{W}_{\text{ob}}^{kl} \partial \boldsymbol{W}_{\text{ob}}^{ij}} + \frac{\partial^2 \left\langle \boldsymbol{z} \widehat{\boldsymbol{z}}^\top \right\rangle}{\partial \boldsymbol{W}_{\text{ob}}^{kl} \partial \boldsymbol{W}_{\text{ob}}^{ij}} \boldsymbol{W}_{\text{pr}}^\top, \tag{S76}
$$

$$
\begin{aligned}
0 = {} & \boldsymbol{W}_{\mathrm{pr}} \frac{\partial^2 \left\langle \widehat{\boldsymbol{z}} \widehat{\boldsymbol{z}}^\top \right\rangle}{\partial \boldsymbol{W}_{\mathrm{ob}}^{kl} \partial \boldsymbol{W}_{\mathrm{ob}}^{ij}} + \frac{\partial^2 \left\langle \widehat{\boldsymbol{z}} \widehat{\boldsymbol{z}}^\top \right\rangle}{\partial \boldsymbol{W}_{\mathrm{ob}}^{kl} \partial \boldsymbol{W}_{\mathrm{ob}}^{ij}} \boldsymbol{W}_{\mathrm{pr}}^\top \\
& + \left[ \boldsymbol{J}^{kl} \frac{\partial \left\langle \boldsymbol{z} \widehat{\boldsymbol{z}}^\top \right\rangle}{\partial \boldsymbol{W}_{\mathrm{ob}}^{ij}} + \frac{\partial \left\langle \widehat{\boldsymbol{z}} \boldsymbol{z}^\top \right\rangle}{\partial \boldsymbol{W}_{\mathrm{ob}}^{ij}} \boldsymbol{J}^{lk} + \boldsymbol{J}^{ij} \frac{\partial \langle \boldsymbol{z} \widehat{\boldsymbol{z}}^\top \rangle}{\partial \boldsymbol{W}_{\mathrm{ob}}^{kl}} + \frac{\partial \langle \widehat{\boldsymbol{z}} \boldsymbol{z}^\top \rangle}{\partial \boldsymbol{W}_{\mathrm{ob}}^{kl}} \boldsymbol{J}^{ji} + \boldsymbol{W}_{\mathrm{ob}} \frac{\partial^2 \left\langle \boldsymbol{z} \widehat{\boldsymbol{z}}^\top \right\rangle}{\partial \boldsymbol{W}_{\mathrm{ob}}^{kl} \partial \boldsymbol{W}_{\mathrm{ob}}^{ij}} + \frac{\partial^2 \left\langle \widehat{\boldsymbol{z}} \boldsymbol{z}^\top \right\rangle}{\partial \boldsymbol{W}_{\mathrm{ob}}^{kl} \partial \boldsymbol{W}_{\mathrm{ob}}^{ij}} \boldsymbol{W}_{\mathrm{ob}}^\top + \boldsymbol{J}^{ij} \boldsymbol{R} \boldsymbol{J}^{lk} + \boldsymbol{J}^{kl} \boldsymbol{R} \boldsymbol{J}^{ji} \right].
\end{aligned}
\tag{S77}
$$

We update the weights using Newton's method

$$
\begin{bmatrix} \mathrm{vec}(\boldsymbol{W}_{\mathrm{pr}}) \\ \mathrm{vec}(\boldsymbol{W}_{\mathrm{ob}}) \end{bmatrix} \quad \longleftarrow \quad \begin{bmatrix} \mathrm{vec}(\boldsymbol{W}_{\mathrm{pr}}) \\ \mathrm{vec}(\boldsymbol{W}_{\mathrm{ob}}) \end{bmatrix} - \epsilon \left[ \nabla^2 \mathsf{MSE} \right]^{-1} \begin{bmatrix} \mathrm{vec}\left(\nabla_{\mathrm{W_{pr}}} \mathsf{MSE}\right) \\ \mathrm{vec}\left(\nabla_{\mathrm{W_{ob}}} \mathsf{MSE}\right) \end{bmatrix}. \tag{S78}
$$

Here, $\mathrm{vec}(\bullet)$ vectorizes the matrix elements that are not under constraint.

#### 2.3 Additional weight constraints for perfect integrators

We note that in (S46), a unique positive-definite solution $\boldsymbol{\Sigma}_z$, the stationary state covariance, exists if the state-transition matrix is asymptotically stable. For the discrete-time system, this means that $\boldsymbol{F}_{\mathrm{d}}$ is Schur-stable, i.e. all of its eigenvalues are strictly inside the unit circle in the complex plane. For the continuous-time system, this means that $\boldsymbol{F}$ is Hurwitz-stable, i.e. all of its eigenvalues have negative real parts. If the state-transition matrix is not asymptotically stable, then the state covariance $\left\langle \boldsymbol{z}_t \boldsymbol{z}_t^\top \right\rangle$, in particular its diagonal (variance) entries, can grow with time. We consider the class of problems in which the latent process implements perfect integrators such that past fluctuations are accumulated with no memory decay along (at least) one direction in latent state space. Concretely, let us suppose that $\boldsymbol{F}_{\mathrm{d}}$ has an eigenvalue equal to $1$ and hence is not (Schur-)stable. As a result, the latent dynamics is not asymptotically stable. This becomes relevant when we apply our analysis to path integration where fluctuations in the self-motion latent state variable are accumulated perfectly by the spatial latent state variable. We will first derive conditions on the prediction and observation weights that ensure that the MSE remains finite. Then, we will examine how these conditions simplify the analytic gradients and Hessian that we derived above. Our results here are visualized in Figure 4 in the main text.

We start by considering (S43). If the variance terms in $\left\langle \boldsymbol{z}_t \boldsymbol{z}_t^\top \right\rangle$ grow with time, we need the cross-covariance terms to grow with time as well to keep $\boldsymbol{P}_{t|t}$ and thereby the MSE finite. Since $\left\langle \boldsymbol{z}_t \widehat{\boldsymbol{z}}_t^\top \right\rangle$ and $\left\langle \widehat{\boldsymbol{z}}_t \boldsymbol{z}_t^\top \right\rangle$ are transposes of each other, without loss of generality we focus on the latter. The estimate covariance $\left\langle \widehat{\boldsymbol{z}}_t \widehat{\boldsymbol{z}}_t^\top \right\rangle$ will not help keep the MSE finite since its diagonal terms will be non-negative. Instead of expressing $\boldsymbol{P}_{t|t}$ in terms of the second-order moments, we first rewrite $\boldsymbol{P}_{t|t}$ in terms of the residual between the estimate and the latent state

$$
\widehat{\boldsymbol{z}}_t - \boldsymbol{z}_t = \boldsymbol{W}_{\mathrm{d,pr}}(\widehat{\boldsymbol{z}}_{t-\delta t} - \boldsymbol{z}_{t-\delta t}) - ((\boldsymbol{I} - \boldsymbol{W}_{\mathrm{d,ob}})\boldsymbol{F}_{\mathrm{d}} - \boldsymbol{W}_{\mathrm{d,pr}})\boldsymbol{z}_{t-\delta t} - (\boldsymbol{I} - \boldsymbol{W}_{\mathrm{d,ob}})\boldsymbol{\eta}_t + \boldsymbol{W}_{\mathrm{d,ob}}\boldsymbol{\varepsilon}_t. \tag{S79}
$$

We have that

$$
\begin{aligned}
\boldsymbol{P}_{t|t} &= \left\langle (\widehat{\boldsymbol{z}}_t - \boldsymbol{z}_t)(\widehat{\boldsymbol{z}}_t - \boldsymbol{z}_t)^\top \right\rangle \\
&= \Big\langle \Big[ \boldsymbol{W}_{\mathrm{d,pr}}(\widehat{\boldsymbol{z}}_{t-\delta t} - \boldsymbol{z}_{t-\delta t}) - ((\boldsymbol{I} - \boldsymbol{W}_{\mathrm{d,ob}})\boldsymbol{F}_{\mathrm{d}} - \boldsymbol{W}_{\mathrm{d,pr}})\boldsymbol{z}_{t-\delta t} - (\boldsymbol{I} - \boldsymbol{W}_{\mathrm{d,ob}})\boldsymbol{\eta}_t + \boldsymbol{W}_{\mathrm{d,ob}}\boldsymbol{\varepsilon}_t \Big] \\
&\qquad \Big[ \boldsymbol{W}_{\mathrm{d,pr}}(\widehat{\boldsymbol{z}}_{t-\delta t} - \boldsymbol{z}_{t-\delta t}) - ((\boldsymbol{I} - \boldsymbol{W}_{\mathrm{d,ob}})\boldsymbol{F}_{\mathrm{d}} - \boldsymbol{W}_{\mathrm{d,pr}})\boldsymbol{z}_{t-\delta t} - (\boldsymbol{I} - \boldsymbol{W}_{\mathrm{d,ob}})\boldsymbol{\eta}_t + \boldsymbol{W}_{\mathrm{d,ob}}\boldsymbol{\varepsilon}_t \Big]^\top \Big\rangle \\
&= \boldsymbol{W}_{\mathrm{d,pr}} \boldsymbol{P}_{t-\delta t|t-\delta t} \boldsymbol{W}_{\mathrm{d,pr}}^\top + ((\boldsymbol{I} - \boldsymbol{W}_{\mathrm{d,ob}})\boldsymbol{F}_{\mathrm{d}} - \boldsymbol{W}_{\mathrm{d,pr}}) \left\langle \boldsymbol{z}_{t-\delta t} \boldsymbol{z}_{t-\delta t}^\top \right\rangle ((\boldsymbol{I} - \boldsymbol{W}_{\mathrm{d,ob}})\boldsymbol{F}_{\mathrm{d}} - \boldsymbol{W}_{\mathrm{d,pr}})^\top \\
&\quad - ((\boldsymbol{I} - \boldsymbol{W}_{\mathrm{d,ob}})\boldsymbol{F}_{\mathrm{d}} - \boldsymbol{W}_{\mathrm{d,pr}}) \left\langle \boldsymbol{z}_{t-\delta t} \widehat{\boldsymbol{z}}_{t-\delta t}^\top - \boldsymbol{z}_{t-\delta t} \boldsymbol{z}_{t-\delta t}^\top \right\rangle \boldsymbol{W}_{\mathrm{d,pr}}^\top - \boldsymbol{W}_{\mathrm{d,pr}} \left\langle \widehat{\boldsymbol{z}}_{t-\delta t} \boldsymbol{z}_{t-\delta t}^\top - \boldsymbol{z}_{t-\delta t} \boldsymbol{z}_{t-\delta t}^\top \right\rangle ((\boldsymbol{I} - \boldsymbol{W}_{\mathrm{d,ob}})\boldsymbol{F}_{\mathrm{d}} - \boldsymbol{W}_{\mathrm{d,pr}})^\top \\
&\quad + (\boldsymbol{I} - \boldsymbol{W}_{\mathrm{d,ob}})\boldsymbol{Q}_{\mathrm{d}}(\boldsymbol{I} - \boldsymbol{W}_{\mathrm{d,ob}})^\top + \boldsymbol{W}_{\mathrm{d,ob}} \boldsymbol{R}_{\mathrm{d}} \boldsymbol{W}_{\mathrm{d,ob}}^\top.
\end{aligned}
\tag{S80}
$$

If the terms containing the state covariance and the cross-covariance remain finite, then (S80) resembles a Lyapunov equation. We assume that $\boldsymbol{W}_{\mathrm{d,pr}}$ is Schur-stable so that a unique positive-definite solution $\boldsymbol{P}$ may exist. To keep the terms in (S80) that contain $\left\langle \boldsymbol{z}_t \boldsymbol{z}_t^\top \right\rangle$ and $\left\langle \widehat{\boldsymbol{z}}_t \boldsymbol{z}_t^\top \right\rangle$ finite, we analyze their joint dynamics in discrete-time and derive conditions on $\boldsymbol{W}_{\mathrm{d,pr}}$ and $\boldsymbol{W}_{\mathrm{d,ob}}$. Then, we translate these conditions to continuous-time. We first combine (S44) and (S47) to get

$$
\begin{bmatrix} \left\langle \boldsymbol{z}_t \boldsymbol{z}_t^\top \right\rangle \\ \left\langle \widehat{\boldsymbol{z}}_t \boldsymbol{z}_t^\top \right\rangle \end{bmatrix} = \begin{bmatrix} \boldsymbol{F}_{\mathrm{d}} & \boldsymbol{0} \\ \boldsymbol{W}_{\mathrm{d,ob}} \boldsymbol{F}_{\mathrm{d}} & \boldsymbol{W}_{\mathrm{d,pr}} \end{bmatrix} \begin{bmatrix} \left\langle \boldsymbol{z}_{t-\delta t} \boldsymbol{z}_{t-\delta t}^\top \right\rangle \\ \left\langle \widehat{\boldsymbol{z}}_{t-\delta t} \boldsymbol{z}_{t-\delta t}^\top \right\rangle \end{bmatrix} \boldsymbol{F}_{\mathrm{d}}^\top + \begin{bmatrix} \boldsymbol{I} \\ \boldsymbol{W}_{\mathrm{d,ob}} \end{bmatrix} \boldsymbol{Q}_{\mathrm{d}}. \tag{S81}
$$

We define the following

$$
\boldsymbol{Z}_t \equiv \begin{bmatrix} \left\langle \boldsymbol{z}_t \boldsymbol{z}_t^\top \right\rangle \\ \left\langle \widehat{\boldsymbol{z}}_t \boldsymbol{z}_t^\top \right\rangle \end{bmatrix}, \qquad \boldsymbol{M}_{\mathrm{d}} \equiv \begin{bmatrix} \boldsymbol{F}_{\mathrm{d}} & \boldsymbol{0} \\ \boldsymbol{W}_{\mathrm{d,ob}} \boldsymbol{F}_{\mathrm{d}} & \boldsymbol{W}_{\mathrm{d,pr}} \end{bmatrix}, \qquad \boldsymbol{\xi}_{\mathrm{d}} \equiv \begin{bmatrix} \boldsymbol{I} \\ \boldsymbol{W}_{\mathrm{d,ob}} \end{bmatrix} \boldsymbol{Q}_{\mathrm{d}},
$$

such that $\boldsymbol{Z}_t$ is $2N$-by-$N$, $\boldsymbol{M}_{\mathrm{d}}$ is $2N$-by-$2N$, and $\boldsymbol{\xi}_{\mathrm{d}}$ is $2N$-by-$N$. We assume that $\boldsymbol{M}_{\mathrm{d}}$ is diagonalizable and $\boldsymbol{W}_{\mathrm{d,pr}}$ is Schur-stable. Then,

$$\boldsymbol{M}_{\mathrm{d}} = \sum_{n=1}^{2N} \mu_n \boldsymbol{e}_{r,n} \boldsymbol{e}_{l,n}^\top, \quad \text{with} \quad \boldsymbol{e}_{r,n}^\top \boldsymbol{e}_{l,m} = \boldsymbol{e}_{l,n}^\top \boldsymbol{e}_{r,m} = \delta_{nm}, \tag{S82}$$

where $\{\mu_n\}_{n=1}^{2N}$ are the eigenvalues of $\boldsymbol{M}_{\mathrm{d}}$, and $e_{l,n}$ and $e_{r,n}$ are the left and right eigenvectors, respectively, associated with the $n$-th eigenvalue $\mu_n$. Let $t = \kappa\,\delta t$. Unrolling (S81) across time and applying the biorthogonality of $e_{l,n}$ and $e_{r,n}$, we have that

$$\boldsymbol{Z}_t = \boldsymbol{M}_{\mathrm{d}} \boldsymbol{Z}_{t-\delta t} \boldsymbol{F}_{\mathrm{d}}^\top + \boldsymbol{\xi}_{\mathrm{d}} \tag{S83}$$

$$\begin{aligned}
&= \sum_{n=1}^{2N} \mu_n \boldsymbol{e}_{r,n} \boldsymbol{e}_{l,n}^\top \left( \sum_{m=1}^{2N} \mu_m \boldsymbol{e}_{r,m} \boldsymbol{e}_{l,m}^\top \boldsymbol{Z}_{t-2\delta t} \boldsymbol{F}_{\mathrm{d}}^\top + \boldsymbol{\xi}_{\mathrm{d}} \right) \boldsymbol{F}_{\mathrm{d}}^\top + \boldsymbol{\xi}_{\mathrm{d}} \\
&= \sum_{n=1}^{2N} \sum_{m=1}^{2N} \mu_n \mu_m \boldsymbol{e}_{r,n} \boldsymbol{e}_{l,n}^\top \boldsymbol{e}_{r,m} \boldsymbol{e}_{l,m}^\top \boldsymbol{Z}_{t-2\delta t} \left( \boldsymbol{F}_{\mathrm{d}}^\top \right)^2 + \sum_{n=1}^{2N} \mu_n \boldsymbol{e}_{r,n} \boldsymbol{e}_{l,n}^\top \boldsymbol{\xi}_{\mathrm{d}} \boldsymbol{F}_{\mathrm{d}}^\top + \boldsymbol{\xi}_{\mathrm{d}} \\
&= \sum_{n=1}^{2N} \mu_n^2 \boldsymbol{e}_{r,n} \boldsymbol{e}_{l,n}^\top \left( \sum_{m=1}^{2N} \mu_m \boldsymbol{e}_{r,m} \boldsymbol{e}_{l,m}^\top \boldsymbol{Z}_{t-3\delta t} \boldsymbol{F}_{\mathrm{d}}^\top + \boldsymbol{\xi}_{\mathrm{d}} \right) \left( \boldsymbol{F}_{\mathrm{d}}^\top \right)^2 + \sum_{n=1}^{2N} \mu_n \boldsymbol{e}_{r,n} \boldsymbol{e}_{l,n}^\top \boldsymbol{\xi}_{\mathrm{d}} \boldsymbol{F}_{\mathrm{d}}^\top + \boldsymbol{\xi}_{\mathrm{d}} \\
&\ \vdots \\
&= \sum_{n=1}^{2N} \mu_n^{\kappa-1} \boldsymbol{e}_{r,n} \boldsymbol{e}_{l,n}^\top \left( \sum_{m=1}^{2N} \mu_m \boldsymbol{e}_{r,m} \boldsymbol{e}_{l,m}^\top \boldsymbol{Z}_0 \boldsymbol{F}_{\mathrm{d}}^\top + \boldsymbol{\xi}_{\mathrm{d}} \right) \left( \boldsymbol{F}_{\mathrm{d}}^\top \right)^{\kappa-1} + \sum_{n=1}^{2N} \mu_n^{\kappa-2} \boldsymbol{e}_{r,n} \boldsymbol{e}_{l,n}^\top \boldsymbol{\xi}_{\mathrm{d}} \left( \boldsymbol{F}_{\mathrm{d}}^\top \right)^{\kappa-2} + \cdots + \sum_{n=1}^{2N} \mu_n \boldsymbol{e}_{r,n} \boldsymbol{e}_{l,n}^\top \boldsymbol{\xi}_{\mathrm{d}} \boldsymbol{F}_{\mathrm{d}}^\top + \boldsymbol{\xi}_{\mathrm{d}}
\end{aligned}$$

$$= \sum_{n=1}^{2N} \mu_n^{\kappa} \boldsymbol{e}_{r,n} \boldsymbol{e}_{l,n}^\top \boldsymbol{Z}_0 \left( \boldsymbol{F}_{\mathrm{d}}^\top \right)^{\kappa} + \sum_{n=1}^{2N} \sum_{j=1}^{\kappa-1} \mu_n^j \boldsymbol{e}_{r,n} \boldsymbol{e}_{l,n}^\top \boldsymbol{\xi}_{\mathrm{d}} \left( \boldsymbol{F}_{\mathrm{d}}^\top \right)^j + \boldsymbol{\xi}_{\mathrm{d}}. \tag{S84}$$

Since $\boldsymbol{M}_{\mathrm{d}}$ is block-triangular and diagonalizable, $\boldsymbol{F}_{\mathrm{d}}$ is diagonalizable. Then,

$$\boldsymbol{F}_{\mathrm{d}} = \sum_{n=1}^{N} \nu_n \boldsymbol{e}_{r,n}^{(1)} \left( \boldsymbol{e}_{l,n}^{(1)} \right)^\top, \tag{S85}$$

where $\{\nu_n\}_{n=1}^{N}$ are the eigenvalues of $\boldsymbol{F}_{\mathrm{d}}$, and $\boldsymbol{e}_{l,n}^{(1)}$ and $\boldsymbol{e}_{r,n}^{(1)}$ are its left and right eigenvectors, respectively. We choose $\nu_1 = 1$ and so the remaining eigenvalues satisfy $|\nu_n| < 1$ for $n = 2, 3, \ldots, N$. Note that because $\boldsymbol{M}_{\mathrm{d}}$ is block-triangular and $\boldsymbol{F}_{\mathrm{d}}$ is one of its diagonal blocks, the eigenvalues of $\boldsymbol{F}_{\mathrm{d}}$ are also the eigenvalues of $\boldsymbol{M}_{\mathrm{d}}$. We set $\mu_1 = \nu_1 = 1$, and by our assumptions, $|\mu_n| < 1$ for $n = 2, 3, \ldots, 2N$. Now, substituting (S85) into (S84), we have that

$$\boldsymbol{Z}_t = \sum_{n=1}^{2N} \mu_n^{\kappa} \boldsymbol{e}_{r,n} \boldsymbol{e}_{l,n}^\top \boldsymbol{Z}_0 \sum_{m=1}^{N} \nu_m^{\kappa} \boldsymbol{e}_{l,m}^{(1)} \left( \boldsymbol{e}_{r,m}^{(1)} \right)^\top + \sum_{n=1}^{2N} \sum_{j=1}^{\kappa-1} \mu_n^j \boldsymbol{e}_{r,n} \boldsymbol{e}_{l,n}^\top \boldsymbol{\xi}_{\mathrm{d}} \sum_{m=1}^{N} \nu_m^j \boldsymbol{e}_{l,m}^{(1)} \left( \boldsymbol{e}_{r,m}^{(1)} \right)^\top + \boldsymbol{\xi}_{\mathrm{d}} \tag{S86}$$

$$= \sum_{n=1}^{2N} \sum_{m=1}^{N} (\mu_n \nu_m)^{\kappa} \boldsymbol{e}_{r,n} \boldsymbol{e}_{l,n}^\top \boldsymbol{Z}_0 \boldsymbol{e}_{l,m}^{(1)} \left( \boldsymbol{e}_{r,m}^{(1)} \right)^\top + \sum_{n=1}^{2N} \sum_{m=1}^{N} \sum_{j=1}^{\kappa-1} (\mu_n \nu_m)^j \boldsymbol{e}_{r,n} \boldsymbol{e}_{l,n}^\top \boldsymbol{\xi}_{\mathrm{d}} \boldsymbol{e}_{l,m}^{(1)} \left( \boldsymbol{e}_{r,m}^{(1)} \right)^\top + \boldsymbol{\xi}_{\mathrm{d}} \tag{S87}$$

$$\overset{\kappa \to \infty}{=} \underbrace{\boldsymbol{e}_{r,1} \boldsymbol{e}_{l,1}^\top \boldsymbol{Z}_0 \boldsymbol{e}_{l,1}^{(1)} \left( \boldsymbol{e}_{r,1}^{(1)} \right)^\top}_{\mathcal{O}(1)} + \underbrace{(\kappa - 1) \boldsymbol{e}_{r,1} \boldsymbol{e}_{l,1}^\top \boldsymbol{\xi}_{\mathrm{d}} \boldsymbol{e}_{l,1}^{(1)} \left( \boldsymbol{e}_{r,1}^{(1)} \right)^\top}_{\mathcal{O}(\kappa)} + \underbrace{\mathop{\sum_{n=1,\ldots,2N} \sum_{m=1,\ldots,N}}_{(n,m) \neq (1,1)} \frac{\mu_n \nu_m}{1 - \mu_n \nu_m} \boldsymbol{e}_{r,n} \boldsymbol{e}_{l,n}^\top \boldsymbol{\xi}_{\mathrm{d}} \boldsymbol{e}_{l,m}^{(1)} \left( \boldsymbol{e}_{r,m}^{(1)} \right)^\top + \boldsymbol{\xi}_{\mathrm{d}}}_{\mathcal{O}(1)}. \tag{S88}$$

In (S88), we took the large $\kappa$ limit to examine the terms in $\boldsymbol{Z}_t$ that scale with time (specifically, the number of discretized time steps $\kappa$). We analyze the right eigenvector $\boldsymbol{e}_{r,1}$ of $\boldsymbol{M}_{\mathrm{d}}$ associated with the eigenvalue $\mu_1 = 1$ that shows up in the $\mathcal{O}(\kappa)$ term. Starting from the eigenvalue equation, we have that

$$\boldsymbol{M}_{\mathrm{d}} \boldsymbol{e}_{r,1} = \boldsymbol{e}_{r,1} \qquad \Rightarrow \qquad \begin{bmatrix} \boldsymbol{F}_{\mathrm{d}} & \boldsymbol{0} \\ \boldsymbol{W}_{\mathrm{d,ob}} \boldsymbol{F}_{\mathrm{d}} & \boldsymbol{W}_{\mathrm{d,pr}} \end{bmatrix} \begin{bmatrix} \boldsymbol{e}_{r,1}^{(1)} \\ \boldsymbol{e}_{r,1}^{(2)} \end{bmatrix} = \begin{bmatrix} \boldsymbol{e}_{r,1}^{(1)} \\ \boldsymbol{e}_{r,1}^{(2)} \end{bmatrix} \tag{S89}$$

$$\Rightarrow \qquad \begin{cases} \boldsymbol{F}_{\mathrm{d}} \boldsymbol{e}_{r,1}^{(1)} & = \boldsymbol{e}_{r,1}^{(1)} \\ \boldsymbol{W}_{\mathrm{d,ob}} \boldsymbol{F}_{\mathrm{d}} \boldsymbol{e}_{r,1}^{(1)} + \boldsymbol{W}_{\mathrm{d,pr}} \boldsymbol{e}_{r,1}^{(2)} & = \boldsymbol{e}_{r,1}^{(2)} \end{cases} \qquad \Rightarrow \qquad \boldsymbol{e}_{r,1} = \begin{bmatrix} \boldsymbol{I} \\ (\boldsymbol{I} - \boldsymbol{W}_{\mathrm{d,pr}})^{-1} \boldsymbol{W}_{\mathrm{d,ob}} \end{bmatrix} \boldsymbol{e}_{r,1}^{(1)}. \tag{S90}$$

Now, we turn our attention back to (S80). To prevent the MSE from growing with time, we want to bound

$$
\begin{aligned}
\mathrm{tr}\Big[((\boldsymbol{I}-\boldsymbol{W}_{\mathrm{d,ob}})\boldsymbol{F}_{\mathrm{d}} - \boldsymbol{W}_{\mathrm{d,pr}}) \left\langle \boldsymbol{z}_{t-\delta t}\boldsymbol{z}_{t-\delta t}^\top \right\rangle ((\boldsymbol{I}-\boldsymbol{W}_{\mathrm{d,ob}})\boldsymbol{F}_{\mathrm{d}} - \boldsymbol{W}_{\mathrm{d,pr}})^\top\Big] & \\
- \,\mathrm{tr}\Big[((\boldsymbol{I}-\boldsymbol{W}_{\mathrm{d,ob}})\boldsymbol{F}_{\mathrm{d}} - \boldsymbol{W}_{\mathrm{d,pr}}) \left\langle \boldsymbol{z}_{t-\delta t}\widehat{\boldsymbol{z}}_{t-\delta t}^\top - \boldsymbol{z}_{t-\delta t}\boldsymbol{z}_{t-\delta t}^\top \right\rangle \boldsymbol{W}_{\mathrm{d,pr}}^\top\Big] & \\
- \,\mathrm{tr}\Big[\boldsymbol{W}_{\mathrm{d,pr}} \left\langle \widehat{\boldsymbol{z}}_{t-\delta t}\boldsymbol{z}_{t-\delta t}^\top - \boldsymbol{z}_{t-\delta t}\boldsymbol{z}_{t-\delta t}^\top \right\rangle ((\boldsymbol{I}-\boldsymbol{W}_{\mathrm{d,ob}})\boldsymbol{F}_{\mathrm{d}} - \boldsymbol{W}_{\mathrm{d,pr}})^\top\Big] &.
\end{aligned}
$$

Since the last two terms are the same, we consider

$$
\begin{aligned}
&\mathrm{tr}\Big[\frac{1}{2}((\boldsymbol{I}-\boldsymbol{W}_{\mathrm{d,ob}})\boldsymbol{F}_{\mathrm{d}} - \boldsymbol{W}_{\mathrm{d,pr}}) \left\langle \boldsymbol{z}_{t-\delta t}\boldsymbol{z}_{t-\delta t}^\top \right\rangle ((\boldsymbol{I}-\boldsymbol{W}_{\mathrm{d,ob}})\boldsymbol{F}_{\mathrm{d}} - \boldsymbol{W}_{\mathrm{d,pr}})^\top \\
&\qquad\qquad - \boldsymbol{W}_{\mathrm{d,pr}} \left\langle \widehat{\boldsymbol{z}}_{t-\delta t}\boldsymbol{z}_{t-\delta t}^\top - \boldsymbol{z}_{t-\delta t}\boldsymbol{z}_{t-\delta t}^\top \right\rangle ((\boldsymbol{I}-\boldsymbol{W}_{\mathrm{d,ob}})\boldsymbol{F}_{\mathrm{d}} - \boldsymbol{W}_{\mathrm{d,pr}})^\top\Big] \\
=\,&\mathrm{tr}\Big[\frac{1}{2}((\boldsymbol{I}-\boldsymbol{W}_{\mathrm{d,ob}})\boldsymbol{F}_{\mathrm{d}} + \boldsymbol{W}_{\mathrm{d,pr}}) \left\langle \boldsymbol{z}_{t-\delta t}\boldsymbol{z}_{t-\delta t}^\top \right\rangle ((\boldsymbol{I}-\boldsymbol{W}_{\mathrm{d,ob}})\boldsymbol{F}_{\mathrm{d}} - \boldsymbol{W}_{\mathrm{d,pr}})^\top - \boldsymbol{W}_{\mathrm{d,pr}} \left\langle \widehat{\boldsymbol{z}}_{t-\delta t}\boldsymbol{z}_{t-\delta t}^\top \right\rangle ((\boldsymbol{I}-\boldsymbol{W}_{\mathrm{d,ob}})\boldsymbol{F}_{\mathrm{d}} - \boldsymbol{W}_{\mathrm{d,pr}})^\top\Big] \\
=\,&\mathrm{tr}\Big[\boldsymbol{\Xi}^\top \boldsymbol{Z}_{t-\delta t}((\boldsymbol{I}-\boldsymbol{W}_{\mathrm{d,ob}})\boldsymbol{F}_{\mathrm{d}} - \boldsymbol{W}_{\mathrm{d,pr}})^\top\Big],
\end{aligned}
\tag{S91}
$$

where we define

$$
\boldsymbol{\Xi}^\top \equiv \begin{bmatrix} \frac{1}{2}((\boldsymbol{I}-\boldsymbol{W}_{\mathrm{d,ob}})\boldsymbol{F}_{\mathrm{d}} + \boldsymbol{W}_{\mathrm{d,pr}}) & -\boldsymbol{W}_{\mathrm{d,pr}} \end{bmatrix}.
\tag{S92}
$$

We need to bound only the $\mathcal{O}(\kappa)$ contributions to (S91). Specifically, we want $\boldsymbol{\Xi}^\top \boldsymbol{e}_{r,1}\boldsymbol{e}_{l,1}^\top \boldsymbol{\xi}_{\mathrm{d}} \boldsymbol{e}_{l,1}^{(1)} \left(\boldsymbol{e}_{r,1}^{(1)}\right)^\top ((\boldsymbol{I}-\boldsymbol{W}_{\mathrm{d,ob}})\boldsymbol{F}_{\mathrm{d}} - \boldsymbol{W}_{\mathrm{d,pr}})^\top$ to scale with $1/\kappa$ and to vanish as $\kappa \to \infty$. Replacing $\boldsymbol{Z}_t$ with only its $\mathcal{O}(\kappa)$ term from (S88) and substituting in (S90), we have that

$$
\begin{aligned}
&\boldsymbol{\Xi}^\top \boldsymbol{e}_{r,1}\boldsymbol{e}_{l,1}^\top \boldsymbol{\xi}_{\mathrm{d}} \boldsymbol{e}_{l,1}^{(1)} \left(\boldsymbol{e}_{r,1}^{(1)}\right)^\top ((\boldsymbol{I}-\boldsymbol{W}_{\mathrm{d,ob}})\boldsymbol{F}_{\mathrm{d}} - \boldsymbol{W}_{\mathrm{d,pr}})^\top \\
&= \begin{bmatrix} \frac{1}{2}((\boldsymbol{I}-\boldsymbol{W}_{\mathrm{d,ob}})\boldsymbol{F}_{\mathrm{d}} + \boldsymbol{W}_{\mathrm{d,pr}}) & -\boldsymbol{W}_{\mathrm{d,pr}} \end{bmatrix} \begin{bmatrix} \boldsymbol{I} \\ (\boldsymbol{I}-\boldsymbol{W}_{\mathrm{d,pr}})^{-1}\boldsymbol{W}_{\mathrm{d,ob}} \end{bmatrix} \boldsymbol{e}_{r,1}^{(1)}\boldsymbol{e}_{l,1}^\top \boldsymbol{\xi}_{\mathrm{d}} \boldsymbol{e}_{l,1}^{(1)} \left(\boldsymbol{e}_{r,1}^{(1)}\right)^\top ((\boldsymbol{I}-\boldsymbol{W}_{\mathrm{d,ob}})\boldsymbol{F}_{\mathrm{d}} - \boldsymbol{W}_{\mathrm{d,pr}})^\top \\
&= \left(\frac{1}{2}\Big((\boldsymbol{I}-\boldsymbol{W}_{\mathrm{d,ob}})\boldsymbol{F}_{\mathrm{d}} + \boldsymbol{W}_{\mathrm{d,pr}}\Big) - \boldsymbol{W}_{\mathrm{d,pr}}(\boldsymbol{I}-\boldsymbol{W}_{\mathrm{d,pr}})^{-1}\boldsymbol{W}_{\mathrm{d,ob}}\right) \boldsymbol{e}_{r,1}^{(1)}\boldsymbol{e}_{l,1}^\top \boldsymbol{\xi}_{\mathrm{d}} \boldsymbol{e}_{l,1}^{(1)} \left(\boldsymbol{e}_{r,1}^{(1)}\right)^\top \Big((\boldsymbol{I}-\boldsymbol{W}_{\mathrm{d,ob}})\boldsymbol{F}_{\mathrm{d}} - \boldsymbol{W}_{\mathrm{d,pr}}\Big)^\top.
\end{aligned}
\tag{S93}
$$

Notice that (S93) vanishes, and hence the MSE remains bounded, if we have

$$
(\boldsymbol{I}-\boldsymbol{W}_{\mathrm{d,ob}})\boldsymbol{F}_{\mathrm{d}} = \boldsymbol{W}_{\mathrm{d,pr}}.
\tag{S94}
$$

In fact, the discrete-time Kalman filter satisfies (S94) (cf. (S30) and (S41)). We can find another condition that leads to the vanishing of (S93) by setting the right-most part of (S93) to zero:

$$
\begin{aligned}
\Big((\boldsymbol{I}-\boldsymbol{W}_{\mathrm{d,ob}})\boldsymbol{F}_{\mathrm{d}} - \boldsymbol{W}_{\mathrm{d,pr}}\Big)\boldsymbol{e}_{r,1}^{(1)} &= 0 \\
(\boldsymbol{I}-\boldsymbol{W}_{\mathrm{d,ob}})\boldsymbol{F}_{\mathrm{d}}\boldsymbol{e}_{r,1}^{(1)} - \boldsymbol{W}_{\mathrm{d,pr}}\boldsymbol{e}_{r,1}^{(1)} &= 0 \\
(\boldsymbol{I}-\boldsymbol{W}_{\mathrm{d,ob}})\boldsymbol{e}_{r,1}^{(1)} - \boldsymbol{W}_{\mathrm{d,pr}}\boldsymbol{e}_{r,1}^{(1)} &= 0 \\
\boldsymbol{W}_{\mathrm{d,pr}} + \boldsymbol{W}_{\mathrm{d,ob}} &= \boldsymbol{I},
\end{aligned}
\tag{S95}
$$

where the last line follows from requiring the same weights to keep the MSE bounded for every $\boldsymbol{F}_{\mathrm{d}}$ with a unit eigenvalue. Since the associated eigenvector $\boldsymbol{e}_{r,1}^{(1)}$ can then point in any direction, the third line needs to hold for all vectors, which yields (S95). Setting the leftmost part of (S93) to zero leads to the same result:

$$
\begin{aligned}
\frac{1}{2}\Big((\boldsymbol{I}-\boldsymbol{W}_{\mathrm{d,ob}})\boldsymbol{F}_{\mathrm{d}} + \boldsymbol{W}_{\mathrm{d,pr}}\Big)\boldsymbol{e}_{r,1}^{(1)} &= \boldsymbol{W}_{\mathrm{d,pr}}(\boldsymbol{I}-\boldsymbol{W}_{\mathrm{d,pr}})^{-1}\boldsymbol{W}_{\mathrm{d,ob}}\boldsymbol{e}_{r,1}^{(1)} \\
\Big((\boldsymbol{I}-\boldsymbol{W}_{\mathrm{d,ob}}) + \boldsymbol{W}_{\mathrm{d,pr}}\Big)\boldsymbol{e}_{r,1}^{(1)} &= 2\boldsymbol{W}_{\mathrm{d,pr}}(\boldsymbol{I}-\boldsymbol{W}_{\mathrm{d,pr}})^{-1}\boldsymbol{W}_{\mathrm{d,ob}}\boldsymbol{e}_{r,1}^{(1)} \\
\boldsymbol{I}-\boldsymbol{W}_{\mathrm{d,ob}} + \boldsymbol{W}_{\mathrm{d,pr}} &= 2\boldsymbol{W}_{\mathrm{d,pr}}(\boldsymbol{I}-\boldsymbol{W}_{\mathrm{d,pr}})^{-1}\boldsymbol{W}_{\mathrm{d,ob}} \\
\boldsymbol{I}+\boldsymbol{W}_{\mathrm{d,pr}} &= \Big(\boldsymbol{I}+2\boldsymbol{W}_{\mathrm{d,pr}}(\boldsymbol{I}-\boldsymbol{W}_{\mathrm{d,pr}})^{-1}\Big)\boldsymbol{W}_{\mathrm{d,ob}}
\end{aligned}
$$

$$
\begin{aligned}
\boldsymbol{I} + \boldsymbol{W}_{\mathrm{d,pr}} &= \Big( (\boldsymbol{I} - \boldsymbol{W}_{\mathrm{d,pr}})(\boldsymbol{I} - \boldsymbol{W}_{\mathrm{d,pr}})^{-1} + 2\boldsymbol{W}_{\mathrm{d,pr}}(\boldsymbol{I} - \boldsymbol{W}_{\mathrm{d,pr}})^{-1} \Big) \boldsymbol{W}_{\mathrm{d,ob}} \\
\boldsymbol{I} + \boldsymbol{W}_{\mathrm{d,pr}} &= (\boldsymbol{I} + \boldsymbol{W}_{\mathrm{d,pr}})(\boldsymbol{I} - \boldsymbol{W}_{\mathrm{d,pr}})^{-1} \boldsymbol{W}_{\mathrm{d,ob}} \\
\boldsymbol{I} &= \boldsymbol{W}_{\mathrm{d,pr}} + \boldsymbol{W}_{\mathrm{d,ob}},
\end{aligned}
$$

where the third equality follows from the second by again assuming that it needs to hold for all $\boldsymbol{e}_{r,1}^{(1)}$. We can use (S26) and (S42) to translate (S94–S95) into continuous time

$$\boldsymbol{W}_{\mathrm{pr}} + \boldsymbol{W}_{\mathrm{ob}} = \boldsymbol{F}, \tag{S96}$$

$$\boldsymbol{W}_{\mathrm{pr}} + \boldsymbol{W}_{\mathrm{ob}} = \boldsymbol{0}, \tag{S97}$$

respectively, where we drop all $\mathcal{O}(\delta t^2)$ terms. We note that the condition on the prediction and observation weights given by (S95) and its continuous-time equivalent (S97) do not involve the state-transition matrices $\boldsymbol{F}_{\mathrm{d}}$ and $\boldsymbol{F}$. While (S95) and (S97) lead to bounded MSE, they do not take into account the dynamic nature of inference. Therefore, we use (S94) and (S96) instead to further constrain and simplify the gradients and Hessian.

##### 2.3.1 Gradients

Given (S94) and (S96), we only need gradients of the MSE with respect to either the prediction weight entries or the observation weight entries. Any deviation from (S94) and (S96), however, can lead to unbounded MSE. Therefore, we will differentiate (S80) instead of (S43). Since we additionally require that the prediction weight be stable, we will take the derivative with respect to elements of the prediction weight matrix rather than the observation weight matrix. Applying (S94) to (S80), we have

$$\boldsymbol{P}_{t|t} = \boldsymbol{W}_{\mathrm{d,pr}} \boldsymbol{P}_{t-\delta t|t-\delta t} \boldsymbol{W}_{\mathrm{d,pr}}^{\top} + \boldsymbol{W}_{\mathrm{d,pr}} \boldsymbol{F}_{\mathrm{d}}^{-1} \boldsymbol{Q}_{\mathrm{d}} \left( \boldsymbol{F}_{\mathrm{d}}^{-1} \right)^{\top} \boldsymbol{W}_{\mathrm{d,pr}}^{\top} + \left( \boldsymbol{I} - \boldsymbol{W}_{\mathrm{d,pr}} \boldsymbol{F}_{\mathrm{d}}^{-1} \right) \boldsymbol{R}_{\mathrm{d}} \left( \boldsymbol{I} - \boldsymbol{W}_{\mathrm{d,pr}} \boldsymbol{F}_{\mathrm{d}}^{-1} \right)^{\top}. \tag{S98}$$

Assuming the system has reached steady state, we arrive at the discrete-time Lyapunov equation for the posterior covariance

$$\boldsymbol{P} = \boldsymbol{W}_{\mathrm{d,pr}} \boldsymbol{P} \boldsymbol{W}_{\mathrm{d,pr}}^{\top} + \boldsymbol{W}_{\mathrm{d,pr}} \boldsymbol{F}_{\mathrm{d}}^{-1} \boldsymbol{Q}_{\mathrm{d}} \left( \boldsymbol{F}_{\mathrm{d}}^{-1} \right)^{\top} \boldsymbol{W}_{\mathrm{d,pr}}^{\top} + \left( \boldsymbol{I} - \boldsymbol{W}_{\mathrm{d,pr}} \boldsymbol{F}_{\mathrm{d}}^{-1} \right) \boldsymbol{R}_{\mathrm{d}} \left( \boldsymbol{I} - \boldsymbol{W}_{\mathrm{d,pr}} \boldsymbol{F}_{\mathrm{d}}^{-1} \right)^{\top}. \tag{S99}$$

Differentiating (S99) with respect to the $(i, j)$-entry of the prediction weight, we arrive at another discrete-time Lyapunov equation, this time for the gradient

$$
\begin{aligned}
\frac{\partial \boldsymbol{P}}{\partial \boldsymbol{W}_{\mathrm{d,pr}}^{ij}} &= \boldsymbol{W}_{\mathrm{d,pr}} \frac{\partial \boldsymbol{P}}{\partial \boldsymbol{W}_{\mathrm{d,pr}}^{ij}} \boldsymbol{W}_{\mathrm{d,pr}}^{\top} + \boldsymbol{J}^{ij} \boldsymbol{P} \boldsymbol{W}_{\mathrm{d,pr}}^{\top} + \boldsymbol{W}_{\mathrm{d,pr}} \boldsymbol{P} \boldsymbol{J}^{ji} + \boldsymbol{J}^{ij} \boldsymbol{F}_{\mathrm{d}}^{-1} \boldsymbol{Q}_{\mathrm{d}} \left( \boldsymbol{F}_{\mathrm{d}}^{-1} \right)^{\top} \boldsymbol{W}_{\mathrm{d,pr}}^{\top} + \boldsymbol{W}_{\mathrm{d,pr}} \boldsymbol{F}_{\mathrm{d}}^{-1} \boldsymbol{Q}_{\mathrm{d}} \left( \boldsymbol{F}_{\mathrm{d}}^{-1} \right)^{\top} \boldsymbol{J}^{ji} \\
&\quad - \boldsymbol{J}^{ij} \boldsymbol{F}_{\mathrm{d}}^{-1} \boldsymbol{R}_{\mathrm{d}} \left( \boldsymbol{I} - \boldsymbol{W}_{\mathrm{d,pr}} \boldsymbol{F}_{\mathrm{d}}^{-1} \right)^{\top} - \left( \boldsymbol{I} - \boldsymbol{W}_{\mathrm{d,pr}} \boldsymbol{F}_{\mathrm{d}}^{-1} \right) \boldsymbol{R}_{\mathrm{d}} \left( \boldsymbol{F}_{\mathrm{d}}^{-1} \right)^{\top} \boldsymbol{J}^{ji}.
\end{aligned}
\tag{S100}
$$

For the continuous-time formulation, we convert (S98) to continuous time using (S42) (cf. the derivation of the CARE in (S33–S39)):

$$\dot{\boldsymbol{P}}_t = \boldsymbol{W}_{\mathrm{pr}} \boldsymbol{P}_t + \boldsymbol{P}_t \boldsymbol{W}_{\mathrm{pr}}^{\top} + \boldsymbol{Q} + (\boldsymbol{F} - \boldsymbol{W}_{\mathrm{pr}}) \boldsymbol{R} (\boldsymbol{F} - \boldsymbol{W}_{\mathrm{pr}})^{\top}. \tag{S101}$$

At steady state, the continuous-time analog to (S99) is given by

$$\boldsymbol{0} = \boldsymbol{W}_{\mathrm{pr}} \boldsymbol{P} + \boldsymbol{P} \boldsymbol{W}_{\mathrm{pr}}^{\top} + \boldsymbol{Q} + (\boldsymbol{F} - \boldsymbol{W}_{\mathrm{pr}}) \boldsymbol{R} (\boldsymbol{F} - \boldsymbol{W}_{\mathrm{pr}})^{\top}, \tag{S102}$$

which corresponds to Eq. 14 in Methods. Taking the derivative of (S102) with respect to the $(i, j)$-entry of the continuous-time prediction weight, we have

$$\boldsymbol{0} = \boldsymbol{W}_{\mathrm{pr}} \frac{\partial \boldsymbol{P}}{\partial \boldsymbol{W}_{\mathrm{pr}}^{ij}} + \frac{\partial \boldsymbol{P}}{\partial \boldsymbol{W}_{\mathrm{pr}}^{ij}} \boldsymbol{W}_{\mathrm{pr}}^{\top} + \left[ \boldsymbol{J}^{ij} \left( \boldsymbol{P} - \boldsymbol{R} \boldsymbol{F}^{\top} + \boldsymbol{R} \boldsymbol{W}_{\mathrm{pr}}^{\top} \right) + (\boldsymbol{P} - \boldsymbol{F} \boldsymbol{R} + \boldsymbol{W}_{\mathrm{pr}} \boldsymbol{R}) \boldsymbol{J}^{ji} \right], \tag{S103}$$

which corresponds to Eq. 15 in Methods and is a continuous-time Lyapunov equation. We can update $\boldsymbol{W}_{\mathrm{d,pr}}$ and $\boldsymbol{W}_{\mathrm{pr}}$ using (S62) or with Newton's method using (S78). Next, we provide the Hessian for the continuous-time formulation of the perfect integrator, which is needed for Newton's method.

##### 2.3.2 Hessian

To compute the Hessian, we differentiate (S103) with respect to the $(k, l)$-entry of the prediction weight matrix:

$$\frac{\partial}{\partial \boldsymbol{W}_{\mathrm{pr}}^{kl}} \left[ \boldsymbol{0} = \boldsymbol{W}_{\mathrm{pr}} \frac{\partial \boldsymbol{P}}{\partial \boldsymbol{W}_{\mathrm{pr}}^{ij}} + \frac{\partial \boldsymbol{P}}{\partial \boldsymbol{W}_{\mathrm{pr}}^{ij}} \boldsymbol{W}_{\mathrm{pr}}^{\top} + \left[ \boldsymbol{J}^{ij} \left( \boldsymbol{P} - \boldsymbol{R} \boldsymbol{F}^{\top} + \boldsymbol{R} \boldsymbol{W}_{\mathrm{pr}}^{\top} \right) + (\boldsymbol{P} - \boldsymbol{F} \boldsymbol{R} + \boldsymbol{W}_{\mathrm{pr}} \boldsymbol{R}) \boldsymbol{J}^{ji} \right] \right]$$

$$
\begin{aligned}
\mathbf{0} = {} & \boldsymbol{J}^{kl} \frac{\partial \boldsymbol{P}}{\partial \boldsymbol{W}_{\mathrm{pr}}^{ij}} + \boldsymbol{W}_{\mathrm{pr}} \frac{\partial^2 \boldsymbol{P}}{\partial \boldsymbol{W}_{\mathrm{pr}}^{kl} \partial \boldsymbol{W}_{\mathrm{pr}}^{ij}} + \frac{\partial^2 \boldsymbol{P}}{\partial \boldsymbol{W}_{\mathrm{pr}}^{kl} \partial \boldsymbol{W}_{\mathrm{pr}}^{ij}} \boldsymbol{W}_{\mathrm{pr}}^\top + \frac{\partial \boldsymbol{P}}{\partial \boldsymbol{W}_{\mathrm{pr}}^{ij}} \boldsymbol{J}^{lk} \\
& \qquad + \boldsymbol{J}^{ij} \frac{\partial \boldsymbol{P}}{\partial \boldsymbol{W}_{\mathrm{pr}}^{kl}} + \boldsymbol{J}^{ij} \boldsymbol{R} \boldsymbol{J}^{lk} + \frac{\partial \boldsymbol{P}}{\partial \boldsymbol{W}_{\mathrm{pr}}^{kl}} \boldsymbol{J}^{ji} + \boldsymbol{J}^{kl} \boldsymbol{R} \boldsymbol{J}^{ji} \\
\mathbf{0} = {} & \boldsymbol{W}_{\mathrm{pr}} \frac{\partial^2 \boldsymbol{P}}{\partial \boldsymbol{W}_{\mathrm{pr}}^{kl} \partial \boldsymbol{W}_{\mathrm{pr}}^{ij}} + \frac{\partial^2 \boldsymbol{P}}{\partial \boldsymbol{W}_{\mathrm{pr}}^{kl} \partial \boldsymbol{W}_{\mathrm{pr}}^{ij}} \boldsymbol{W}_{\mathrm{pr}}^\top \\
& \qquad + \left[ \boldsymbol{J}^{kl} \left( \frac{\partial \boldsymbol{P}}{\partial \boldsymbol{W}_{\mathrm{pr}}^{ij}} + \boldsymbol{R} \boldsymbol{J}^{ji} \right) + \boldsymbol{J}^{ij} \left( \frac{\partial \boldsymbol{P}}{\partial \boldsymbol{W}_{\mathrm{pr}}^{kl}} + \boldsymbol{R} \boldsymbol{J}^{lk} \right) + \frac{\partial \boldsymbol{P}}{\partial \boldsymbol{W}_{\mathrm{pr}}^{kl}} \boldsymbol{J}^{ji} + \frac{\partial \boldsymbol{P}}{\partial \boldsymbol{W}_{\mathrm{pr}}^{ij}} \boldsymbol{J}^{lk} \right].
\end{aligned}
\tag{S104}
$$

Since we are updating only the prediction weight, the gradient update using Newton's method in (S78) becomes

$$
\mathrm{vec}(\boldsymbol{W}_{\mathrm{pr}}) \quad \longleftarrow \quad \mathrm{vec}(\boldsymbol{W}_{\mathrm{pr}}) - \epsilon \left[ \nabla^2_{\mathrm{pr,pr}} \mathsf{MSE} \right]^{-1} \mathrm{vec} \left( \nabla_{\mathrm{W_{pr}}} \mathsf{MSE} \right). \tag{S105}
$$

### 3 Dynamic inference over two latent variables with symmetric interaction: prey-tracking

Let us now apply our theoretical framework to the problem, inspired by prey-tracking, of tracking two interacting latent states inspired by prey-tracking, which we show in Figures 2 and 3 in the main text. Here, we assume the interaction between the latent states representing the positions of the prey animals is symmetric. To mathematically formalize this problem, we start with a pair of independent leaky integrators that we will subsequently couple. The dynamics of their latent variables is governed by a two-dimensional OU process

$$
\mathrm{d}\boldsymbol{z}_t = \begin{bmatrix} -1/\tau_1 & 0 \\ 0 & -1/\tau_2 \end{bmatrix} \boldsymbol{z}_t \, \mathrm{d}t + \sigma_\eta \begin{bmatrix} \mathrm{d}\boldsymbol{B}_t^{(1)} \\ \mathrm{d}\boldsymbol{B}_t^{(2)} \end{bmatrix}, \tag{S106}
$$

where $\mathrm{d}\boldsymbol{B}_t^{(j)} \sim \mathcal{N}(0, dt)$ for $j = 1, 2$. The variance of each element in the second term, the diffusion noise, is then $\sigma_\eta^2 \, \mathrm{d}t$. The asymptotic marginal variance (i.e. stationary variance) of each latent variable is $\left\langle z_j^2 \right\rangle = \frac{1}{2} \sigma_\eta^2 \tau_j$. If we further suppose $\tau = \tau_1 = \tau_2$, then $\left\langle z_j^2 \right\rangle = \frac{1}{2} \sigma_\eta^2 \tau$.

We can fully couple the latent variables $z_1$ and $z_2$ by projecting the independent leaky integrators onto the identity line. To introduce partial correlations between $z_1$ and $z_2$, we then interpolate between the independent and coupled systems. The linear transformation we apply to (S106) is

$$
\boldsymbol{A} = \alpha \begin{bmatrix} 1 & 0 \\ 0 & 1 \end{bmatrix} + (1 - \alpha) \begin{bmatrix} 1/2 & 1/2 \\ 1/2 & 1/2 \end{bmatrix} = \frac{1}{2} \begin{bmatrix} 1 + \alpha & 1 - \alpha \\ 1 - \alpha & 1 + \alpha \end{bmatrix}, \tag{S107}
$$

where $\alpha$ controls the correlation between $z_1$ and $z_2$. To ensure that the diffusion noise or volatility remains the same regardless of the correlation we introduce, we have to scale the deterministic and stochastic parts of (S106) differently. The scaling factors for the deterministic and stochastic parts are $\beta_{\mathrm{signal}}$ and $\beta_\eta$, respectively, and they are given by

$$
\beta_{\mathrm{signal}} = \frac{1 + \alpha}{1 + \alpha^2}, \qquad \beta_\eta = \sqrt{\frac{2}{1 + \alpha^2}}. \tag{S108}
$$

Thus, the dynamics of two (partially) coupled leaky integrators is

$$
\mathrm{d}\boldsymbol{z}_t = \beta_{\mathrm{signal}} \boldsymbol{A} \begin{bmatrix} -1/\tau_1 & 0 \\ 0 & -1/\tau_2 \end{bmatrix} \boldsymbol{z}_t \, dt + \sigma_\eta \beta_\eta \boldsymbol{A} \begin{bmatrix} \mathrm{d}\boldsymbol{B}_t^{(1)} \\ \mathrm{d}\boldsymbol{B}_t^{(2)} \end{bmatrix}. \tag{S109}
$$

We can check that the diffusion noise does not depend on the correlation by verifying that the diagonal entries in the process-noise intensity $\boldsymbol{Q}$ do not depend on $\alpha$:

$$
\boldsymbol{Q} = \sigma_\eta^2 \, \beta_\eta^2 \, \boldsymbol{A} \boldsymbol{A}^\top = \sigma_\eta^2 \begin{bmatrix} 1 & \dfrac{1 - \alpha^2}{1 + \alpha^2} \\ \dfrac{1 - \alpha^2}{1 + \alpha^2} & 1 \end{bmatrix}. \tag{S110}
$$

Ultimately, we want to express the parameters $\sigma_\eta$ and $\alpha$ as a function of the stationary variances and the correlation $\rho$ between the latent variables. To do so, we first find the stationary state covariance $\boldsymbol{\Sigma}_z$ for (S109) by solving the continuous-time Lyapunov equation

$$
\mathbf{0} = \boldsymbol{F} \boldsymbol{\Sigma}_z + \boldsymbol{\Sigma}_z \boldsymbol{F}^\top + \boldsymbol{Q}, \tag{S111}
$$

where $\boldsymbol{F}$ is the state-transition matrix in (S109) given by

$$\boldsymbol{F} = \beta_{\text{signal}} \boldsymbol{A} \begin{bmatrix} -1/\tau_1 & 0 \\ 0 & -1/\tau_2 \end{bmatrix}. \tag{S112}$$

We can solve (S111) by vectorizing $\boldsymbol{F}$

$$\left( \boldsymbol{I}_2 \otimes \boldsymbol{F} + \overline{\boldsymbol{F}} \otimes \boldsymbol{I}_2 \right) \operatorname{vec}\left( \boldsymbol{\Sigma}_z \right) = -\operatorname{vec}\left( \boldsymbol{Q} \right), \tag{S113}$$

where $\boldsymbol{I}_2$ is the 2-by-2 identity matrix, $\otimes$ denotes the Kronecker product, and $\overline{\boldsymbol{F}}$ is the element-wise complex conjugate of $\boldsymbol{F}$ (in this case we simply have $\overline{\boldsymbol{F}} = \boldsymbol{F}$). This gives a system of four equations:

$$\beta_{\text{signal}} \begin{bmatrix} -\lambda_1(1+\alpha) & -\frac{1}{2}\lambda_2(1-\alpha) & -\frac{1}{2}\lambda_2(1-\alpha) & 0 \\ -\frac{1}{2}\lambda_1(1-\alpha) & -\frac{1}{2}(\lambda_1+\lambda_2)(1+\alpha) & 0 & -\frac{1}{2}\lambda_2(1-\alpha) \\ -\frac{1}{2}\lambda_1(1-\alpha) & 0 & -\frac{1}{2}(\lambda_1+\lambda_2)(1+\alpha) & -\frac{1}{2}\lambda_2(1-\alpha) \\ 0 & -\frac{1}{2}\lambda_1(1-\alpha) & -\frac{1}{2}\lambda_1(1-\alpha) & -\lambda_2(1+\alpha) \end{bmatrix} \begin{bmatrix} \left\langle z_1^2 \right\rangle \\ \left\langle z_1 z_2 \right\rangle \\ \left\langle z_1 z_2 \right\rangle \\ \left\langle z_2^2 \right\rangle \end{bmatrix} = -\sigma_\eta^2 \begin{bmatrix} 1 \\ \frac{1-\alpha^2}{1+\alpha^2} \\ \frac{1-\alpha^2}{1+\alpha^2} \\ 1 \end{bmatrix}, \tag{S114}$$

where we have defined $\lambda_j \equiv 1/\tau_j$ for $j = 1, 2$. Solving (S114), we have that

$$\left\langle z_1^2 \right\rangle = \frac{\sigma_\eta^2 \left( \lambda_1 \left( 1 + \alpha^2 \right) + 2\alpha\lambda_2 \right)}{\beta_{\text{signal}} \lambda_1 (\lambda_1 + \lambda_2)(1+\alpha)(1+\alpha^2)} = \frac{\sigma_\eta^2 \left( \lambda_1 \left( 1 + \alpha^2 \right) + 2\alpha\lambda_2 \right)}{\lambda_1 (\lambda_1 + \lambda_2)(1+\alpha)^2} \tag{S115}$$

$$\left\langle z_2^2 \right\rangle = \frac{\sigma_\eta^2 \left( \lambda_2 \left( 1 + \alpha^2 \right) + 2\alpha\lambda_1 \right)}{\beta_{\text{signal}} \lambda_2 (\lambda_1 + \lambda_2)(1+\alpha)(1+\alpha^2)} = \frac{\sigma_\eta^2 \left( \lambda_2 \left( 1 + \alpha^2 \right) + 2\alpha\lambda_1 \right)}{\lambda_2 (\lambda_1 + \lambda_2)(1+\alpha)^2} \tag{S116}$$

$$\left\langle z_1 z_2 \right\rangle = \frac{\sigma_\eta^2 (1-\alpha)}{\beta_{\text{signal}} (\lambda_1 + \lambda_2)(1+\alpha^2)} = \frac{\sigma_\eta^2 (1-\alpha)}{(\lambda_1 + \lambda_2)(1+\alpha)}. \tag{S117}$$

Using (S115–S116), we can then express $\sigma_\eta$ in terms of the sum of stationary variances $\left\langle z_1^2 \right\rangle + \left\langle z_2^2 \right\rangle$:

$$\sigma_\eta = \sqrt{\frac{\Big( \left\langle z_1^2 \right\rangle + \left\langle z_2^2 \right\rangle \Big) \lambda_1 \lambda_2 (\lambda_1 + \lambda_2)(1+\alpha)^2}{2 \Big[ \lambda_1 \lambda_2 \left( 1 + \alpha^2 \right) + \alpha \left( \lambda_1^2 + \lambda_2^2 \right) \Big]}}. \tag{S118}$$

The Pearson correlation $\rho$ between the latent variables $z_1$ and $z_2$ is

$$\rho = \frac{\left\langle z_1 z_2 \right\rangle}{\sqrt{\left\langle z_1^2 \right\rangle \left\langle z_2^2 \right\rangle}} = \left( 1 - \alpha^2 \right) \sqrt{\frac{\lambda_1 \lambda_2}{\Big( \lambda_1 \left( 1 + \alpha^2 \right) + 2\alpha\lambda_2 \Big) \Big( \lambda_2 \left( 1 + \alpha^2 \right) + 2\alpha\lambda_1 \Big)}}. \tag{S119}$$

Now, we solve for $\alpha$. Squaring (S119) and rearranging, we arrive at a quartic equation

$$\alpha^4 \Big[ \lambda_1 \lambda_2 \left( \rho^2 - 1 \right) \Big] + \alpha^3 \Big[ 2\rho^2 \left( \lambda_1^2 + \lambda_2^2 \right) \Big] + \alpha^2 \Big[ 2\lambda_1 \lambda_2 \left( 3\rho^2 + 1 \right) \Big] + \alpha \Big[ 2\rho^2 \left( \lambda_1^2 + \lambda_2^2 \right) \Big] + \Big[ \lambda_1 \lambda_2 \left( \rho^2 - 1 \right) \Big] = 0. \tag{S120}$$

To solve this quartic equation, we first divide by $\alpha^2$ and group the terms by their coefficients:

$$\alpha^2 \Big[ \lambda_1 \lambda_2 \left( \rho^2 - 1 \right) \Big] + \alpha \Big[ 2\rho^2 \left( \lambda_1^2 + \lambda_2^2 \right) \Big] + \Big[ 2\lambda_1 \lambda_2 \left( 3\rho^2 + 1 \right) \Big] + \frac{1}{\alpha} \Big[ 2\rho^2 \left( \lambda_1^2 + \lambda_2^2 \right) \Big] + \frac{1}{\alpha^2} \Big[ \lambda_1 \lambda_2 \left( \rho^2 - 1 \right) \Big] = 0 \tag{S121}$$

$$\lambda_1 \lambda_2 \left( \rho^2 - 1 \right) \left[ \alpha^2 + \frac{1}{\alpha^2} \right] + 2\rho^2 \left( \lambda_1^2 + \lambda_2^2 \right) \left[ \alpha + \frac{1}{\alpha} \right] + 2\lambda_1 \lambda_2 \left( 3\rho^2 + 1 \right) = 0. \tag{S122}$$

Let $\widetilde{\alpha} = \alpha + \dfrac{1}{\alpha}$. Then, $\widetilde{\alpha}^2 - 2 = \alpha^2 + \dfrac{1}{\alpha^2}$. We can rewrite (S122) as a quadratic equation in $\widetilde{\alpha}$:

$$\lambda_1 \lambda_2 \left( \rho^2 - 1 \right) \widetilde{\alpha}^2 + 2\rho^2 \left( \lambda_1^2 + \lambda_2^2 \right) \widetilde{\alpha} + 4\lambda_1 \lambda_2 \left( \rho^2 + 1 \right) = 0. \tag{S123}$$

Thus, given $\rho$, we can solve for $\widetilde{\alpha}$ using the quadratic formula and then find the interpolation parameter $\alpha$ using the quadratic formula once again

$$\widetilde{\alpha} = \frac{\rho^2 \left( \lambda_1^2 + \lambda_2^2 \right) + \sqrt{\rho^4 \left( \lambda_1^2 + \lambda_2^2 \right)^2 + 4\lambda_1^2 \lambda_2^2 \left( 1 - \rho^4 \right)}}{\lambda_1 \lambda_2 \left( 1 - \rho^2 \right)}, \tag{S124}$$

$$\widetilde{\alpha}^2 = \alpha^2 + 2 + \frac{1}{\alpha^2} \quad \Rightarrow \quad \alpha = \frac{\widetilde{\alpha} - \sqrt{\widetilde{\alpha}^2 - 4}}{2}. \tag{S125}$$

#### 3.1 Perfectly coupled leaky integrators (i.e. $\rho(z_1, z_2) = 1$)

When $z_1$ and $z_2$ are perfectly correlated, the latent system is effectively one-dimensional, but the two observations are still conditionally independent,

$$\mathrm{d}z_t = -\lambda z_t \,\mathrm{d}t + \sigma_\eta \,\mathrm{d}B_t, \tag{S126}$$

$$\mathrm{d}\boldsymbol{Y}_t = \boldsymbol{H} z_t \,\mathrm{d}t + \boldsymbol{R}^{1/2} \,\mathrm{d}\boldsymbol{V}_t, \tag{S127}$$

where $\boldsymbol{H} = \begin{bmatrix} 1 & 1 \end{bmatrix}^\top$ is the measurement or observation matrix, and $\boldsymbol{R} = \sigma_{\text{ob}}^2 \boldsymbol{I}$ is the observation-noise intensity. Elsewhere, $\boldsymbol{H}$ is the identity matrix. We can find an analytic expression for the steady-state inference error $p$ by solving the CARE:

$$\boldsymbol{F}\boldsymbol{P} + \boldsymbol{P}\boldsymbol{F}^\top - \boldsymbol{P}\boldsymbol{H}^\top \boldsymbol{R}^{-1} \boldsymbol{H}\boldsymbol{P} + \boldsymbol{Q} = 0 \tag{S128}$$

$$-2\lambda p - p \begin{bmatrix} 1 & 1 \end{bmatrix} \begin{bmatrix} \sigma_{\text{ob}}^2 & 0 \\ 0 & \sigma_{\text{ob}}^2 \end{bmatrix}^{-1} \begin{bmatrix} 1 \\ 1 \end{bmatrix} p + \sigma_\eta^2 = 0$$

$$-2\lambda p - \frac{2}{\sigma_{\text{ob}}^2} p^2 + \sigma_\eta^2 = 0$$

$$p = \frac{-2\lambda + \sqrt{4\lambda^2 + 8\sigma_\eta^2/\sigma_{\text{ob}}^2}}{4/\sigma_{\text{ob}}^2} = \frac{\sigma_{\text{ob}}^2}{2} \left( -\lambda + \sqrt{\lambda^2 + 2\frac{\sigma_\eta^2}{\sigma_{\text{ob}}^2}} \right). \tag{S129}$$

Comparing (S129) with (S23), we find that

$$\frac{1}{\sqrt{2}} \leq \frac{\dfrac{\sigma_{\text{ob}}^2}{2} \left( -\lambda + \sqrt{\lambda^2 + 2\dfrac{\sigma_\eta^2}{\sigma_{\text{ob}}^2}} \right)}{\sigma_{\text{ob}}^2 \left( -\lambda + \sqrt{\lambda^2 + \dfrac{\sigma_\eta^2}{\sigma_{\text{ob}}^2}} \right)} \leq 1. \tag{S130}$$

Therefore, the inference error for the perfectly coupled system can be up to $1 - 1/\sqrt{2} \approx 29\%$ lower than that for the one-dimensional system.

### 4 Dynamic inference over position and velocity: path integration

Another application of our framework is to spatial navigation, which allows us to model an animal's cognitive process of dynamically inferring its position $x_t$ and running velocity $v_t$ simultaneously from noisy observations of sensory evidence, as shown in Figure 5. Here, the state space is two-dimensional with each latent state $\boldsymbol{z}_t = \begin{bmatrix} x_t & v_t \end{bmatrix}^\top$ summarizing the animal's position and velocity at time $t$. The continuous-time dynamics of $\boldsymbol{z}_t$ is assumed to be

$$\mathrm{d}\boldsymbol{z}_t = \begin{bmatrix} 0 & 1 \\ 0 & -\lambda_v \end{bmatrix} \boldsymbol{z}_t \,\mathrm{d}t + \sigma_\eta \begin{bmatrix} 0 \\ \mathrm{d}B_t \end{bmatrix}, \tag{S131}$$

where $B_t$ is again Brownian motion, or the Wiener process, and the state-transition matrix is

$$\boldsymbol{F} = \begin{bmatrix} 0 & 1 \\ 0 & -\lambda_v \end{bmatrix}. \tag{S132}$$

Here, velocity $v_t$ is assumed to follow an OU process, whereas $x_t$ perfectly integrates all the fluctuations in $v_t$. Note that while $x_t$ and $v_t$ are coupled, they are not necessarily correlated. Even though the lower-left entry of $\boldsymbol{F}$ in the latent dynamics is set to zero, this does not imply that the position estimate $\widehat{x}_t$ does not inform the velocity estimate $\widehat{v}_t$ in the inference dynamics. The observation model is similar to what we had before,

$$\mathrm{d}\boldsymbol{Y}_t = \begin{bmatrix} \mathrm{d}Y_t^x \\ \mathrm{d}Y_t^v \end{bmatrix} = \boldsymbol{z}_t \,\mathrm{d}t + \boldsymbol{R}^{1/2} \,\mathrm{d}\boldsymbol{V}_t, \qquad \boldsymbol{R} = \begin{bmatrix} \sigma_{\text{ob},x}^2 & 0 \\ 0 & \sigma_{\text{ob},v}^2 \end{bmatrix}, \tag{S133}$$

where the instantaneous observations are Gaussian noise-corrupted versions of the latent state $\boldsymbol{z}_t$. As stated in the main text, our model specifies the precision with which observations carry information about $\boldsymbol{z}_t$ without making additional assumptions about how this information is extracted from raw sensory inputs. Here, we assume the noise in observing position cues is independent of the noise in observing velocity cues.

#### 4.1 Velocity MSE comparison between fully connected and constrained networks

To compare the velocity MSE between the fully connected and constrained networks, we first find implicit equations for elements in the error covariance of the Kalman-Bucy filter, which implements the fully connected network. We then focus on the velocity MSE of the fully connected network and compare it with the velocity MSE of the constrained network, in which velocity estimation reduces to optimal dynamic inference in one dimension. We begin by writing out the elements in the error covariance of the Kalman-Bucy filter,

$$\boldsymbol{P} = \begin{bmatrix} \boldsymbol{P}_x & \boldsymbol{P}_{xv} \\ \boldsymbol{P}_{xv} & \boldsymbol{P}_v \end{bmatrix}, \tag{S134}$$

where $\boldsymbol{P}_x$ and $\boldsymbol{P}_v$ are the position and velocity MSEs, respectively. To obtain implicit equations for $\{\boldsymbol{P}_x, \boldsymbol{P}_v, \boldsymbol{P}_{xv}\}$, we substitute (S132) and (S134) into (S40):

$$\begin{bmatrix} 0 & 1 \\ 0 & -\lambda_v \end{bmatrix} \begin{bmatrix} \boldsymbol{P}_x & \boldsymbol{P}_{xv} \\ \boldsymbol{P}_{xv} & \boldsymbol{P}_v \end{bmatrix} + \begin{bmatrix} \boldsymbol{P}_x & \boldsymbol{P}_{xv} \\ \boldsymbol{P}_{xv} & \boldsymbol{P}_v \end{bmatrix} \begin{bmatrix} 0 & 0 \\ 1 & -\lambda_v \end{bmatrix} + \begin{bmatrix} 0 & 0 \\ 0 & \sigma_\eta^2 \end{bmatrix} - \begin{bmatrix} \boldsymbol{P}_x & \boldsymbol{P}_{xv} \\ \boldsymbol{P}_{xv} & \boldsymbol{P}_v \end{bmatrix} \begin{bmatrix} 1/\sigma_{\text{ob},x}^2 & 0 \\ 0 & 1/\sigma_{\text{ob},v}^2 \end{bmatrix} \begin{bmatrix} \boldsymbol{P}_x & \boldsymbol{P}_{xv} \\ \boldsymbol{P}_{xv} & \boldsymbol{P}_v \end{bmatrix} = \mathbf{0}. \tag{S135}$$

We have that

$$2\boldsymbol{P}_{xv} - \frac{\boldsymbol{P}_x^2}{\sigma_{\text{ob},x}^2} - \frac{\boldsymbol{P}_{xv}^2}{\sigma_{\text{ob},v}^2} = 0 \qquad \Rightarrow \qquad \boldsymbol{P}_x = \frac{\sigma_{\text{ob},x}}{\sigma_{\text{ob},v}} \sqrt{\boldsymbol{P}_{xv} \left( 2\sigma_{\text{ob},v}^2 - \boldsymbol{P}_{xv} \right)}, \tag{S136}$$

$$\boldsymbol{P}_v - \lambda_v \boldsymbol{P}_{xv} - \frac{\boldsymbol{P}_x \boldsymbol{P}_{xv}}{\sigma_{\text{ob},x}^2} - \frac{\boldsymbol{P}_v \boldsymbol{P}_{xv}}{\sigma_{\text{ob},v}^2} = 0 \qquad \Rightarrow \qquad \boldsymbol{P}_{xv} = \frac{\boldsymbol{P}_v \, \sigma_{\text{ob},x}^2 \sigma_{\text{ob},v}^2}{\lambda_v \, \sigma_{\text{ob},x}^2 \sigma_{\text{ob},v}^2 + \boldsymbol{P}_x \sigma_{\text{ob},v}^2 + \boldsymbol{P}_v \sigma_{\text{ob},x}^2}, \tag{S137}$$

$$-2\lambda_v \boldsymbol{P}_v - \frac{\boldsymbol{P}_{xv}^2}{\sigma_{\text{ob},x}^2} - \frac{\boldsymbol{P}_v^2}{\sigma_{\text{ob},v}^2} + \sigma_\eta^2 = 0 \qquad \Rightarrow \qquad \boldsymbol{P}_v = -\lambda_v \sigma_{\text{ob},v}^2 + \sigma_{\text{ob},v} \sqrt{\lambda_v^2 \sigma_{\text{ob},v}^2 + \sigma_\eta^2 - \boldsymbol{P}_{xv}^2 / \sigma_{\text{ob},x}^2}. \tag{S138}$$

Now, recall that in the constrained network, the update of the velocity estimate $\dot{\widehat{v}}_t$ is informed by the current velocity estimate $\widehat{v}_t$ and observation $o_t^v$, but $\dot{\widehat{v}}_t$ does not receive any position information from $\widehat{x}_t$ or $o_t^x$. As a result, the inference of $v_t$ is decoupled in the constrained network and becomes equivalent to inferring a one-dimensional latent state (see section “Optimal dynamic inference in one dimension” above). Hence, the velocity MSE for the constrained network is given by (S23)

$$\text{MSE}_v^{\text{constrained}} = -\lambda_v \sigma_{\text{ob},v}^2 + \sigma_{\text{ob},v} \sqrt{\lambda_v^2 \sigma_{\text{ob},v}^2 + \sigma_\eta^2}, \tag{S139}$$

which depends only on the velocity observation-noise intensity $\sigma_{\text{ob},v}^2$ and on the parameters governing the dynamics of $v_t$. The velocity MSE for the constrained network does not depend on $x_t$ or information about $x_t$ at all. In contrast, the velocity MSE for the fully connected network in (S138) includes an additional non-negative term $\boldsymbol{P}_{xv}^2 / \sigma_{\text{ob},x}^2$ and is thus upper-bounded by the velocity MSE for the constrained network. The discrepancy in the velocity MSE between the two networks is greatest when $\sigma_{\text{ob},x}$ is small (reliable position observations) and $\sigma_{\text{ob},v}$ is large (noisy velocity observations), as shown in Figure 5C in the main text.

### 5 Supplemental Figures

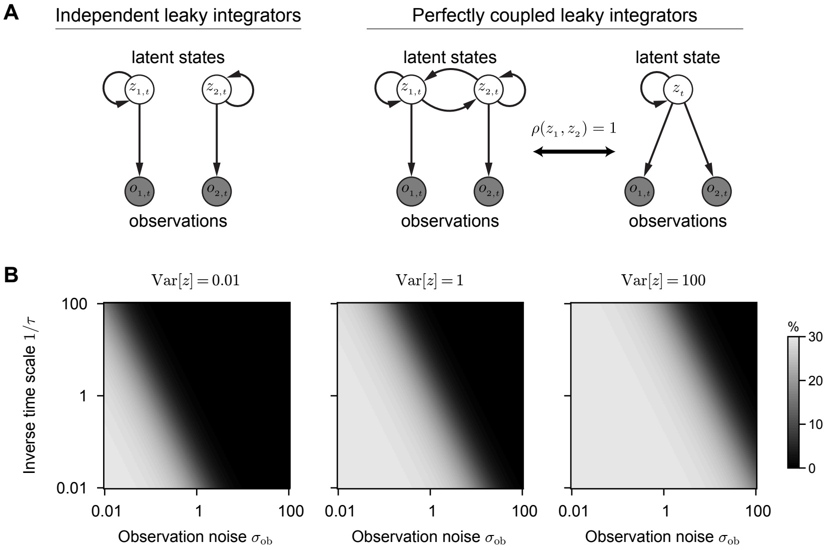

**Figure S1: Improvement in inference performance owing to perfect coupling between latent states. Related to Figure 2.**

(A) Schematics illustrating the inference task when the latent states are uncorrelated (left) and when the latent states are perfectly correlated (right). When the latent states are uncorrelated, the inference task is equivalent to two independent one-dimensional inference tasks. When the latent states are perfectly correlated, they reduce to a single, effective latent state; since the observations are conditionally independent, the observer effectively receives twice as many observations.

(B) Percent reduction (greyscale) in inference error (MSE) of an ideal observer tracking a pair of perfectly coupled latent states relative to tracking a pair of independent latent states. We evaluated the ratio in Eq. (S130) across different observation noise magnitudes $\sigma_{\text{ob}}$, latent time scales $\tau$, and latent state stationary variances $\mathrm{Var}[z]$ (columns). The improvement is greater when observations are more precise and the latent state less predictable.

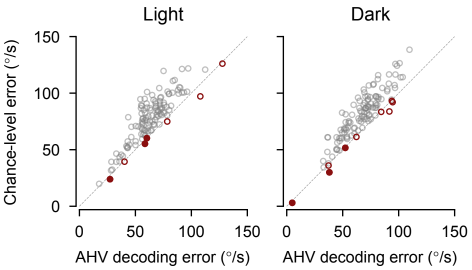

**Figure S2: Comparison of AHV decoders trained on shuffled and non-shuffled data. Related to Figure 6.**
To establish chance-level AHV decoding performance, we predicted AHV on held-out data using a decoder trained on shuffled behavioral labels, as described in “Decoding AHV” in Methods section “Analysis of ADn population activity”. We plotted the decoding error of the chance-level AHV decoder trained on shuffled data against that of the AHV decoder we used in Figures 6 and 7, separated by light (left) and dark (right) periods. The error of our AHV decoder is significantly lower than that of the chance-level AHV decoder for both the light period (paired t-test: $t_{119} = -15.1$, one-sided, $p = 8.19 \times 10^{-30}$) and the dark period (paired t-test: $t_{119} = -15.7$, one-sided, $p = 5.45 \times 10^{-31}$). Each scatter point corresponds to one session. Red open circles: sessions with worse than chance-level error in either the light or dark period but not both. Red filled circles: sessions with worse than chance-level error in both light and dark periods. We excluded all sessions plotted in red from further analysis (see Methods section “Session exclusion criteria”).

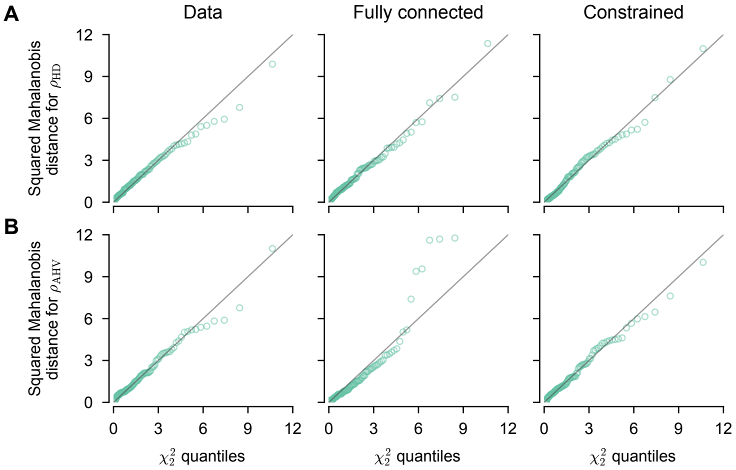

**Figure S3: Quantile–quantile plots comparing the distribution of Fisher $z$-transformed correlations with the theoretical bivariate normal distribution. Related to Figure 7.**

(A) For each session, we plotted the ordered, squared Mahalanobis distance between $\mathrm{arctanh}(\rho_{\mathsf{HD}})$—which we estimated either from neural data (left) or from synthetic data generated by the fully connected (middle) or constrained network (right)—and the mean across all sessions against the theoretical quantiles of the $\chi^2_2$ distribution. Each scatter point corresponds to one session. Since the distribution of $\mathrm{arctanh}(\rho_{\mathsf{HD}})$ is bivariate (the dimensions correspond to light and dark periods), each sample is a vector rather than a scalar, and we ordered the samples by their squared Mahalanobis distances to the mean of the distribution. If the samples are distributed according to a bivariate normal distribution, then their squared Mahalanobis distances follow a $\chi^2_2$ distribution.

(B) Similar to (A), but for $\rho_{\mathsf{AHV}}$.

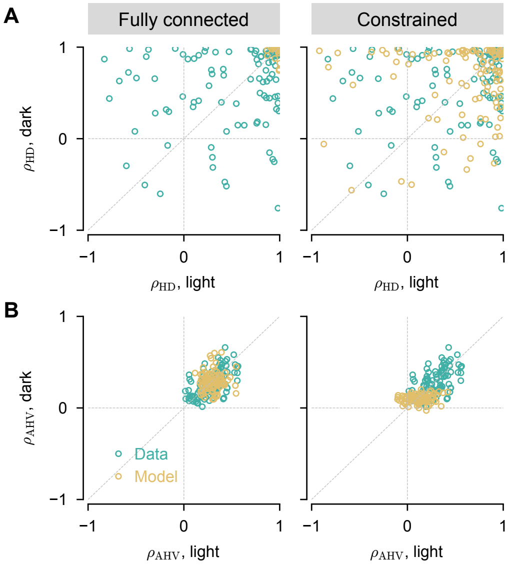

**Figure S4: Pearson correlations $\rho_{HD}$ and $\rho_{AHV}$ prior to Fisher $z$-transformation. Related to Figure 7.**

(A) Left: Scatter plots of $\rho_{HD}$ measured in neural data (teal) and those observed in simulations of the fully connected network (gold). Right: Scatter plots of $\rho_{HD}$ measured in neural data (teal) and those observed in simulations of the constrained network (gold). Each scatter point corresponds to one session. Note that $\rho_{HD}$ is close to one for many sessions. As shown in Figure 7E, the Fisher $z$-transformation spreads out the points clustered near one.

(B) Similar to (A), but for $\rho_{AHV}$. Note that $\rho_{AHV}$ measured in neural data (teal) is positive for all sessions, though not necessarily close to one. Fisher $z$-transformed $\rho_{AHV}$'s in Figure 7F appear qualitatively similar to $\rho_{AHV}$'s here.

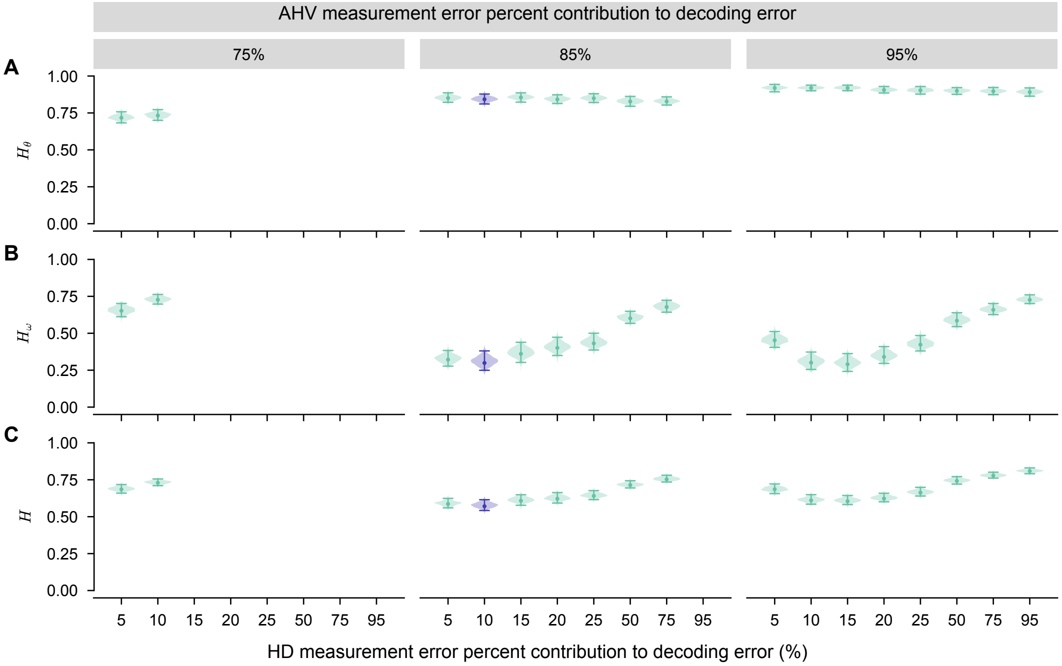

**Figure S5: Hellinger distance for the fully connected network across different fractional splits of the decoding error into inference and measurement errors. Related to Figure 7.**

(A) Hellinger distance $H_\theta$ between the distribution of $\operatorname{arctanh}(\rho_{\mathsf{HD}})$ estimated from simulating the fully connected network and that from neural data. We simulated the fully connected network under different assumed fractions of the HD decoding error to which the HD measurement error contributed (horizontal axis within each column) and different assumed fractions of the AHV decoding error to which the AHV measurement error contributed (columns), as described in Methods section “Model network simulations”. Violin plots show bootstrapped distributions (1,000 bootstrap samples). Error bars show 95% confidence intervals.

(B) Similar to (A), but for AHV, $\omega$.

(C) Similar to (A), but for the average Hellinger distance $H$ of $H_\theta$ in (A) and $H_\omega$ in (B), which served as our composite measure for assessing how well the fully connected network captured the patterns of correlations measured in neural data. We indicated the combination of HD and AHV measurement error fractions that led to the lowest average Hellinger distance for the fully connected network in purple.

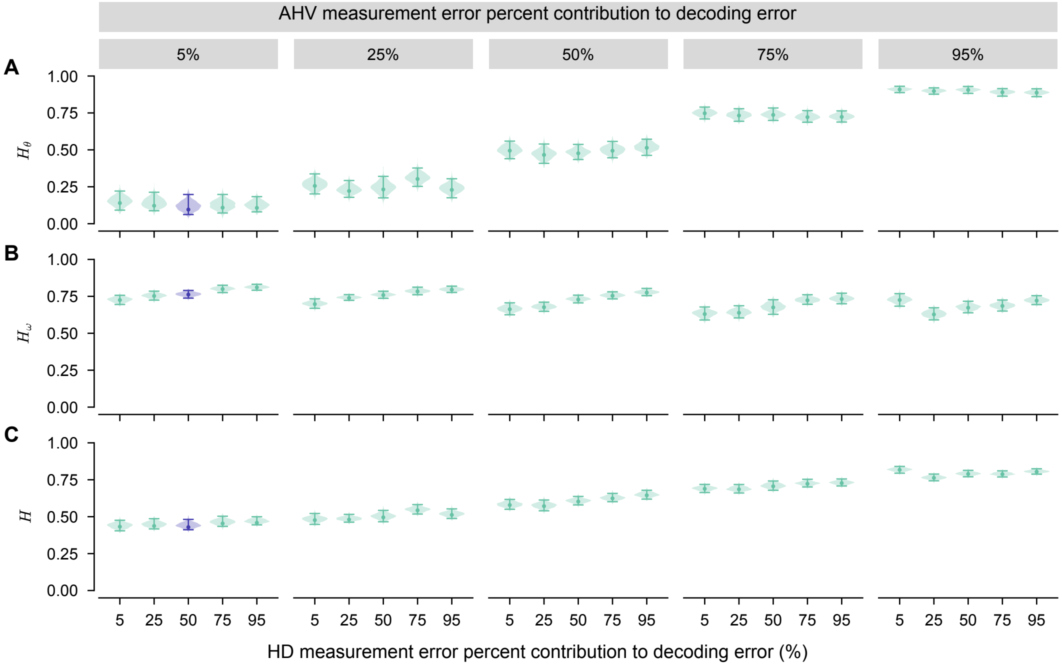

**Figure S6: Hellinger distance for the constrained network across different fractional splits of the decoding error into inference and measurement errors. Related to Figure 7.**

(A) Hellinger distance $H_\theta$ between the distribution of $\operatorname{arctanh}(\rho_{\text{HD}})$ estimated from simulating the constrained network and that from neural data. We simulated the constrained network under different assumed fractions of the HD decoding error to which the HD measurement error contributed (horizontal axis within each column) and different assumed fractions of the AHV decoding error to which the AHV measurement error contributed (columns), as described in Methods section “Model network simulations”. Violin plots show bootstrapped distributions (1,000 bootstrap samples). Error bars show 95% confidence intervals.

(B) Similar to (A), but for AHV, $\omega$.

(C) Similar to (A), but for the average Hellinger distance $H$ of $H_\theta$ in (A) and $H_\omega$ in (B), which served as our composite measure for assessing how well the constrained network captured the patterns of correlations measured in neural data. We indicated the combination of HD and AHV measurement error fractions that led to the lowest average Hellinger distance for the constrained network in purple.
